# Inverse Nutritional Geometry: inferring latent regulatory processes from nutritional arrays

**DOI:** 10.64898/2026.12.16.774592

**Authors:** Juliano Morimoto

## Abstract

Animals regulate their intake of several nutrients at once, but the targets and rules they use are usually read from data rather than estimated. Here, we develop the Inverse Nutritional Geometry (ING), a likelihood framework that infers the latent objective an animal minimises from the intakes it achieves on foods of fixed composition. We show that quadratic regulation places optimal intakes on an ellipse through the origin and the intake target, whose evolute locates the target; that regulation and acquisition costs are confounded at a single food concentration but separable across concentrations; and that asymmetric penalties for excesses and deficits generate corners and abrupt switches in rules of compromise. Applied to *Drosophila melanogaster*, ING placed the latent protein:carbohydrate target near 1:1.6 and rejected the widely cited self-selected ratio of 1:4 under every model, including under non-quadratic regulation. Flies penalised protein deficits more than excesses and carbohydrate excesses more than deficits, within an intake capacity. Fitted to no-choice data alone, ING ranked independent choice treatments well but missed their carbohydrate bias on concentrated sucrose. In two specialist–generalist caterpillar pairs, single-concentration arrays identified regulatory priorities but not targets. ING provides a general route from feeding data to regulatory mechanism.

## Introduction

Animals consume foods, but their growth, reproduction and survival depend on the amounts and balance of nutrients those foods provide [1, 2]. The Geometric Framework for Nutrition (GFN) formalises this distinction by representing foods, nutrient intakes and nutritional requirements in a multidimensional space whose axes measure individual nutrients [1, 3–5]. Within this nutrient space, the combination of nutrients selected from complementary foods is commonly interpreted as the intake target, whereas a food of fixed composition constrains intake to a nutritional rail. When animals cannot reach their target, the intakes achieved across imbalanced diets form a nutritional array, whose geometry describes the rule of compromise: how animals balance the costs of nutrient excesses and deficits under dietary constraints [3, 6]. This approach has shed light on how self-selected targets connect with nutrient balances that maximise life-history traits [7–9], on herbivore diet breadth and nutritional niches [10, 11], on social feeding [12] and on human nutrition and protein leverage [13, 14].

Yet, the central quantities of the GFN are still largely read from data rather than estimated. Rules of compromise have generally been inferred by visually interpreting nutritional arrays or comparing them with candidate patterns, such as minimising distance from a target or prioritising one nutrient [6, 15] [but see 16, 17], and the intake target is usually taken to be the ratio selected in a choice experiment. Mathematical models have predicted feeding decisions from specified targets, regulatory penalties and foraging conditions [15, 18], and methods for analysing nutritional performance landscapes can estimate trait optima and nutritional trade-offs [19–21]. These are forward analyses: given a target and a set of foods, which intakes follow? The corresponding inverse problem has not been solved: given a nutritional array, which target, regulatory penalties and acquisition costs could have generated it, how precisely can they be estimated, and which of them can the experimental design identify at all? This distinction matters because the ratio selected when animals choose among foods depends on the foods offered, their accessibility and palatability, and the duration of the assay [22]. For example, Lee et al. [7] reported that *Drosophila melanogaster* selected a protein-to-carbohydrate (P:C) ratio near 1:4, close to the ratio that maximised lifetime egg production, and similar results have been reported and interpreted in the same way in this and other species [e.g., 22–27] [see also 1, 5, 28, for reviews]. Whether such a ratio is the target that regulation defends cannot be established without a model of how feeding constraints shape intake.

Inferring a latent objective from observed choices is a general problem that has been solved in other fields. In economics, revealed-preference theory recovers the utility that rationalises a consumer’s purchases under known budgets [29, 30]. In control theory and machine learning, inverse optimal control and inverse reinforcement learning recover the cost or reward function that an observed controller or agent optimises [31, 32]. In ecology, process-based inverse modelling fits mechanistic models to data to recover the processes that generated them [33, 34]. Nutritional geometry is a natural case for this logic, because a GFN experiment manipulates the constraint directly: each food fixes the rail on which intake must lie, and its concentration fixes how much food must be eaten to move along it. The observed intake on each rail is then the solution of a constrained optimisation problem whose objective is unknown. Although the GFN has long assumed that animals behave as if they minimised a regulatory loss [3, 15], this assumption has not been turned into a method for recovering that loss from data.

Here, we introduce the Inverse Nutritional Geometry (ING), a likelihood-based framework for inferring the latent objectives compatible with observed nutritional arrays. ING models the intake on each diet as the minimiser of a latent objective combining a regulatory loss around a target with food-acquisition costs. Using this approach, we derive three results. First, under quadratic regulation [15, 35], optimal intakes on all radial rails lie on an ellipse through the origin and the intake target, centred at half the target, generalising the circle obtained for isotropic regulation [16]; the evolute of this ellipse shows where the target lies and when an array cannot locate it. Second, regulatory parameters and acquisition costs are confounded at a single food concentration, but respond differently to dilution and can therefore be separated across concentrations. Third, asymmetric penalties for nutrient excesses and deficits retain an exact, piecewise-quadratic solution and generate corners and abrupt switches in rules of compromise, as anticipated by Raubenheimer and Simpson [3]. We then apply ING to the experiment of Lee et al. [7], comprising 28 diets across seven rails and four concentrations, test its predictions against the individual records of the accompanying choice experiment, and ask whether the inferred objective is consistent with maximising the measured life-history traits. Finally, we analyse two specialist–generalist pairs of caterpillars [36–38] to show what ING can still infer from the more common single-concentration design. Together, these analyses show how ING turns nutritional arrays into estimates of regulation, with measures of uncertainty, that can be compared across species and tested against independent experiments.

## The Inverse Nutritional Geometry framework

### The inverse problem

We denote the nutrient intake state, i.e. the location of an animal in nutrient space defined by the quantities of nutrients it has consumed, by 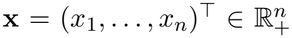. A food of fixed composition confines intake to a nutritional rail, a ray from the origin **x** = *t* **d**_*i*_ with *t* ≥ 0, along which the animal can change the amount eaten but not the ratio of nutrients obtained [4]. ING assumes that intake under dietary condition *i* minimises a latent objective that combines the consequences of nutritional imbalance with the cost of acquiring nutrients:

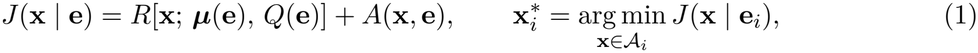

where ***µ*** is the latent intake target, *R* is a regulatory loss whose geometry is set by a matrix *Q, A* is an acquisition cost, **e** denotes environmental or physiological context and *A*_*i*_ is the set of intake states available under condition *i* (for a single food, its rail). The forward problem of the GFN takes ***µ***, *Q* and *A* as given and predicts the array [3, 15]. The inverse problem is to estimate ***µ***, *Q* and, where identifiable, the parameters of *A* from observed intakes 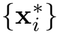 and known constraints {*A*_*i*_}. Because the minimiser of Eq. 1 is unchanged when *J* is multiplied by a positive constant, only the shape of *Q* is identifiable, and we normalise tr(*Q*) = 1. Note that Eq. 1 distinguishes three biologically distinct reasons why a rule of compromise can change between conditions: the target can move, ***µ*** = ***µ***(**e**); the relative consequences of deviations in different nutritional directions can change, *Q* = *Q*(**e**); or nutrients can become harder or easier to acquire through *A*, with ***µ*** and *Q* unchanged. These hypotheses are not always distinguishable from a single array, and the results below state when they are.

### Quadratic regulation generates elliptical arrays

If the regulatory loss is quadratic [15, 39, 40],

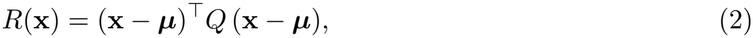

with *Q* symmetric positive definite. Any smooth loss with a minimum at ***µ*** is approximated by Eq. 2 near the target, so *Q* is interpreted as an effective regulatory metric: its eigenvectors define principal regulatory directions and its eigenvalues their relative weights. If all directions are weighted equally (*Q* ∝ *I*), regulation is isotropic; otherwise it is anisotropic. Note that *Q* is not a direct measure of physiological or energetic costs, but a metric that defines the relative costs of surpluses and deficits of nutrients. On a rail without acquisition costs, minimising Eq. 2 gives

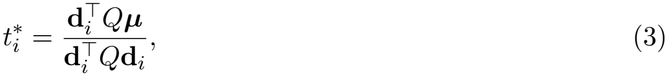

the projection of the target onto the rail in the metric *Q*: the vector from the optimum to the target is *Q*-orthogonal to the rail. The closest-distance rule of the GFN is the special case *Q* = *I* [3, 16]. Because 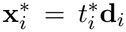, this condition implies **x**^*⊤^*Q***x**^*^ = **x**^*⊤^*Q****µ*** for every radial rail, and completing the square gives

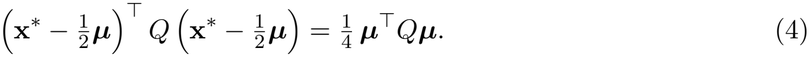

Thus, under quadratic regulation, the optima on all radial rails lie on a single ellipse that passes through the origin and through ***µ***, is centred at ***µ****/*2, and has the orientation and eccentricity of *Q* (Fig. 1d,e). Isotropic regulation is the special case in which the ellipse is a circle whose diameter joins the origin to the target [16]. This gives an exact geometric reading of a nutritional array: its centre locates the intake target (***µ*** = 2*×* centre) and its shape reflects the regulatory metric. The result holds in any number of nutrients, where the array becomes an ellipsoid through the origin and the target.

**Figure 1.**
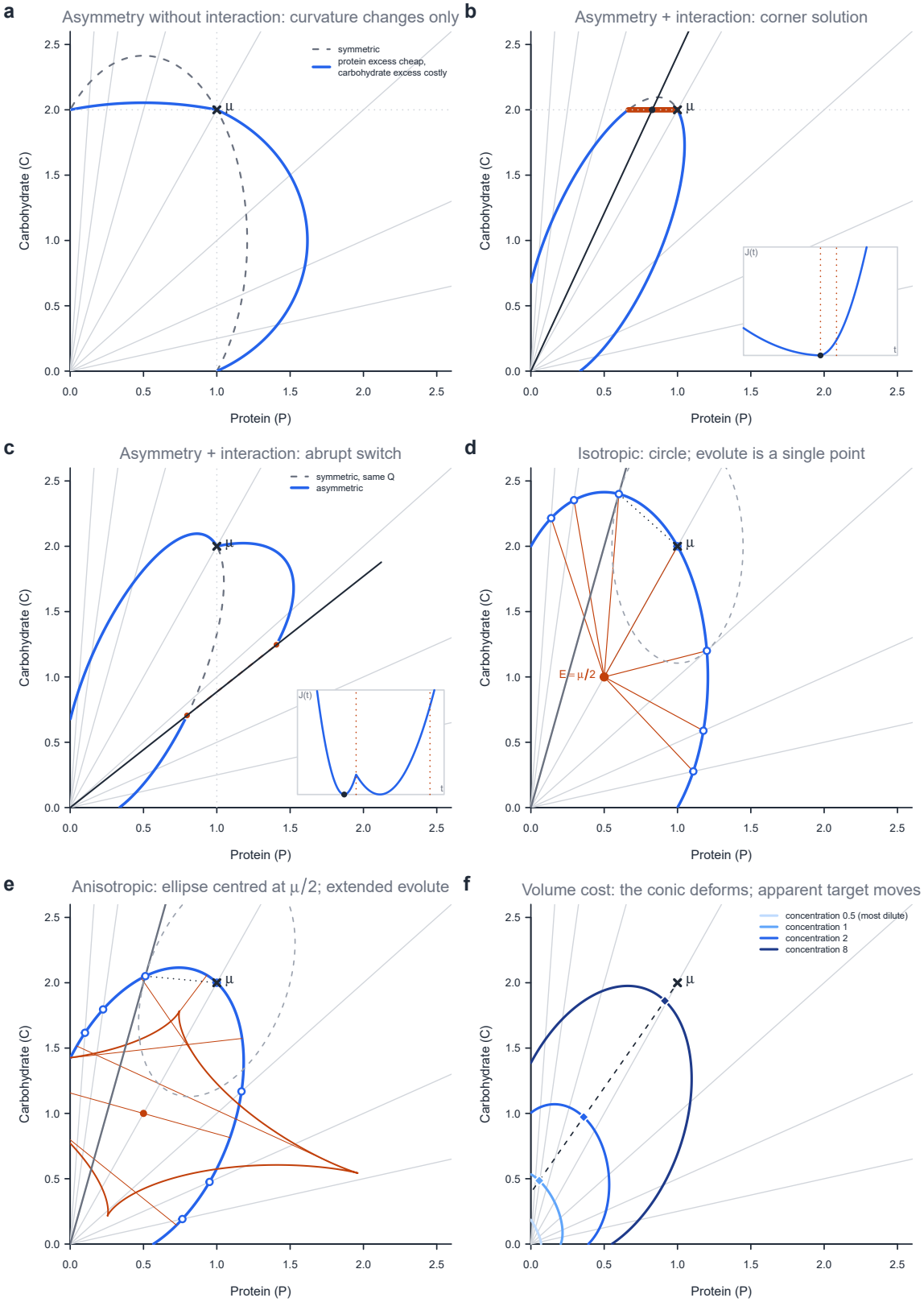
The geometry of inverse nutritional geometry, drawn from the forward model with illustrative parameters (target ***µ*** = (1, 2), marked ×; grey lines are diet rails). (a) Asymmetric regulation without nutrient interaction (*q*_*PC*_ = 0; protein excess weighted 0.5× its deficit, carbohydrate excess 3×). The curvature of the rule changes where it crosses the target lines, with no corners or jumps (dashed: symmetric regulation). (b) Asymmetry with interaction (*q*_*PC*_ *<* 0; costly carbohydrate excess). The slope of the objective jumps upward where a rail crosses *C* = *µ*_*C*_, and intake is held exactly at the carbohydrate target over a range of rails (thick segment): a corner solution. (c) Asymmetry with interaction and cheap protein excess. The slope jumps downward, the objective has two local minima, and the global optimum jumps between them (dashed segment): an abrupt switch. Insets in (b) and (c): the objective *J*(*t*) along the highlighted rail; dotted lines mark breakpoints and the dot the global optimum. (d) Isotropic regulation. The optimum on each rail (open circles) is the Euclidean projection of ***µ*** onto the rail, so the optima lie on a circle through the origin and ***µ***. The dashed iso-loss circle is tangent to the highlighted rail at its optimum. Every normal to the circle passes through its centre ***µ****/*2, so the evolute is a single point (*E*). (e) Anisotropic regulation (*ω* = 0.70). Each rail is tangent to an iso-loss ellipse (dashed) at its optimum, and the rule of compromise is an ellipse centred at ***µ****/*2. Its normals envelop an extended, four-cusped evolute (orange). (f) A quadratic volume cost (*λ*_2_ = 0.25) makes the rule of compromise a different conic at each food concentration. The apparent target (diamonds) moves along the dashed path towards ***µ*** as food becomes more concentrated.

The evolute of a curve, the locus of its centres of curvature, makes this geometry visible (Fig. 1d,e; step-by-step construction in electronic supplementary material, Fig. S14). For the circle produced by isotropic regulation, every normal passes through the centre and the evolute collapses to the single point ***µ****/*2. Anisotropic regulation spreads the centres of curvature along a four-cusped locus, although the target is unchanged. The evolute also shows when an array cannot locate the target. A straight array has zero curvature, so its centres of curvature lie at infinity and the array carries no information on where along it the target lies. This is the limit of a nearly singular metric, in which a single weighted sum of the nutrients is regulated and deviations along the array cost nothing. We return to this limit in the caterpillar applications. It is worth noting that evolutes estimated directly from the curvature of noisy arrays are unreliable when there are few rails (electronic supplementary material, Appendix S1). We therefore use evolutes only to read and display fitted models; inference rests on the likelihood of the forward model (§).

### Acquisition costs, food concentration and identifiability

Acquisition costs can prevent animals from reaching their target even when a food has the right balance, for instance if food is scarce, of poor quality or slow to handle. Here we consider food dilution, which changes how much food must be eaten to reach a given intake state. If food amount is linear in nutrient intake, *V* = **w**^⊤^**x***/F*, where *F* is food concentration and **w** maps nutrients to food mass, then an acquisition cost *A* = *λ*_1_*V* + *λ*_2_*V* ^2^ combined with Eq. 2 gives again a quadratic objective, with effective metric and target at concentration *F*

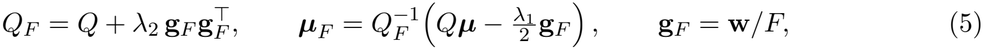

where the factor 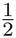 arises because the gradient of the quadratic loss is 2*Q*(**x** − ***µ***). The array at each concentration is therefore exactly the conic of Eq. 4, with (*Q*, ***µ***) replaced by (*Q*_*F*_, ***µ***_*F*_) (Fig. 1f). Two structural non-identifiabilities follow. A linear cost (*λ*_2_ = 0) leaves the metric unchanged and moves the apparent target along a fixed direction, ***µ***_*F*_ = ***µ*** − (*λ*_1_*/*2*F*) *Q*^−1^**w**, which within one concentration is indistinguishable from a moved target. A quadratic cost (*λ*_1_ = 0) adds a rank-one term to the metric, which within one concentration is indistinguishable from anisotropic regulation along **w**. Both are resolved across concentrations: a shared (***µ***, *Q*) combined with acquisition costs predicts that the apparent target moves linearly in 1*/F*, and that the apparent metric deforms by a rank-one term proportional to 1*/F* ^2^. Food concentration is therefore an experimental lever for separating target, regulation and accessibility.

It helps to separate three levels of identifiability, because they rest on different evidence. *Structural* identifiability is conditional on the model: if the target and metric are the same at every concentration and costs take the form above, (***µ***, *Q, λ*_1_, *λ*_2_) are identified from arrays at two or more concentrations. *Practical* identifiability asks whether these parameters are estimated precisely from a given design and noise level, which we assess by simulation and profile likelihood. *Biological* identifiability concerns the assumption that concentration does not itself change regulation. This assumption cannot be tested from no-choice intake alone: a target that moves in proportion to 1*/F* is observationally equivalent to a linear cost, at observed and held-out concentrations alike, so cross-validation cannot distinguish the two. The decomposition into a fixed target and a cost is therefore an interpretation conditional on this assumption, which choice experiments or manipulations of handling cost at a fixed concentration can test.

Acquisition can also be bounded rather than costly. If the animal cannot ingest more than a volume *V*_max_ per day, for instance because of gut or crop capacity, intakes on diets dilute enough for the bound to apply no longer lie on the conic but on the line **w**^⊤^**x** = *F V*_max_, so that a fixed volume of food is eaten whatever its composition. Unlike a cost, a capacity changes the rule of compromise only on those diets.

### Asymmetric regulation generates corners and abrupt switches

Equation 2 assigns equal loss to equivalent excesses and deficits. Because the consequences of over- and under-eating a nutrient can differ [1], we allow the loss to change when intake crosses a target coordinate. Each combination of nutrient excesses and deficits then has its own quadratic form, and the rule of compromise is piecewise conic. On its own, asymmetry changes only the curvature of the rule of compromise (Fig. 1a). When it is combined with an interaction between nutrients in the metric (*q*_*PC*_ ≠ 0), the slope of the loss along a rail jumps where a nutrient crosses its target, by an amount proportional to 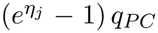, where 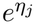 scales the excess of the crossing nutrient (electronic supplementary material, Appendix S2). An upward jump produces a corner solution, in which the animal holds one nutrient exactly at its target over a range of diets (Fig. 1b). A downward jump produces two local minima and an abrupt switch in the rule of compromise as diet composition changes (Fig. 1c). Such non-smooth rules of compromise have been proposed as empirical possibilities [1, 3] and reproduced by other models [17]. Because the objective remains quadratic between breakpoints, the forward problem is still solved exactly (§).

## Methods

### Data

#### Drosophila melanogaster

We analysed the experiment of Lee et al. [7], in which 1,008 mated female *D. melanogaster* (Canton-S) were confined individually to one of 28 liquid diets presented in microcapillaries. Diets combined seven yeast:sucrose ratios with four total concentrations (45, 90, 180 and 360 g L^−1^). With the reported composition of the yeast (45% protein, 24% carbohydrate), these correspond to P:C rails of 0:1, 1:16, 1:8, 1:4, 1:2, 1:1 and 1.9:1 [7]. For each fly, the data give mean daily protein and carbohydrate intake over the first 6 days (µg day^−1^), lifespan, lifetime egg production and egg-production rate. After excluding flies with missing intake, 973 flies remained (32–36 per treatment). On a fixed-composition diet, protein and carbohydrate intakes are both determined by the amount of food eaten, so each fly contributes one constrained observation, and we modelled total nutrient intake *t* = *P* + *C* along the known rail rather than treating *P* and *C* as two responses [see 41]. In the accompanying choice experiment, flies were offered a yeast solution and a sucrose solution, each at 45, 90 or 180 g L^−1^ (nine combinations). We used the individual records supplied by K. P. Lee: cumulative intake over days 0–6, the interval of the no-choice intakes and of Fig. 3 of Lee et al. [7], for the 19–22 flies per treatment with a record on day 6. These data reproduce the published result: C:P 3.1–4.0 (mean 3.5) when sucrose was at 180 g L^−1^, and protein-biased intake when sucrose was dilute.

#### Specialist and generalist caterpillars

To ask what ING can infer from the more common single-concentration design, we analysed the no-choice and choice experiments of K. P. Lee on two pairs of noctuid caterpillars that differ in diet breadth: the generalist *Heliothis virescens* and the specialist *H. subflexa* [38], and the generalist *Spodoptera littoralis* and the grass specialist *S. exempta* [36, 37]. *Final-stadium larvae were confined individually to one of five synthetic foods with P:C (% dry mass) 35:7, 28:14, 21:21, 14:28 or 7:35, all with 42% protein plus digestible carbohydrate, or were offered two foods together (35:7 with 14:28 in Heliothis*; 35:7 with 21:21 in *Spodoptera*). We used each larva’s cumulative intake at the last record, by which time feeding had stopped or nearly stopped (no-choice: 53, 59, 60 and 99 larvae; choice: 12 per species). Data on the F1 hybrid of the *Heliothis* pair are analysed in the electronic supplementary material (Appendix S3).

### Regulatory model

Nutrient deviations were expressed proportionally to the target, *z*_*j*_ = (*x*_*j*_ − *µ*_*j*_)*/µ*_*j*_ for *j* ∈ {*P, C*}, so that isotropy means that equal proportional deviations in protein and carbohydrate carry equal weight. The metric in these coordinates, *Q*_*z*_, was parameterised by two unconstrained parameters (*a, b*) that guarantee tr(*Q*_*z*_) = 1 and positive definiteness and make isotropy the single interior point *a* = *b* = 0 (electronic supplementary material, Appendix S0). We report the anisotropy *ω*, which equals 0.5 under isotropy and approaches 1 when a single direction is regulated, and the angle *ϕ* of the principal axis from the proportional protein axis. To allow excess and deficit to differ, proportional deviations were rescaled when positive, *δ*_*j*_ = *z*_*j*_ if *z*_*j*_ ≤ 0 and 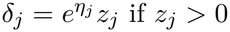, and the regulatory loss was

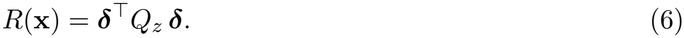

The quantity 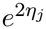 is the weight of an excess of nutrient *j* relative to an equal proportional deficit, and *η*_*j*_ = 0 recovers symmetric regulation. Acquisition cost was defined on the volume of food ingested. A diet with yeast mass *Y* and sucrose mass *S* per litre supplies *P* = 0.45 *Y* and *C* = 0.24 *Y* + *S*, so the food mass needed for intake (*P, C*) is 1.689*P* + *C*, and

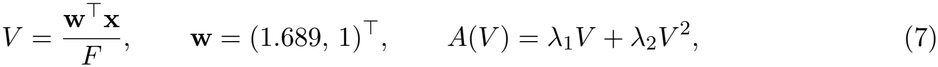

in µL day^−1^. We allowed *λ*_1_ either sign, since food can carry incentives as well as costs, and constrained *λ*_2_ *>* 0. Because the observed volumes stopped increasing below 180 g L^−1^, we also allowed an intake capacity, *V* ≤ *V*_max_.

### Exact forward solution

Writing the diet’s composition as unit-sum fractions **c**_*i*_, every point on rail *i* is **x** = *t* **c**_*i*_, and the volume eaten is *V* = *v*_*i*_ *t* with *v*_*i*_ = **w**^⊤^**c**_*i*_*/F*_*i*_. The forward problem therefore reduces to a single variable,

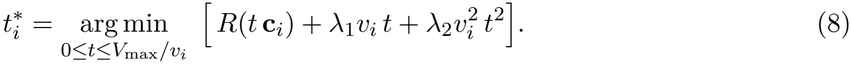

Under symmetric regulation this is the minimum of a parabola, available in closed form, and its optima at a given concentration lie exactly on the effective conic of Eq. 5. Under asymmetric regulation, the points where protein and carbohydrate cross their targets divide the rail into at most three intervals, on each of which the objective is again a parabola. The global optimum is the lowest of at most three candidates (each interval’s stationary point or nearer end), so corner solutions are always among the candidates and the solution is exact, without iterative optimisation (electronic supplementary material, Appendix S2). In the choice arena, with yeast and sucrose volumes *V*_*Y*_, *V*_*S*_ ≥ 0, the objective is piecewise quadratic in (*V*_*Y*_, *V*_*S*_), and we found its global minimum by enumerating every stationary point of the quadratic pieces, of the boundaries and of their intersections. Two forms of volume cost and capacity were compared, which are identical on a single food: shared between the two foods, as for a limit on total intake such as gut capacity, or applied to each food separately, as for separate handling of each food (Appendix S0).

### Likelihood, model comparison and prediction

For fly *j* on treatment *i*, let *y*_*ij*_ = log *t*_*ij*_. Intake is positive and its variation approximately multiplicative, and treatment means may deviate from the regulatory prediction by more than sampling error alone would allow. Thus, we modelled

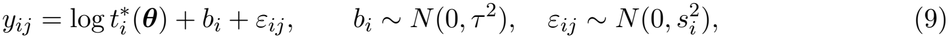

where 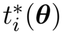 is the ING prediction and 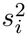 the within-treatment variance. The treatment means are sufficient statistics, so the likelihood is that of 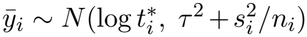. The among-treatment standard deviation *τ* measures departures from the regulatory prediction not attributable to sampling, and prevents the 973 flies from overstating the information about 28 diets. We fitted the 64 models obtained by crossing isotropic or anisotropic regulation; symmetric regulation or asymmetry in protein, carbohydrate or both; no cost, a linear cost, a quadratic cost or both; and the presence or absence of a capacity. The two models without costs or capacity are the GFN baseline in which concentration does not affect regulation. Parameters were estimated by maximum likelihood from 80 dispersed starting values per model, with a derivative-free simplex method [42] followed by quasi-Newton refinement, because the likelihood can be discontinuous where the optimum switches branch. Models were compared by AICc, with sample size equal to the 28 treatments [43]. Because flexible models can reproduce an array without capturing the process that generated it, we gave equal weight to out-of-sample prediction: leave-one-rail-out cross-validation tested generalisation to new nutrient ratios, and leave-one-concentration-out cross-validation tested whether the inferred costs generalise across environments. Prediction error is the root-mean-square error of treatment-mean log intake, expressed as a percentage. Uncertainty was quantified by parametric bootstrap (200 replicates per model; 44). To ask whether the data are compatible with the self-selected ratio, we profiled the likelihood over the target ratio *µ*_*C*_*/µ*_*P*_ from 1 to 6 for three representative architectures, re-estimating all other parameters at each value. For the best model we also computed profile likelihoods for the asymmetry, metric, cost and capacity parameters, and the correlations among bootstrap estimates (electronic supplementary material, Appendix S5).

### Simulations

We evaluated parameter recovery and model selection by simulating the Lee design exactly (28 treatments, observed sample sizes and within-treatment standard deviations, and the estimated *τ*) under seven scenarios with 100 data sets each, including the best model, weak asymmetry, individual variation in targets, fewer rails and doubled noise (electronic supplementary material, Appendix S0, Fig. S15). To test structural misspecification, we simulated data on the same design from six regulatory losses with the target, metric, asymmetry, costs, capacity and noise of the best model: the quadratic loss, a loss linear in distance and a Huber loss (both with large deviations penalised less steeply than under the quadratic), a loss that grows with the cube of distance (large deviations penalised more steeply), a quadratic loss in Box–Cox deviations (*β* = 0.5; deficits costlier and excesses cheaper), and an asymmetric LINEX loss with exponential tails. Each was fitted with three ING models that assume a quadratic loss (Appendix S5).

### External tests

#### Choice experiment

Parameters estimated from the no-choice array alone were used to predict the nine choice treatments. We report two sets of predictions. Prospective predictions use no information from the choice experiment. Calibrated predictions allow a single appetite scale *ρ*, with choice-experiment target *ρ****µ***, fitted to the choice amounts, because flies in the two experiments differed in overall consumption. Whether costs are shared between foods or food-specific is a structural assumption that the no-choice data cannot inform, so we report both. We also fitted both experiments jointly with common regulation, and used the later records (to day 24) to ask whether the self-selected ratio is defended over time (Appendix S0).

#### Performance landscapes

To relate regulation to fitness, we fitted full quadratic surfaces of lifespan, lifetime egg production and egg-production rate to the intakes of individual flies with `nutrigon` [19, 21, 45], and compared their optima with the ING target as angles in nutrient space. We then asked whether feeding could be explained as the maximisation of a measured trait, by replacing the regulatory loss in Eq. 1 with the negative fitted performance surface, with the same volume costs, and, in a second step, with additional linear and quadratic costs for each nutrient (Appendices A, S4 and S5).

### Single-concentration designs

All caterpillar foods had the same concentration, so any acquisition cost that depends on the amount eaten is a fixed function of *P* +*C*. Regulation and costs then combine into a single effective objective (Eq. 5), and the arrays identify only the apparent target and effective metric. Because the choice foods had the same concentration, the same effective objective applies to the choice treatment, which makes it an exact out-of-sample test. With five diets per species, we fitted the models to individual log intakes, 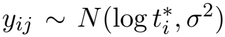, and tested lack of fit against a saturated model. The models were isotropic regulation, with or without asymmetry; anisotropic regulation; and its limit *ω* → 1, in which a single weighted sum *a*_*P*_ *P* + *a*_*C*_*C* = *k* is regulated and the array is a straight line. We summarise this linear rule by the relative weight of protein, *w* = *a*_*P*_ */a*_*C*_: with *w* = 1 larvae eat to a fixed total of protein plus carbohydrate, and with *w >* 1 protein counts more heavily, so that larvae on protein-rich foods stop eating at a lower total. Models were compared by AICc and leave-one-rail-out prediction. To ask whether the arrays locate the target, we profiled the likelihood of the anisotropic model over the direction of the target, from P:C 5.7:1 to 1:5.7. Uncertainty was quantified by resampling larvae within treatments (*B* = 500).

### Software

Analyses used R 4.3.3 [46] with `nutrigon` 0.1.0 [45], `mgcv` [47, 48] and `OptimaRegion` [49], and forward solvers written in C. On a single diet, the exact solver agreed with brute-force minimisation to within 3 *×* 10^−6^ in total intake, including strongly asymmetric, non-convex cases, and in the choice arena it was never worse than a 16-start numerical optimiser across 300 random parameter sets. A single script reproduces all analyses, figures and tables.

## Results

### The Lee design identifies the regulatory geometry

Before analysing the data, we asked whether the design of Lee et al. [7] contains enough information to recover the latent regulatory process. In simulations of the exact design, the target ratio was recovered without bias in every scenario with seven rails. For the best model, the estimated C:P was 1.57 [95% range 1.24, 1.86] for a true value of 1.57, and the anisotropy, protein excess:deficit weight, quadratic volume cost and capacity were all recovered without bias. AICc selected the generating model in 79–92% of simulated data sets (electronic supplementary material, Fig. S15, Table S5). Weak asymmetry (excess:deficit weight 0.37) was not detected, and with four rails or doubled noise the target ratio remained unbiased but anisotropy and the form of the acquisition cost were no longer reliably identified. Thus, the Lee design can identify strong asymmetry and anisotropy, although weak asymmetry would go undetected.

### Acquisition costs and an intake capacity shape the array

Next, we analysed how acquisition costs and intake capacity shaped intake on imbalanced diets. Acquisition costs were indispensable. The two models without costs or capacity, in which concentration does not affect regulation, were the worst of the 64 models (ΔAICc ≥ 82), and predicted held-out rails and concentrations with errors of 52–74% (Table 1). With acquisition costs, the leading models predicted held-out rails with errors of 8–16%. The volumes eaten showed the signature of an intake capacity. From 360 to 180 g L^−1^, flies increased the volume ingested 1.4–2.5-fold on every rail, as expected from compensatory feeding, but below 180 g L^−1^ volume levelled off at about 1.6–1.9 µL day^−1^ on intermediate rails. Accordingly, the best model combined anisotropic and asymmetric regulation with a quadratic volume cost and an intake capacity (Aniso+AsymPC+L2+Cap; AICc = −44.2; Table 1; Fig. 2). It was followed by the same model with an additional linear cost (ΔAICc = 3.3) and by a model with carbohydrate asymmetry only (ΔAICc = 3.9); without capacity, the best model was 7.0 AICc units worse. It also predicted held-out rails best (8.2%), and held-out concentrations with an error of 12.9%, close to the best value among all models (11.0%). The capacity was estimated at *V*_max_ = 1.75 [1.66, 1.92] µL day^−1^ and was active on seven dilute treatments, where predicted intakes lie on a line of constant volume rather than on the conic (Fig. 2a,b). The among-treatment standard deviation was small (*τ* = 0.045 [0.00005, 0.057]), so the best model leaves little departure from the regulatory prediction beyond sampling error. In the symmetric model without capacity, the apparent target moved towards the origin with dilution, as predicted by Eq. 5 (electronic supplementary material, Fig. S1). Food concentration therefore separated the latent target from the cost of acquiring it, under the assumption that concentration does not itself change regulation.

**Figure 2.**
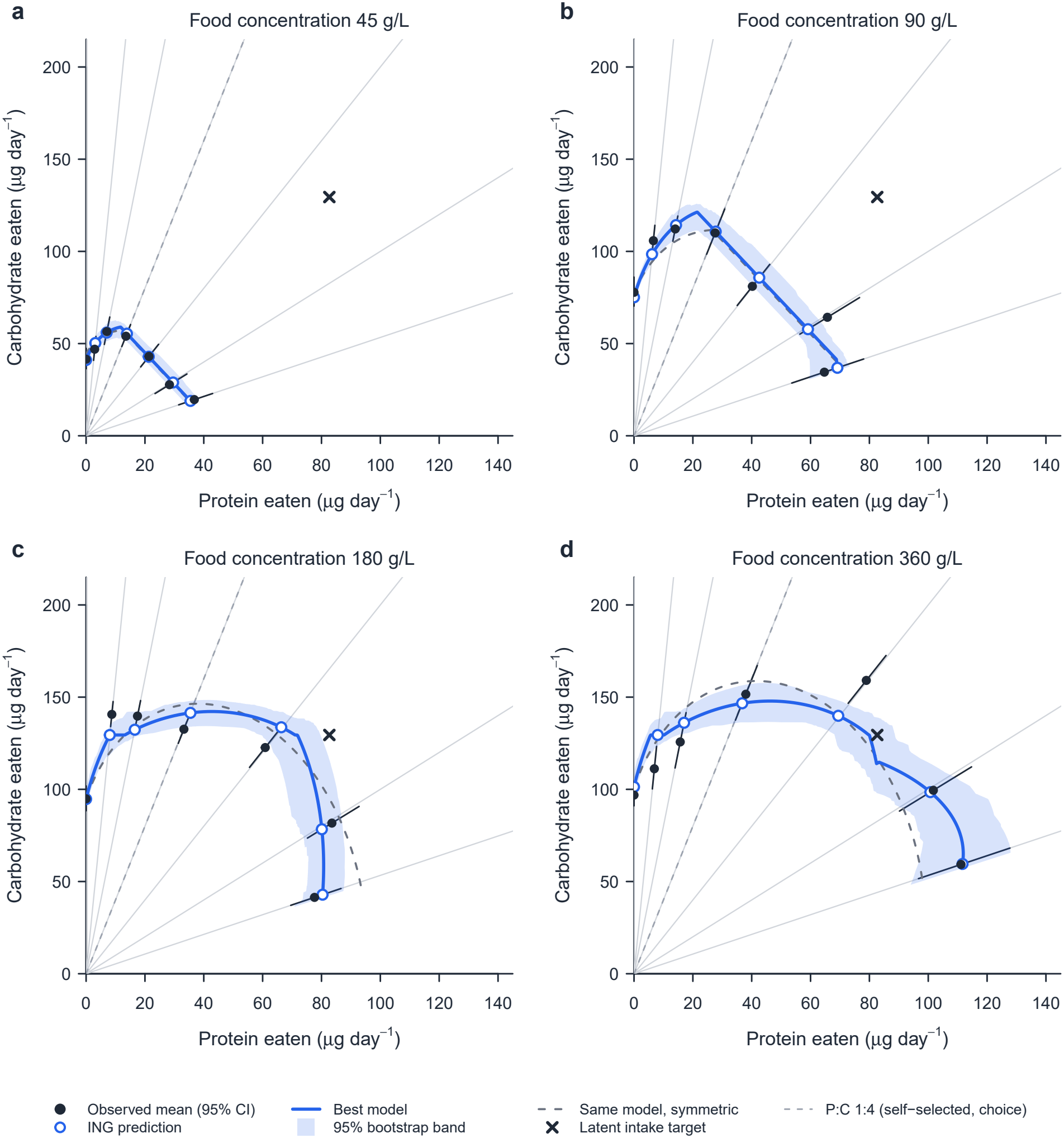
No-choice intake arrays of Lee et al. [7] and the fitted ING model, at food concentrations of (a) 45, (b) 90, (c) 180 and (d) 360 g L^−1^. Filled points: observed treatment means with 95% intervals along each rail. Open circles and solid line: predictions of the best model (Aniso+AsymPC+L2+Cap: anisotropic and asymmetric regulation, quadratic volume cost and intake capacity); shaded band: pointwise 95% interval of the predicted rule of compromise along each rail, from 200 parametric-bootstrap refits. Dashed line: the same model without asymmetry. ×: latent intake target; dashed grey rail: P:C 1:4, the ratio self-selected in the choice experiment. At 45 and 90 g L^−1^ the capacity binds on intermediate rails, where predicted intakes lie on a line of constant volume. Corners and the abrupt switch at 360 g L^−1^ (near P:C 1:1.4) are described in the electronic supplementary material (Appendix S2); the band widens where their position varies among bootstrap refits.

**Figure 3.**
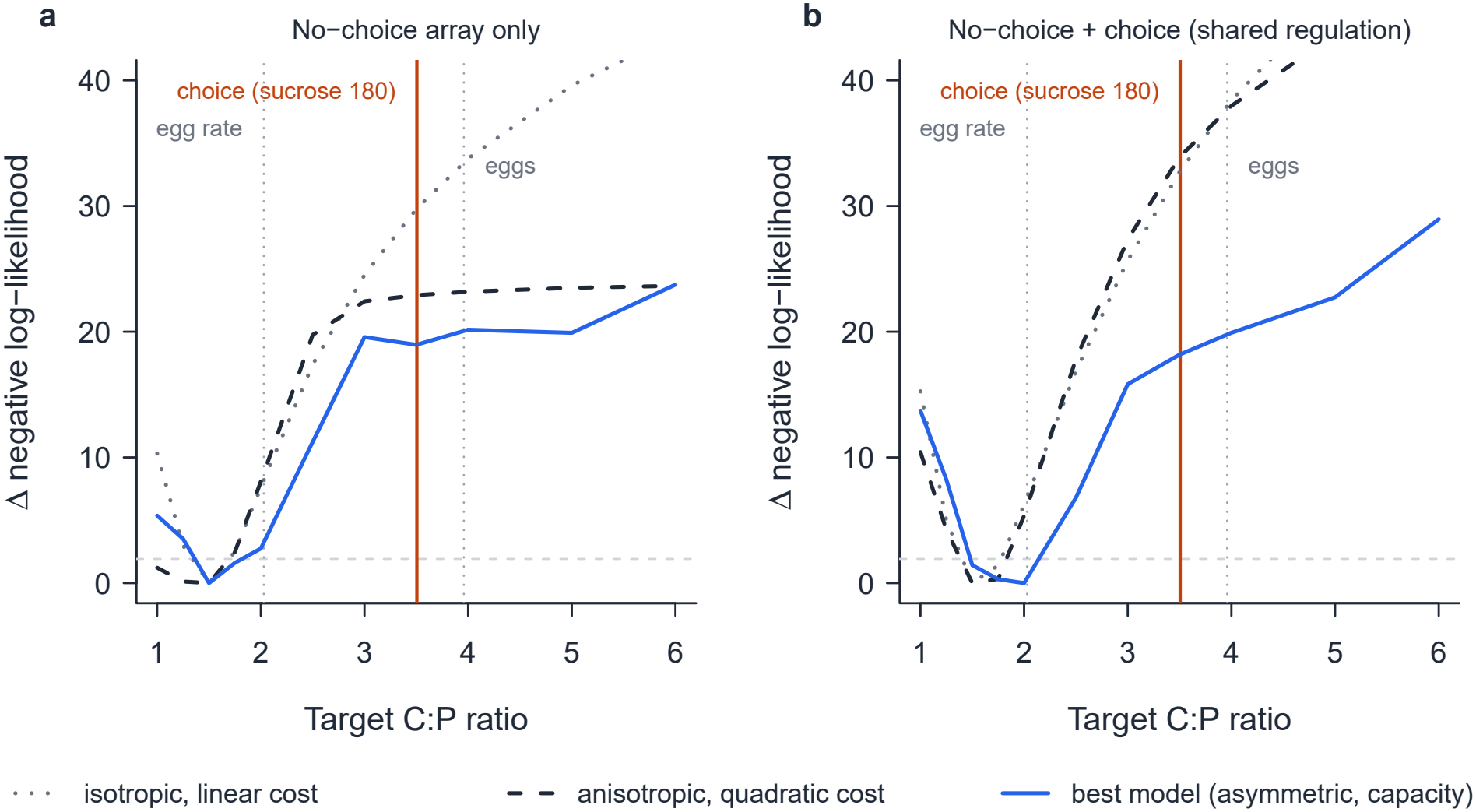
Identifiability of the intake target. Profile negative log-likelihood of the target C:P ratio (all other parameters re-estimated at each value), relative to its minimum, for three model structures: isotropic regulation with a linear cost, anisotropic regulation with a quadratic cost, and the best model. (a) No-choice data only. (b) No-choice and choice data fitted jointly with shared regulation. Dashed horizontal line: 1.92 (approximate 95% profile interval). Solid vertical line: C:P self-selected in the choice experiment at sucrose 180 g L^−1^; dotted lines: optima of egg-production rate and lifetime egg production.

**Table 1.**
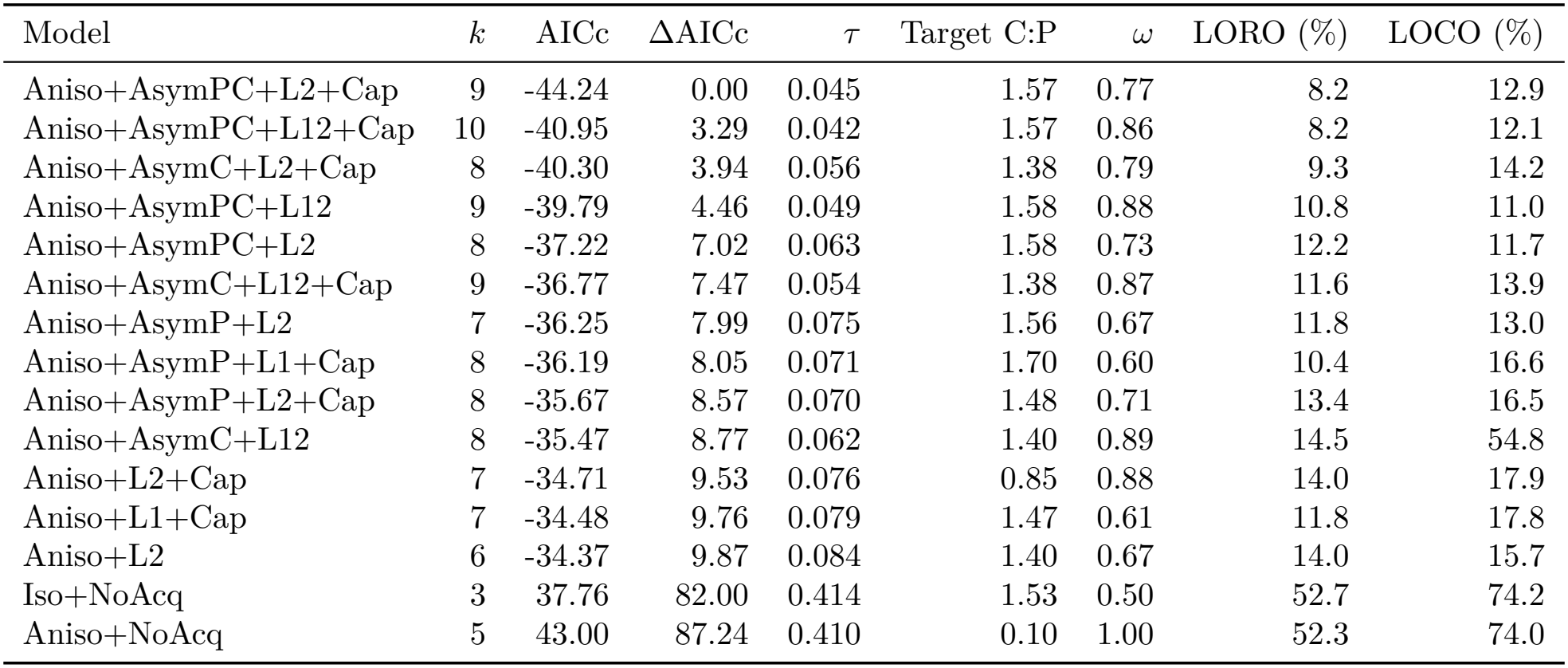
ING models fitted to the no-choice array of Lee et al. [7]: models within 10 AICc units of the best, and the two models without acquisition costs or capacity (all 64 models in Table S1). *k*: number of parameters, including the among-treatment SD *τ*. Target C:P: ratio of the latent intake target; *ω*: anisotropy (0.5 = isotropic). LORO and LOCO: leave-one-rail-out and leave-one-concentration-out prediction error of treatment-mean intake. Model codes: Iso/Aniso, isotropic or anisotropic regulation; AsymP, AsymC, AsymPC, excess–deficit asymmetry in protein, carbohydrate or both; L1, L2, L12, linear, quadratic or both volume costs; NoAcq, no acquisition cost; Cap, intake capacity.

### Regulation is anisotropic and asymmetric

The latent intake target was ***µ*** = (82.7, 129.5) µg day^−1^, a P:C of 1:1.57 [1:1.32, 1:1.89] (Table 2). Regulation was anisotropic (*ω* = 0.77 [0.70, 0.85]), with the principal axis 4.8° [0.5, 12.8] from the proportional protein axis: proportional deviations along the principal axis were weighted 3.4 times more heavily than deviations along the minor axis, which lies close to the carbohydrate axis. Regulation was also strongly asymmetric. An excess of protein weighed only 8% [3, 20] as much as an equal protein deficit, whereas an excess of carbohydrate weighed more than an equal carbohydrate deficit (3.7 [1.7, 96]). Profile likelihoods confirmed the direction of both asymmetries: symmetric penalties were excluded for protein (95% profile interval of the weight 0.03–0.25) and carbohydrate (1.9–19.5). The size of the carbohydrate asymmetry, however, was poorly determined, because few diets push carbohydrate far above its target, so we interpret the direction of the two asymmetries rather than their magnitude. The other components were separately identified, with closed profile intervals, and the costs and capacity were at most weakly correlated with any other parameter among bootstrap estimates (|*r*| ≤ 0.37; electronic supplementary material, Appendix S5). Together with a weak negative interaction between nutrients (*q*_*PC*_ = −0.046 [−0.088, −0.007]), this asymmetry produced the corners and the switch predicted by the theory (Fig. 2c,d). Carbohydrate was held exactly at its target on carbohydrate-rich diets at the two highest concentrations, and at 360 g L^−1^ predicted intake switched abruptly near P:C 1:1.38, with a jump about 13 times the change between neighbouring diets.

**Table 2.**
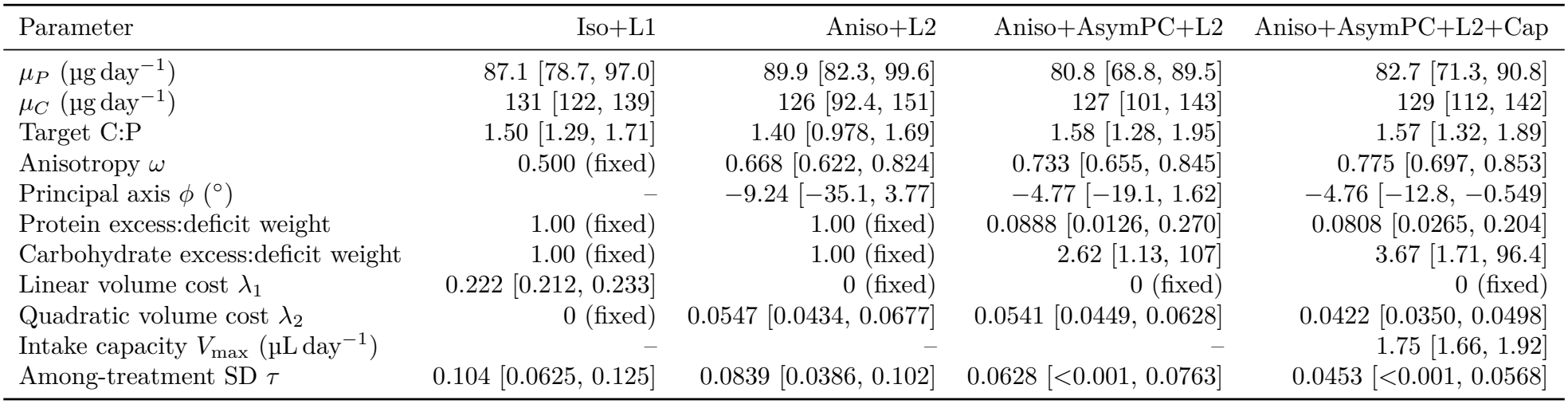
Parameter estimates of four ING architectures, with 95% parametric-bootstrap intervals (200 replicates); the best model is Aniso+AsymPC+L2+Cap. Excess:deficit weights are 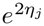, the weight of an excess of nutrient *j* relative to an equal proportional deficit (1 = symmetric). Fixed: parameter absent from the model. Model codes: Iso/Aniso, isotropic or anisotropic regulation; AsymP, AsymC, AsymPC, excess–deficit asymmetry in protein, carbohydrate or both; L1, L2, L12, linear, quadratic or both volume costs; NoAcq, no acquisition cost; Cap, intake capacity.

| Parameter | Iso+L1 | Aniso+L2 | Aniso+AsymPC+L2 | Aniso+AsymPC+L2+Cap |
|---|---|---|---|---|
| *μ<sub>P</sub>* (µg day<sup>−1</sup>) | 87.1 [78.7, 97.0] | 89.9 [82.3, 99.6] | 80.8 [68.8, 89.5] | 82.7 [71.3, 90.8] |
| *μ<sub>C</sub>* (µg day<sup>−1</sup>) | 131 [122, 139] | 126 [92.4, 151] | 127 [101, 143] | 129 [112, 142] |
| Target C:P | 1.50 [1.29, 1.71] | 1.40 [0.978, 1.69] | 1.58 [1.28, 1.95] | 1.57 [1.32, 1.89] |
| Anisotropy *ω* | 0.500 (fixed) | 0.668 [0.622, 0.824] | 0.733 [0.655, 0.845] | 0.775 [0.697, 0.853] |
| Principal axis *ϕ* (°) | – | −9.24 [−35.1, 3.77] | −4.77 [−19.1, 1.62] | −4.76 [−12.8, −0.549] |
| Protein excess:deficit weight | 1.00 (fixed) | 1.00 (fixed) | 0.0888 [0.0126, 0.270] | 0.0808 [0.0265, 0.204] |
| Carbohydrate excess:deficit weight | 1.00 (fixed) | 1.00 (fixed) | 2.62 [1.13, 107] | 3.67 [1.71, 96.4] |
| Linear volume cost *λ*<sub>1</sub> | 0.222 [0.212, 0.233] | 0 (fixed) | 0 (fixed) | 0 (fixed) |
| Quadratic volume cost *λ*<sub>2</sub> | 0 (fixed) | 0.0547 [0.0434, 0.0677] | 0.0541 [0.0449, 0.0628] | 0.0422 [0.0350, 0.0498] |
| Intake capacity *V*<sub>max</sub> (µL day<sup>−1</sup>) | – | – | – | 1.75 [1.66, 1.92] |
| Among-treatment SD *τ* | 0.104 [0.0625, 0.125] | 0.0839 [0.0386, 0.102] | 0.0628 [<0.001, 0.0763] | 0.0453 [<0.001, 0.0568] |

### The latent target is not the self-selected ratio

Using only the no-choice data, the profile likelihood of the target ratio had its minimum near P:C 1:1.5 (Fig. 3a). This was substantially more protein-rich than either the commonly reported 1:4 or the 1:3.5 self-selected at sucrose 180 g L^−1^ in the choice data. Fixing the target at 1:4 increased the negative log-likelihood by 20.2 in the best model, 23.2 in the anisotropic model with a quadratic cost and 33.8 in the isotropic model with a linear cost, and fixing it at 1:3.5 likewise worsened the fit (ΔnLL = 19.0–29.8). Adding the choice data, under the assumption that the same regulation applied in both experiments, shifted the profile minimum to P:C 1:2, and a target of 1:4 remained poorly supported (ΔnLL ≥ 19.9; Fig. 3b). Allowing a separate target for the choice experiment improved AICc by only 1.0 unit, and that target (P:C 1:2.7) remained more protein-rich than the observed choice. The target ratio was also stable across the leading models (P:C 1:1.40–1:1.58).

Interpreting this target as the physiological target depends on the regulatory loss being well described by a quadratic. We therefore simulated data from five non-quadratic losses and fitted them with models that assume quadratic regulation (electronic supplementary material, Table S17). For a true target of P:C 1:1.57, losses that penalise large deviations less steeply than a quadratic (linear in distance and Huber) gave estimates that were too protein-rich (median P:C 1:1.16 and 1:1.34), whereas a loss that penalises them more steeply and the Box–Cox loss gave estimates that were too carbohydrate-rich (1:1.85 and 1:2.00). AICc did not detect these departures. The numerical value of the target is therefore model-dependent by up to about a quarter, beyond its interval within the quadratic model. Its distance from the self-selected ratio was not: none of 600 simulated data sets gave an estimate beyond P:C 1:2.6. Thus, the target that regulation defends in the no-choice array lies near 1:1.6 under every model we fitted, and none of the departures we tested could move it to 1:4.

### The no-choice fit transfers only partly to the choice experiment

Parameters estimated from the no-choice experiment captured much of the variation in self-selected ratios, but systematically underestimated carbohydrate intake when concentrated sucrose was available (Fig. 4; electronic supplementary material, Table S19). Prospective predictions, which used no information from the choice experiment, were more accurate when costs and capacity applied separately to each food: the best model predicted the nine self-selected ratios with *r* = 0.80 (log-scale RMSE 0.40), against *r* = 0.69 (RMSE 0.93) with shared costs. Observed volumes also supported a separate capacity for each food: total intake in the choice experiment reached 2.8 µL day^−1^, above the single-food capacity, whereas intake of the most dilute yeast solution reached about 1.8 µL day^−1^, matching it. Joint fits to both experiments likewise favoured food-specific costs and capacity (AICc = −36.0; next model ΔAICc = 4.7). All versions correctly predicted that flies offered dilute sucrose eat relatively more protein, which in the model arises because obtaining carbohydrate from a dilute solution requires ingesting a larger volume. Calibrating overall appetite to the choice amounts (*ρ* = 0.49–0.58) gave *r* = 0.85 (RMSE 0.47) with food-specific costs and *r* = 0.60 (RMSE 0.62) with shared costs.

**Figure 4.**
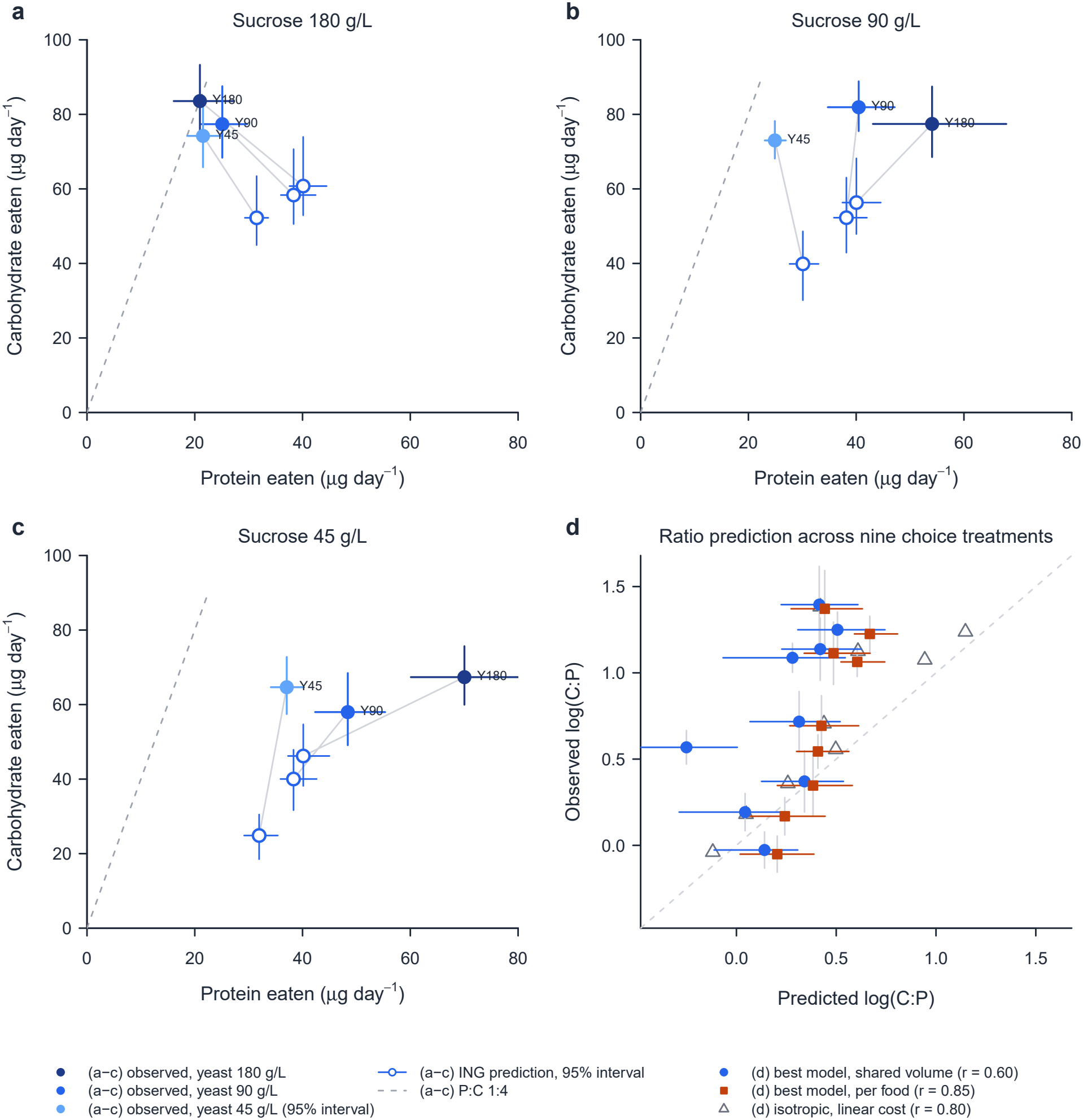
Out-of-sample prediction of the choice experiment from parameters estimated on the no-choice data only, calibrated by a single appetite scale fitted to the choice amounts (prospective predictions, with no calibration, are in the electronic supplementary material, Table S19). (a–c) Observed (filled; mean intake over days 0–6 with 95% intervals from the individual flies) and predicted (open) intakes for the three yeast concentrations at sucrose (a) 180, (b) 90 and (c) 45 g L^−1^, with volume cost and capacity shared between the two foods; bars: 95% bootstrap intervals of the predictions (200 refits of the best model, appetite scale re-estimated for each); dashed line: P:C 1:4. (d) Observed against predicted log(C:P) across the nine treatments for the best model, with volume cost and capacity shared between the two foods (circles, as in a–c) or applied to each food separately (squares), with 95% bootstrap intervals, and for the isotropic model with a linear cost (triangles); grey vertical bars: 95% sampling intervals of the observed ratios; dashed line: 1:1.

The main predictive failure concerned flies offered concentrated sucrose. At sucrose 180 g L^−1^, observed ratios ranged from P:C 1:3.1 to 1:4.0 (mean 1:3.5), whereas the best model predicted 1:1.6–1:2.1 across cost structures and calibrations, and only three of the nine observed ratios fell within their 95% prediction intervals. Variation among choice treatments beyond sampling error was about five times that in the no-choice experiment (*σ*_*c*_ = 0.24 against *τ* = 0.045). Neither uncertainty in the composition of yeast nor a palatability reward for sucrose estimated from the choice data resolved the mismatch (electronic supplementary material, Table S3). The self-selected ratio was also not stable over time. At sucrose 180 g L^−1^, the cumulative ratio shifted from P:C 1:3.2 over days 0–3 to 1:4.4 over days 0–12, and over the full 24 days the treatments diverged rather than converged: the among-treatment standard deviation of log C:P increased from 0.46 [0.40, 0.54] in days 0–3 to 0.75 [0.63, 0.94] in days 21–24 (electronic supplementary material, Fig. S12). Thus, the ratio selected in the choice arena is not a defended set point, and its carbohydrate bias requires processes beyond those that explain the no-choice array.

### Measured performance traits do not explain intake regulation

The fitted performance surfaces placed maximum lifespan, lifetime egg production and egg-production rate at P:C 1:9.2, 1:3.96 and 1:2.03, respectively (electronic supplementary material, Fig. S16, Table S20). The latent target was closest to the optimum for egg-production rate (angular separation 6.3° [1.4, 18.3]), and further from those of lifetime egg production (18.4° [6.0, 25.7]) and lifespan (26.4° [20.7, 33.5]; Table S21). To test whether this proximity could explain feeding, we fitted models in which flies maximised each trait net of the same volume costs. These models received far less support than ING (AICc 50.0 against −44.2), and their best fits approached constant-volume feeding, with little contribution from the trait. With additional linear and quadratic costs for each nutrient, performance-based models fitted as well as symmetric anisotropic ING (AICc −30.4 to −31.2), but no better than the same nutrient costs without any trait (AICc −34.0 and −35.2; likelihood-ratio statistics for the trait ≤ 0.4; electronic supplementary material, Table S18). This follows from the model structure: freely estimated nutrient costs absorb the linear and squared terms of a quadratic performance surface, so these objectives are constrained versions of ING, and the best ING model retained an advantage of 13.1 AICc units through its asymmetry. Together, these results indicate that no single measured performance trait, combined with the costs considered here, explains the observed intake. They do not imply that feeding is unrelated to fitness; rather, with these data, maximisation of performance under unknown costs cannot be distinguished from regulation towards a latent target.

### Single-concentration arrays reveal regulatory priorities but not targets

The caterpillar data allowed us to ask what ING can infer when diets vary in nutrient ratio but not in concentration, a design that is common in the GFN literature [e.g., 50, 51]. In all four species, the no-choice array was well described by a straight line (Fig. 5a–d; Table 3). The linear rule received the strongest support, with AICc 2.7–4.7 units below the next model, no detectable lack of fit (*p* = 0.36–0.86) and prediction errors of 2.8–6.0% on held-out diets, whereas isotropic regulation fitted substantially worse (ΔAICc 35–48). As predicted by the evolute, these nearly straight arrays carried no information on the target ratio: the profile negative log-likelihood varied by less than 0.02 units across target ratios from P:C 5.7:1 to 1:5.7, compared with more than 20 units over a narrower range in *Drosophila* (Fig. 5e). The arrays nevertheless identified the relative weighting of protein and carbohydrate.

**Figure 5.**
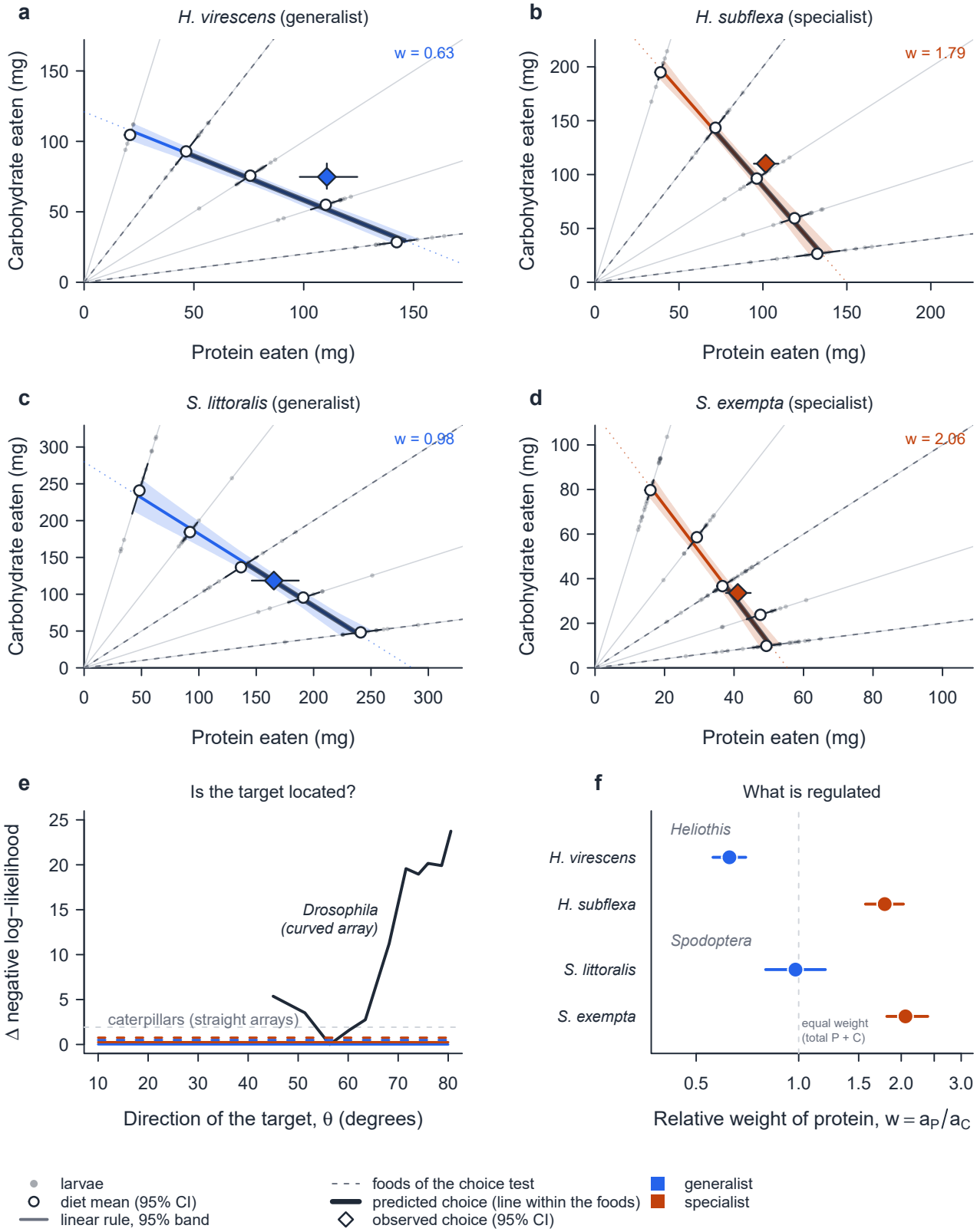
ING applied to two specialist–generalist pairs of caterpillars studied at a single food concentration: (a) *Heliothis virescens* (generalist), (b) *H. subflexa* (specialist), (c) *Spodoptera littoralis* (generalist) and (d) *S. exempta* (specialist). Grey points: cumulative intake of individual larvae on the five foods (grey rails); open circles: geometric means with 95% intervals along each rail. Coloured line and band: the fitted linear rule *a*_*P*_ *P* + *a*_*C*_*C* = *k* and its pointwise 95% bootstrap band (dotted: extension beyond the foods). Dashed rails: the two foods offered together in the choice treatment; the thick black segment is the part of the line between them, where the rule predicts the choice intake; diamond: observed choice intake (geometric mean, 95% intervals). *w* = *a*_*P*_ */a*_*C*_: relative weight of protein in the regulated sum. (e) Profile negative log-likelihood of the direction of the target (angle from the protein axis), relative to its minimum: flat for the four caterpillar species (lines offset slightly for visibility), whose straight arrays do not locate the target, and sharply curved for *Drosophila* (best model, no-choice data; the profile was computed for C:P 1–6). Dashed horizontal line: 1.92. (f) *w* with 95% bootstrap intervals; the dashed line (*w* = 1) corresponds to eating to a fixed total of protein plus carbohydrate.

**Table 3.** ING applied to two specialist–generalist pairs of caterpillars studied at a single food concentration (the *Heliothis* hybrid: Appendix S3, Table S3.3). Linear: the rule *a*_*P*_ *P* +*a*_*C*_*C* = *k*, in which a single weighted sum of protein and carbohydrate is regulated (the limit *ω* → 1 of the anisotropic metric). Lowest AICc: the best model and its margin, in AICc units, over the next model (Table S14). LOF *p*: lack-of-fit test of the linear rule against one mean per food. Profile range: range of the profile negative log-likelihood of the anisotropic model over target directions from P:C 5.7:1 to 1:5.7 (a range near zero means that the direction of the target is not identified). *w*: weight of protein relative to carbohydrate in the regulated sum; level: the regulated sum in carbohydrate equivalents (cumulative intake to the end of feeding). Choice deviation: excess of the regulated sum in the choice treatment over the no-choice level (0: on the no-choice line). *n*: larvae in the no-choice treatments (12 per species in the choice treatment). Brackets: 95% bootstrap intervals (larvae resampled within treatments, *B* = 500).

| Species | Diet breadth | *n* | Lowest AICc<br>(margin) | LOF *p* | Profile range<br>(ΔnLL) | *w* = *a<sub>P</sub>*/*a<sub>C</sub>* | Level *k*/*a<sub>C</sub>*<br>(mg) | Choice deviation (%) |
|---|---|---|---|---|---|---|---|---|
| *H. virescens* | generalist | 53 | Linear (3.2 over Aniso) | 0.65 | 0.02 | 0.63 [0.56, 0.70] | 121 [113, 128] | 20 [8, 31] |
| *H. subflexa* | specialist | 59 | Linear (4.2 over Aniso) | 0.86 | 0.00 | 1.79 [1.57, 2.03] | 268 [249, 288] | 9 [3, 16] |
| *S. littoralis* | generalist | 60 | Linear (4.7 over Aniso) | 0.75 | 0.00 | 0.98 [0.80, 1.20] | 280 [248, 317] | 0 [−10, 11] |
| *S. exempta* | specialist | 99 | Linear (2.7 over Iso+AsymPC) | 0.36 | 0.00 | 2.06 [1.81, 2.39] | 114 [105, 125] | 4 [−5, 15] |

These weights differed consistently between specialists and generalists. In both genera, the specialist assigned protein two to three times the relative weight estimated for the generalist (Fig. 5f). In *Heliothis*, the protein weight was *w* = 1.79 [1.57, 2.03] in the specialist *H. subflexa* and 0.63 [0.56, 0.70] in the generalist *H. virescens*, a ratio of 2.86 [2.41, 3.38]. In *Spodoptera*, it was 2.06 [1.81, 2.39] in the specialist *S. exempta* and 0.98 [0.80, 1.20] in the generalist *S. littoralis*, a ratio of 2.10 [1.67, 2.70]. With *w* ≈ 1, *S. littoralis* maintained a nearly constant total intake of protein plus carbohydrate, whereas both specialists ate less in total as foods became more protein-rich, consistent with stronger limitation of protein intake at the expense of carbohydrate. These differences were evident from the first day of feeding (electronic supplementary material, Fig. S11), and the F1 hybrid of the *Heliothis* pair had a protein weight similar to that of its specialist mother (*w* = 1.54 [1.11, 2.15]; Appendix S3). In the choice treatments, intake was consistent with the no-choice line in both *Spodoptera* species (deviations of 0.5% [−10.0, 11.2] and 3.8% [−4.6, 14.8]), whereas *Heliothis* larvae ate more of the regulated sum than predicted (20% [8, 31] in *H. virescens* and 9% [3, 16] in *H. subflexa*; Fig. 5a–d).

## Discussion

For over three decades, the GFN has allowed research to describe how animals balance nutrients on balanced and imbalanced diets [1, 3, 4, 16]. Intake targets, rules of compromise and nutritional trade-offs are now studied in insects, spiders, fish, birds, mammals, humans and even unicellular organisms [e.g., 9, 14, 52, 53]. However, the intake target is primarily read from a choice experiment, and the rule of compromise is classified by the geometry of the no-choice array, with limited inferential frameworks to integrate them [6, 16, 54]. Here, we presented the Inverse Nutritional Geometry (ING), a framework that treats a nutritional array as the outcome of a latent regulatory process and asks which processes could have produced it. In *D. melanogaster*, variation in dietary ratio and concentration allowed us to estimate a latent intake target, unequal responses to nutrient excesses and deficits, and acquisition constraints. The inferred target was more protein-rich than the ratio selected when concentrated sucrose was available, and no single measured performance trait explained the intake patterns. In specialist and generalist caterpillars, nearly straight arrays instead identified the relative weighting of nutrients without locating a target. Together, these findings show that nutritional arrays can reveal regulatory priorities, and that the same framework identifies which additional observations are needed to distinguish alternative explanations of feeding. ING placed the target defended in the no-choice array near P:C 1:1.6, whereas flies offered concentrated sucrose and yeast selected about 1:4 [7]. A target of 1:4 was rejected under every model architecture, with or without the choice data, and simulations from heavier- or lighter-tailed regulatory losses shifted the inferred target by up to about a quarter, but never towards 1:4. The value of 1:1.6 should therefore be read as the target of the fitted regulatory model, with an uncertainty larger than its likelihood interval, rather than as a physiological constant. Two lines of evidence suggest that the self-selected ratio reflects the conditions of the choice experiment rather than the target that regulation defends. First, the model predicted the protein-biased intake of flies offered dilute sucrose, which arises from the cost of ingesting a dilute food; choice intake therefore depends on the foods offered, as expected if it is a compromise between regulation and acquisition. Second, no model reproduced the carbohydrate bias at concentrated sucrose, and this bias grew and diverged among treatments over time rather than converging on a defended ratio. Something specific to the choice arena, such as the attractiveness of concentrated sucrose or differences in how flies feed when two capillaries are available, appears to push intake towards carbohydrate beyond what the no-choice array predicts.

Nonetheless, two other experiments support this interpretation (electronic supplementary material, Appendix S3). Jensen et al. [23] also found that flies offered a pure-sucrose solution against a protein-containing food regulated near P:C 1:4, in a different laboratory, strain and diet chemistry. A single additional parameter, a small and nearly fixed limit on the volume of the protein-containing food, reproduced both the carbohydrate bias and its variation among food pairs. In contrast, males offered two *mixed* foods, without a pure-sucrose option, selected P:C 1:1.5–1:1.7 at all three concentrations tested [55], close to the latent target estimated here. Thus, the widely cited 1:4 could be a property of designs that offer sucrose on its own, rather than of the intake target. This is important to note because self-selected ratios are the usual estimate of the intake target in the GFN literature [1, 56], and their coincidence with trait optima has been used to argue that animals regulate towards reproductive optima [7]. ING provides a way to estimate the target from the no-choice array, and to test whether a choice experiment is consistent with it.

Models without acquisition costs were the worst of all those fitted, and food concentration separated the latent target from the cost of reaching it, as the theory predicted. This separation is conditional on concentration not changing regulation itself: a target that moved in proportion to 1*/F* would be indistinguishable from a linear cost. Experiments that change handling costs at a fixed concentration, or that offer choices at several concentrations, could test this assumption directly. Flies compensated for dilution by eating more volume, but volume levelled off at about 1.75 µL day^−1^, which the model represents as an intake capacity. A capacity is consistent with physical limits on ingestion, such as crop or gut volume, but it is a phenomenological bound and could equally reflect time limits on feeding from a capillary. ING also revealed that regulation itself was strongly asymmetric: flies tolerated over-eating protein to avoid an excess of carbohydrate. Asymmetries of this kind are central to the protein leverage hypothesis, in which the priority given to protein drives over-consumption of energy on low-protein diets [13, 57]. ING estimates this priority directly, as the relative weights of deficits and excesses of each nutrient, and therefore offers a quantitative measure of the strength of leverage that can be compared across species, sexes, diets and contexts. The corners and abrupt switches that asymmetry generates are properties of a representative individual; in a population whose members differ in target or capacity they would be smoothed in mean intake, and they mark where the rule of compromise changes regime.

It is worth highlighting what the performance analyses do and do not show. The latent target was closest to the ratio that maximised egg-production rate, but differed from all three trait optima, and models that maximised a trait net of volume costs fitted far worse than ING. With nutrient-specific costs, fitness-based objectives fitted as well as symmetric ING, but the traits then added nothing to the costs. A quadratic fitness objective with free costs is itself a quadratic objective, so intake data alone cannot distinguish the maximisation of fitness under unknown costs from regulation towards a target. This identification problem is general, and it applies to any attempt to explain intake from performance landscapes [8, 19, 21]. Comparing targets inferred from intake with performance surfaces, as ING allows, evaluates the link between regulation and fitness without presuming that feeding maximises a single measured trait.

The caterpillar analyses show that an array can be informative even when it cannot locate a target. Their nearly straight arrays identified a regulated combination of protein and carbohydrate, with specialists assigning protein two to three times the relative weight found in generalists, which quantifies the contrasts described for *Heliothis* and *Spodoptera* [36–38]. These comparisons are replicated examples consistent with differences associated with diet breadth rather than a general specialist–generalist distinction. Indeed, narrow diet breadth has been associated with an arc-shaped array in locusts [58], with a protein-weighted linear array here, and with regulation of bulk in forest tent caterpillars [59]. In ING, these outcomes correspond to different values of the anisotropy of the metric, which separates arcs from lines, and of the weights in the regulated combination, which separate nutrient-specific regulation from regulation of food volume. Consequently, ING provides the common scale on which the comparative test of diet breadth and regulation called for by Raubenheimer and Simpson [58] and Behmer [56] can now be done, with parameters and uncertainty estimated in the same way for every species.

The contrast between the two data sets also yields general design principles. A single concentration identifies the regulated combination but not the target, nor the separation between regulation and costs; several concentrations within each ratio identify both, provided that concentration does not change regulation; enough ratios are needed to resolve curvature, because curvature is what locates the target; and complementary foods provide an independent test of the fitted rule. Because ING is generative, these principles can be applied before an experiment, by simulating candidate designs and checking which quantities they identify [see also 41].

ING belongs to a broad class of inverse methods that recover the objective an agent optimises from the choices it makes under known constraints, from revealed preference in economics [29, 30] to inverse optimal control and inverse reinforcement learning [31, 32] and process-based inverse modelling in ecology [33, 60, 61]. Nutritional geometry is well suited to this approach, because the experimenter sets the constraint (the rail and the concentration of each food) and its central objects, targets, rules of compromise and acquisition costs, are explicit hypotheses about process. Treating them as likelihood parameters has three practical consequences. First, competing hypotheses about regulation, such as closest-distance rules [6, 16, 17], symmetric or asymmetric weighting of excesses and deficits, and regulation of nutrients or of bulk, become nested models that can be compared formally. Second, the parameters can be compared across sexes, populations, developmental stages, environments and species with measures of uncertainty, which is what comparative and experimental-evolution studies of regulation require [62]. Third, ING states when a quantity cannot be estimated from a given design, which protects against over-interpreting arrays that do not contain the information. The same logic applies wherever animals are given foods of known composition, from insects and predators [52] to rodents and humans [9, 57], and to organisms without a nervous system [53]. Existing GFN data sets, many of which include several concentrations of each food, could be reanalysed in this way to build the first quantitative comparative database of nutrient regulation.

It is worth noting that ING approximates the regulatory loss by a quadratic around the target [15, 35]. Our simulations showed that this approximation affects the value of the target more than its likelihood interval suggests, although not the qualitative conclusions, and that model selection among quadratic architectures does not detect it; flexible losses would need designs with more rails far from the target. The model describes the mean intake of each treatment and does not represent individual variation in targets or capacities, which a hierarchical version of ING could estimate where individual intake is measured repeatedly [63]. The regulatory metric is estimated from intake over a fixed period, whereas regulation is dynamic, and a dynamic version of ING will describe how intake approaches the target over time. Finally, although we used two-nutrient examples, the geometric results and exact solvers extend to more dimensions, where the rule of compromise on radial rails becomes an ellipsoid through the origin and the target. This is relevant because many nutritional problems involve more than two nutrients [64, 65].

## 1 Conclusion

ING turns the nutritional array from a pattern to be classified into data from which the processes of regulation can be estimated. As the GFN expands to social groups, communities and multidimensional nutritional niches, comparable estimates of regulation become increasingly useful [5, 11, 12, 64, 66]. ING contributes to this development as a process-based inverse method [33]: candidate mechanisms generate intake predictions, and their support is assessed against observations. Its likelihood framework accommodates uncertainty, comparisons among regulatory hypotheses, and predictions for foods not used in fitting. ING also outlines its limits when parameters cannot be estimated and better experimental designs are needed, in line with ongoing efforts to improve design-of-experiments in the GFN literature [41, 67, 68]. Future comparative studies using the ING will provide useful insights into the regulation of nutrition across species and dietary environments.

## Ethics

This study reanalysed existing data from experiments on insects (*Drosophila melanogaster* and noctuid caterpillars). No ethical approval was required.

## Data accessibility

All data and code needed to reproduce the analyses, figures and tables are provided as electronic supplementary material. These include the individual no-choice and choice data of Lee et al. [7], the caterpillar data of Lee et al. [36, 37, 38] and the data on the *Heliothis* hybrid, all shared by K. P. Lee; the choice data of Morimoto and Wigby [55]; and the intake data of Jensen et al. [23], taken from their Table S2 and, for the choice experiment, extracted from their Fig. 4. Code and data will be made available in Zenodo upon manuscript acceptance (now provided as supplementary material for peer review).

## Declaration of AI use

Generative AI tools, specifically Claude Opus 5.5, were used to assist in the preparation of the code underpinning the figures and analysis, and the grammar and clarity of specific sections of the text. All scientific content, idealization of the concepts, interpretations of results and conclusions are my own.

## Authors’ contributions

J.M.: conceptualization, formal analysis, methodology, software, visualization, writing—original draft, writing—review and editing.

## Acknowledgements

I thank Prof. Kwang P. Lee for kindly sharing the empirical data underlying the applications of the ING framework presented here.

