## Supplementary Material for "Inverse Nutritional Geometry: inferring latent regulatory processes from nutritional arrays"

### Electronic supplementary material for “**Inverse Nutritional Geometry: inferring latent regulatory processes from nutritional arrays**”


Juliano Morimoto


#### Appendix S0: Extended methods

This appendix gives the details of the methods summarised in the main text. Equation numbers without a prefix refer to the main text.

##### A.1 Forward and inverse analyses in the GFN

The GFN analyses are usually forward: given an intake target and a set of nutritional rails, what rule of compromise emerges from the collection of intakes across imbalanced diets? This approach has been fruitful in deepening our understanding of biological differences in the rules of compromise between evolutionary related but ecologically diverse species as well as the broader responses to nutritional imbalances across species and traits (e.g., Archer et al., 2025; Arganda et al., 2017; Behmer, 2009; Cheng et al., 2008; Jensen et al., 2015; Lee et al., 2002, 2003, 2006; McCracken et al., 2026; Morimoto, 2025; Rapkin et al., 2017, 2018; Raubenheimer and Simpson, 2003; Senior et al., 2016a,b, and references therein). Here, the motivation for our model is to ask the converse question: given the nutrient array and its geometry and the intake target, which latent regulatory process could have generated them? We refer to this inverse approach as the Inverse Nutritional Geometry (ING).

##### A.2 Evolutes of nutritional arrays

The evolute $E(s)$ of a planar curve is the locus of its centres of curvature,

$$E(s) = \boldsymbol{\gamma}(s) + \kappa(s)^{-1}\mathbf{N}(s) \tag{A1}$$

where $\boldsymbol{\gamma}$ is the curve (in our case, the curve connecting intakes across rails), $\kappa$ is the curvature of this curve and $\mathbf{N}$ is the unit normal. Figure S14 shows the construction step by step: the array (Fig. S14a), the conic through the origin fitted to it (Fig. S14b), its tangents and normals (Fig. S14c), and the centres of curvature (Fig. S14d). For the circle produced by isotropic regulation, every normal passes through the centre, and the evolute collapses to the single point $\boldsymbol{\mu}/2$ (Fig. S14e). Anisotropic regulation displaces the centres of curvature along an extended, four-cusped locus (the evolute of the ellipse), although the target itself is unchanged (e.g., Fig. 1e or Fig. S14f). With asymmetry, each excess–deficit branch of the rule of compromise is an arc of a different ellipse. All of these ellipses pass through the origin and the target and share the centre $\boldsymbol{\mu}/2$, so the evolute is a set of arcs of their four-cusped evolutes (Fig. S14f). The evolute also shows when an array cannot locate the target. A straight array has zero curvature, so its centres of curvature lie at infinity and the array carries no information on where along it the target lies. This is the limit of a nearly singular regulatory metric ($\omega \to 1$), in which a single weighted sum of the nutrients is regulated and deviations along the array cost nothing. We return to this limit in the applications of the ING to the caterpillar data (main text §3.7).

Evolutes can in principle be estimated without a model, by smoothing the observed intakes across rails and differentiating twice. However, with few rails, which is common in GFN studies, such estimates are dominated by the choice of smoothing (Appendix S1). Heavier smoothing reduced this variance only by flattening the true curvature. Because Eq. 4 specifies the conic analytically, we computed evolutes from fitted ellipses throughout (main text Fig. 1; Fig. S14). Evolutes were used only to read and display the geometry of the fitted models: the intake target and the regulatory metric were estimated by maximum likelihood from the forward model (main text §3.4), not from the curvature of the observed array. The location of the target therefore depends on the assumed form of the regulatory loss and not on the smoothing. We assessed non-linear extensions of the regulatory loss and through simulations to ensure that our choice of regulatory loss and the consequences of this choice for the estimated latent target were robust (§A.8 and §A.10).

#### A.3 Data

We analysed the experiment of Lee et al. (2008), in which 1,008 mated female *D. melanogaster* (Canton-S) were confined individually to one of 28 liquid diets presented in 5-$\mu$L glass microcapillaries. Diets combined seven yeast:sucrose ratios (0:1, 1:7, 1:3.4, 1:1.6, 1:0.7, 1:0.2 and 1:0) with four total yeast-plus-sucrose concentrations (45, 90, 180 and 360 $\mathrm{g\,L^{-1}}$). Using the reported composition of the autolysed yeast (45% protein, 24% carbohydrate, 21% indigestible fibre, 8% water, 2% other), these ratios correspond to protein:carbohydrate (P:C) rails of 0:1, 1:16, 1:8, 1:4, 1:2, 1:1 and 1.9:1 (Lee et al., 2008). The dataset contains, for each fly, mean daily protein and carbohydrate intake over the first 6 days ($\mathrm{\mu g\,day^{-1}}$), together with lifespan, lifetime egg production and daily egg production. Multiplying intakes by six reproduces the 6-day totals plotted by Lee et al. (2008). After excluding flies with missing intake, 973 flies remained (32–36 per treatment), all of them with complete trait records. We used the realised P:C ratio of each diet, computed from the recorded intakes, to define its rail. On a fixed-composition diet, protein and carbohydrate intakes are both determined by the amount of food eaten, so each fly contributes one constrained observation. We therefore modelled total nutrient intake $t = P + C$ along the known rail, rather than treating $P$ and $C$ as two responses as advocated in (Lynch et al., 2025).

In the *Heliothis* file, the 12 choice larvae carried labels that increment the carbohydrate content of the second food (14:28 to 14:39), a spreadsheet autofill of a single treatment; we treated them as one treatment.

#### A.4 Parameterisation of the regulatory metric

The regulatory metric in these coordinates was parameterised as

$$Q_z = \frac{1}{2}\begin{pmatrix} 1+u & v \\ v & 1-u \end{pmatrix}, \qquad (u, v) = \frac{\tanh r}{r}\,(a, b), \quad r = \sqrt{a^2 + b^2}, \tag{A2}$$

In this setting, $u$ is the difference between the weights of proportional protein and carbohydrate deviations ($q_{PP} - q_{CC}$), and $v = 2q_{PC}$ is their interaction, which rotates the principal axes away from the nutrient axes; $(u, v)$ lies in the unit disc, with $\rho = \sqrt{u^2 + v^2}$ setting the strength of anisotropy and $\phi = \frac{1}{2}\,\mathrm{atan2}(v, u)$ the orientation of the principal axis. Equation A2 had unconstrained $(a, b) \in \mathbb{R}^2$. This guarantees $\mathrm{tr}(Q_z) = 1$ and positive definiteness for any parameter values. It also makes isotropy a single interior point, $a = b = 0$, so the isotropic model is nested within the anisotropic one by setting two parameters to zero. Had we instead parameterised $Q_z$ by its eigenvalues and principal angle, isotropy would leave the angle undefined, since every orientation of a circle is equivalent, and estimation near isotropy would be unstable. The eigenvalues of $Q_z$ are $(1 \pm \rho)/2$ with $\rho = \sqrt{u^2 + v^2}$. We report the anisotropy $\omega = (1 + \rho)/2$, which equals 0.5 under isotropy, and the angle $\phi$ of the principal (most strongly regulated) axis, measured from the proportional protein axis. In raw nutrient units the metric is $Q_x = D_\mu^{-1} Q_z D_\mu^{-1}$ with $D_\mu = \mathrm{diag}(\mu_P, \mu_C)$.

#### A.5 Acquisition costs

Because the regulatory loss is dimensionless, $\lambda_1$ and $\lambda_2$ are expressed in loss units per $\mathrm{µL\,day^{-1}}$ and per $(\mathrm{µL\,day^{-1}})^2$. We allowed $\lambda_1$ either sign, since food can carry incentives (e.g. palatability) as well as costs, and constrained $\lambda_2 > 0$ by estimating it on the log scale, so that the cost is convex in volume. When $\lambda_1 < 0$, the cost can be written as $\lambda_2(V - V^*)^2$ up to a constant, with $V^* = -\lambda_1/(2\lambda_2)$. The animal then behaves as if it regulated the volume ingested around a preferred value, as expected, for instance, if liquid food also meets a water requirement. This form nests no cost, linear cost, quadratic cost and their combination, and keeps the forward problem piecewise quadratic. We did not fit a free power-law exponent, which four concentrations and seven rails could not identify reliably. Finally, because the observed volumes stopped increasing below 180 $\mathrm{g\,L^{-1}}$ in this dataset (approximately 1.6–1.9 $\mathrm{µL\,day^{-1}}$ at 45 and 90 $\mathrm{g\,L^{-1}}$), we allowed an intake capacity, $V \leq V_{\max}$, estimated on the logarithmic scale. Capacity bounds the rail rather than adding a cost, so it keeps the forward problem exact.

#### A.6 Exact solution on a single diet

**Symmetric regulation.** Without asymmetry ($\eta_P = \eta_C = 0$) the regulatory loss is the quadratic loss of Eq. 2, with metric $Q_x = D_\mu^{-1} Q_z D_\mu^{-1}$ in raw nutrient units, and Eq. 8 is the minimum of a parabola:

$$t_i^* = \max\left\{0,\ \frac{\mathbf{c}_i^\top Q_x \boldsymbol{\mu} - \lambda_1 v_i/2}{\mathbf{c}_i^\top Q_x \mathbf{c}_i + \lambda_2 v_i^2}\right\}. \tag{A3}$$

With a capacity, $t_i^*$ is the smaller of this value and $V_{\max}/v_i$. Without acquisition costs ($\lambda_1 = \lambda_2 = 0$), this is the projection of the target onto the rail in the regulatory metric (Eq. 3). The two costs modify that projection in distinct ways. A linear cost subtracts a term proportional to $v_i$ from the numerator, so it shortens intake most on dilute diets. A quadratic cost adds a term proportional to $v_i^2$ to the denominator, so it scales intake down increasingly as dilution rises. Because $v_i$ is linear in $\mathbf{c}_i$, the optima of Eq. A3 at a given concentration lie exactly on the effective conic of Eq. 5. This is the link between the fitted model and the geometric results (main text Fig. 1f; Fig. S1).

**Asymmetric regulation.** With asymmetry, the loss changes form wherever a nutrient crosses its target along the rail, at $t_P = \mu_P/c_{Pi}$ for protein and $t_C = \mu_C/c_{Ci}$ for carbohydrate. Because both nutrients increase together along a rail, these two breakpoints divide it into at most three intervals. Writing $t_1 < t_2$ for the two breakpoints in increasing order, both nutrients are in deficit for $0 \leq t < t_1$; the nutrient that reaches its target first is in excess and the other still in deficit for $t_1 < t < t_2$ (on a carbohydrate-rich rail, for example, carbohydrate is in excess and protein in deficit); and both nutrients are in excess for $t > t_2$. A rail lacking one nutrient (e.g. P:C 0:1) has a single breakpoint and therefore only two intervals. A nutrient is exactly at its target only at a breakpoint, that is, at the end of an interval. On each interval the objective to be minimised is therefore again a parabola in $t$: the symmetric problem with the excess weights $e^{\eta_j}$ applied to the nutrients in excess. Its minimum over the interval is either its stationary point or the nearer end of the interval, so solutions in which one nutrient is held exactly at its target (corner solutions) are always among the candidates. A capacity simply truncates the last interval at $t = V_{\max}/v_i$. Because the objective is continuous along the rail and increases without bound with $t$, the global optimum is the lowest of these at most three candidates. The forward model is thus solved exactly and in closed form for every diet, without iterative optimisation or starting values. The interval coefficients are given in Appendix S2.

Asymmetry can change the rule of compromise in two qualitative ways that are absent under symmetric regulation. At a breakpoint, the slope of the objective along the rail jumps by an amount proportional to $(e^{\eta_j} - 1)\, q_{PC}$, where $j$ is the nutrient crossing its target and $q_{PC}$ is the off-diagonal element of $Q_z$ (Appendix S2, Eq. S3). The jump is non-zero only if the crossing nutrient is regulated asymmetrically *and* the two nutrients interact. Its direction determines the outcome.

- *Upward jump: corner solution.* The optimum can sit exactly at the breakpoint for a range of diets. The animal then holds one nutrient precisely at its target while the other remains in excess or deficit (main text Fig. 1b).

- *Downward jump: abrupt switch.* The objective has two local minima, one on each side of the breakpoint. As diet composition changes, the optimum can switch between them, producing a discontinuity in the rule of compromise (main text Fig. 1c).

- *No jump (symmetric regulation or $q_{PC} = 0$).* The objective is convex along every rail. The optimum is unique and varies smoothly with diet, and asymmetry alters only the curvature of the rule of compromise (main text Fig. 1a).

Because capacity and asymmetry change the objective abruptly, the predicted rule of compromise of a representative individual has corners where the capacity starts to bind or a nutrient reaches its target. In a population whose individuals differ in capacity or target, these corners can be smoothed in the mean array; they mark where the rule of compromise changes regime rather than predicting a discontinuity in mean intake. The conic and evolute results apply within each smooth segment. Because a switch makes the predicted intake, and hence the likelihood, discontinuous in the parameters, models were fitted with a derivative-free method from many starting values (main text §3.4).

#### A.7 Fitting, cross-validation and bootstrap

Parameters were estimated by maximum likelihood from 80 dispersed starting values per model, with $\mu_P$, $\mu_C$, $\lambda_2$, $V_{\max}$ and $\tau$ estimated on the log scale. Models with a capacity were also started from the estimates of the same model without it, with $V_{\max}$ at 1.5, 1.9, 2.5 and 4 $\mathrm{µL\,day^{-1}}$. Because the likelihood can be discontinuous where the optimum switches branch, each start was optimised first with a derivative-free simplex method (Nelder and Mead, 1965). The result was then refined with a quasi-Newton method (BFGS), and the refinement was kept only if it improved the likelihood. Models were compared by AICc, with sample size equal to the 28 treatments and $\tau$ counted as a parameter (Burnham and Anderson, 2002). Because flexible models can reproduce an array without capturing the process that generated it, we gave equal weight to out-of-sample prediction. Leave-one-rail-out cross-validation predicted all four concentrations of an omitted rail from the remaining six, testing generalisation to new nutrient ratios; leave-one-concentration-out cross-validation predicted all seven rails of an omitted concentration from the other three, testing whether the inferred acquisition costs generalise across environments. Each refit used 20 starting values: the full-data estimate, perturbations of it and random values. Prediction error is reported as the root-mean-square error of treatment-mean log intake converted to a percentage, $100\,(e^{\mathrm{RMSE}}-1)$. Uncertainty was quantified by parametric bootstrap (200 replicates per model; Efron and Tibshirani, 1993). Each replicate simulated individual log intakes from Eq. 9 at the fitted parameters, with the observed sample sizes and within-treatment standard deviations and refitted the model from 12 starting values chosen in the same way. We report percentile intervals. For the best model, each bootstrap refit was also used to predict the rule of compromise on a dense set of rails and the choice-experiment intakes (with the appetite scale re-estimated for each refit), giving pointwise 95% intervals around the predictions. These intervals reflect parameter uncertainty within the model, not uncertainty about model structure. Because $\phi$ is an axis angle, it was mapped to $(-90^\circ, 90^\circ]$ before summarising.

#### A.8 Non-linear extensions

We also tested two non-linear extensions of the regulatory and acquisition components (Table S2). First, deviations from the target were measured on a Box–Cox scale (Box and Cox, 1964), $z_j = \left[(x_j/\mu_j)^\beta - 1\right]/\beta$, which recovers the proportional deviations of Eq. 6 when $\beta = 1$ and the log scale as $\beta \to 0$. For $\beta < 1$, deficits become increasingly costly as intake approaches zero, whereas the cost of excesses saturates. Second, because sucrose is sweet whereas the other carbohydrates in yeast are not, we allowed food to carry a palatability reward that depends on its sucrose concentration $S$ ($\mathrm{g\,L^{-1}}$) only,

$$A(V) = \lambda_1 V + \lambda_2 V^2 - \gamma \left(\frac{S}{180}\right)^k V. \tag{A4}$$

With $k = 1$ the reward is proportional to the mass of sucrose eaten, which on a single food is equivalent to moving the target. With $k \neq 1$, concentrated sucrose is more ($k > 1$) or less ($k < 1$) rewarding per microgram than dilute sucrose. Both extensions were estimated from the no-choice array alone, so that the choice experiment remained an out-of-sample test, and were added to the best model and to two simpler architectures. Because neither keeps the rail problem piecewise quadratic, the forward problem was solved on a dense grid of $t$ (600 points, plus the breakpoints) followed by golden-section refinement. This solver agreed with the exact solver to a relative difference below $10^{-7}$ when $\beta = 1$ and $\gamma = 0$, and with brute-force minimisation elsewhere. We present these as supplementary material.

#### A.9 Profile likelihood of the target

A good fit does not guarantee that the latent target is correctly identified. For three representative architectures (isotropic with linear cost; anisotropic with quadratic cost; and the best model based on AICc, we profiled the likelihood over the target ratio $\mu_C/\mu_P$ on a grid from 1 to 6. At each grid value the total target magnitude and all other parameters were re-estimated from 25 starts. Profiles were computed for the no-choice data alone and for the joint no-choice and choice likelihood described in §A.11. They test whether the data are compatible with the self-selected ratio reported by Lee et al. (2008).

#### A.10 Simulation study

We evaluated recovery and model discrimination by simulating the Lee design exactly: 28 treatments, observed sample sizes and within-treatment standard deviations, and among-treatment variation $\tau$ as estimated. Generating parameters were the estimates from the empirical fits. Seven scenarios were simulated, with 100 data sets each:

- S1, isotropic regulation;
- S2, anisotropic regulation;
- S3, isotropic regulation with weak protein asymmetry (excess:deficit weight 0.37);
- S4, the best model based on the AICc;
- S5, as S2 but with each fly drawing its own target (log-normal, coefficient of variation 25%, correlation 0.5 between nutrients), a misspecification of the common-target model;
- S6, as S2 but with only four rails (1:16, 1:4, 1:1 and 1.9:1);
- S7, as S2 with within- and among-treatment noise doubled.

All scenarios included a quadratic volume cost. In addition, six candidate models were fitted to each data set:

- isotropic or anisotropic regulation with quadratic cost;
- the same two with asymmetry in both nutrients;
- isotropic regulation with linear cost;
- the identified best model.

Each was fitted from 8 starts. We recorded the model selected by AICc and, for the generating model, the estimated target ratio, anisotropy, principal axis, excess–deficit weights and $\lambda_2$.

These scenarios test recovery when the regulatory loss is quadratic, as the fitted models assume. To test structural misspecification, we also simulated data on the same design from six regulatory losses (100 data sets each), all with the target, metric, excess–deficit weights, volume cost, capacity and noise of the best model. With $d$ the asymmetry-weighted proportional deviation and $q = d^\top Q_z d$, the losses were: quadratic ($R = q$, the reference); linear in distance ($R = q^{1/2}$, heavier tails); $R = q^{3/2}$ (lighter tails, flatter near the target); Huber (quadratic within $q^{1/2} \leq 0.5$, linear beyond); quadratic in Box–Cox deviations with $\beta = 0.5$, $2[(x_j/\mu_j)^{1/2} - 1]$, which makes deficits costlier and excesses cheaper (a loss quadratic in log-ratio deviations could not describe the array with the parameters of the best model; Appendix S5); and a LINEX loss, $\sum_j Q_{z,jj}\,[e^{2d_j} - 2d_j - 1]/2$, which is asymmetric with exponential tails. Each non-quadratic loss was multiplied by a constant, and the magnitude of its target (not its ratio) was rescaled, both chosen by least squares on the observed treatment means. Because these losses do not keep the rail problem piecewise quadratic, arrays were generated with a grid-and-refinement solver, which agreed with the exact solver to a relative difference of $3 \times 10^{-8}$ for the quadratic loss. We fitted the best model, Aniso+L2 and Iso+L1, all with a quadratic loss, from 8 starts, and recorded the estimated target ratio and the model selected by AICc (Appendix S5).

#### A.11 The choice experiment

The work by Lee et al. (2008) is uniquely suited for applying the ING because it also offered flies ($n = 25$ per treatment) a choice between two capillaries, a yeast solution and a sucrose solution, each at 45, 90 or 180 $\mathrm{g\,L^{-1}}$ (nine combinations). The individual records give the cumulative protein and carbohydrate intake of each fly from day 0 up to day 24 (as in Lee et al. (2008)), which we computed from the volumes of the two solutions with the same yeast composition used here ($P = 0.45\,V_Y F_Y$, $C = 0.24\,V_Y F_Y + V_S F_S$; the lowest C:P recorded, 0.533, is that of yeast alone). We used intake over days 0–6, the interval of the no-choice intakes and of Fig. 3 of Lee et al. (2008), for the 19–22 flies per treatment with a record on day 6 (two values flagged by the author as unreliable, both later than day 6, were excluded), and divided it by six to give $\mathrm{µg\,day^{-1}}$. These data reproduce the published result: C:P 3.1–4.0 (mean 3.5) when sucrose was at 180 $\mathrm{g\,L^{-1}}$, and protein-biased intake when sucrose was dilute. Each treatment was summarised by its mean protein and carbohydrate intake, with the sampling variance of their logarithms from the individual flies (delta method).

With yeast and sucrose volumes $V_Y, V_S \geq 0$, intake is $\mathbf{x} = V_Y F_Y (0.45,\, 0.24)^\top + V_S F_S (0,\, 1)^\top$. The ING objective (Eqs. 6–7) is piecewise quadratic in $(V_Y, V_S)$, with possible kinks where $x_P = \mu_P$ or $x_C = \mu_C$. Its global minimum therefore lies at one of a finite set of candidates:

- a stationary point of any of the four quadratic pieces;
- a one-dimensional stationary point along either axis ($V_Y = 0$ or $V_S = 0$) or along either kink line;
- an intersection of these lines.

With a capacity, the boundary of the capacity constraint and its crossings with these lines are added to the candidates, and candidates above capacity are discarded. We evaluated every candidate (after projection onto $V \geq 0$) and selected the minimum. Across 300 random parameter sets this was never worse than a 16-start numerical optimiser. Two kinds of volume cost were compared. In the shared form, $A = \lambda_1 (V_Y + V_S) + \lambda_2 (V_Y + V_S)^2$, which represents a limit on total intake such as gut capacity. In the food-specific form, the quadratic term is $\lambda_2 (V_Y^2 + V_S^2)$, which represents separate handling of each food. Capacity followed the same logic: a limit on total volume, $V_Y + V_S \leq V_{\max}$, with the shared cost, and a limit on each food, $V_Y, V_S \leq V_{\max}$, with the food-specific cost. Both are identical on a single food and so share the no-choice estimates.

The choice data were used in three ways.

1. *Out-of-sample prediction.* Parameters were estimated from the no-choice array only. Because the two experiments differed in overall consumption, we allowed a single appetite scale $\rho$, with choice-experiment target $\rho\boldsymbol{\mu}$. Proportional-coordinate regulation makes $Q_z$ and $\eta$ invariant to this rescaling. $\rho$ was estimated by least squares on log intakes, and we evaluated the predicted log(C:P) of the nine treatments against the observed values. Because $\rho$ uses the choice amounts, and rescaling the target also changes the predicted ratios when costs are present, we report two sets of predictions: prospective predictions with $\rho = 1$, which use no information from the choice experiment, and calibrated predictions with $\rho$ fitted. The choice between shared and food-specific costs is a structural assumption that the no-choice data cannot inform, so we report both.

2. *Joint fits.* The no-choice likelihood was combined with a normal likelihood for the 18 observed log treatment-mean intakes ($\log P$ and $\log C$), with common $(\boldsymbol{\mu}, Q_z, \eta, \lambda)$ and appetite scale

$\rho$. As for the no-choice array (Eq. 9), the variance of each log mean was the sum of an among-treatment variance $\sigma_c^2$ and its sampling variance from the individual flies. These were fitted from 40 starts, under both cost forms, for fifteen architectures, including the best model and the four models with a linear volume cost that predicted the choice ratios best out of sample (Table S19).

3. *A separate choice target.* We replaced $\rho\boldsymbol{\mu}$ with an unconstrained choice-experiment target, for three representative architectures (30 starts each), to ask whether a different target alone reconciles the experiments.

Because the choice experiment has only nine treatments and was not designed for ING, choice analyses are treated as external validation and are not given the weight of the no-choice analysis. We asked whether the mismatch between the two experiments (main text §4.5) could arise from the assumed yeast composition, by re-deriving observed and predicted choice intakes over a grid of yeast protein (10–60%) and carbohydrate (10–40%) contents, or from a palatability reward for the sucrose solution estimated from the choice data themselves (Table S3, Fig. S2). Finally, we used the later records to ask whether the self-selected ratio is defended over time. We repeated the out-of-sample prediction with intake over days 0–3, 0–9 and 0–12, and computed, for each treatment, the C:P of the mean intake in each 3-day interval up to day 24. A defended ratio predicts no trend within treatments and convergence among them. We estimated the mean within-treatment slope of log C:P on interval and the among-treatment standard deviation of log C:P in each interval, with 95% intervals from resampling flies within treatments ($B = 500$; Table S15, Fig. S12). Because flies died or stopped being recorded as the experiment went on (191 flies on day 3, 65 on day 24), later intervals describe a decreasing subset of flies.

#### A.12 Performance landscapes and fitness-based objectives

To relate regulation to performance, we analysed lifespan, lifetime egg production and egg-production rate as functions of protein and carbohydrate intake using `nutrigon` 0.1.0 (Morimoto, 2026), which implements the angular analysis of performance landscapes developed by Morimoto and Lihoreau (2019) and Morimoto et al. (2023). For each trait, `nutrigon_fit` fitted the full quadratic surface used by Lee et al. (2008) (terms $P$, $C$, $P^2$, $C^2$, $PC$; ordinary least squares) to the 973 individual flies. The design domain was the convex hull of individual intakes. The optimum was taken as the closed-form stationary point when it was a maximum lying inside the hull, otherwise it was the highest point of the Monte Carlo peak region, the top 5% of predicted values among points sampled uniformly in the hull (4,000 points $\times$ 10 draws). We report the optimum as an angle from the protein axis, $\theta = \mathrm{atan2}(C, P)$ (so P:C $= 1 : \tan\theta$), together with the angular span of the peak region (2.5–97.5% quantiles of point angles), the surface type (peak, saddle) from the Hessian eigenvalues, and the distance of the optimum to the hull boundary.

The location of each optimum was checked with log-link surfaces for the egg traits, surfaces fitted to treatment means and thin-plate splines, and its uncertainty with 95% confidence regions (del Castillo et al., 2022); these sensitivity analyses are described in Appendix S4.

Angular separations between trait optima were estimated with `nutrigon_compare` (paired bootstrap of flies, $B = 500$). Their reliability was assessed with `nutrigon_check` against validation grids simulated on the Lee design itself (its 28 design points, their replication and intake scatter) at the signal-to-noise ratio of each pair of surfaces (`nutrigon_build_grid`; 100 configurations, 20 simulated data sets each, $B = 50$). Estimated coverage of the nominal 95% intervals was 0.94–0.96 for all three comparisons (Table S4).

The ING target and the trait optima were compared by a joint stratified bootstrap ($B = 200$). Specifically, flies were resampled within treatments, and both the best ING model (8 starts from the full-data estimate) and the three `nutrigon` surfaces were refitted to each resample, giving intervals for the angle between the ING target and each trait optimum. We did not assume that the intake target should coincide with the optimum of any single trait. We also asked whether regulation mirrors the curvature of performance around the only interior maximum (log egg-production rate; Appendix S4).

Comparing the location of a target with that of a trait peak does not test whether a trait could have generated the observed rule of compromise. ING allowed us to explore the question: is feeding organised to maximise a fitness component?. To answer this, we fitted, for each trait $k$, a trait-driven model in which the regulatory loss of Eq. 1 is replaced by the negative fitted performance surface,

$$J_k(\mathbf{x}, V) = -\widetilde{W}_k(\mathbf{x}) + \lambda_1 V + \lambda_2 V^2, \tag{A5}$$

where $\widetilde{W}_k$ is the `nutrigon` quadratic surface in units of the trait‘s standard deviation. Only the relative weight of performance and volume cost matters, so no separate scaling coefficient is needed. Because $\widetilde{W}_k$ is quadratic, the optimum on each rail is again available exactly (within $0 < t \leq 2 \max_i \bar{t}_i$). $\lambda_1$, $\lambda_2$ and $\tau$ were estimated with the likelihood of Eq. 9, and $\lambda_2$ was profiled over $10^{-2}$–$10^{6}$ to show how fit changes as the trait, rather than the cost, dominates feeding. Trait-driven models were compared with AICc and leave-one-rail-out prediction. For egg-production rate we repeated the test using the log-scale (quasi-Poisson) surface, which has an interior maximum. We repeated it with thin-plate surfaces as a sensitivity analysis, evaluating $\widetilde{W}_k$ on a fine grid of $t$ along each rail.

Equation A5 gives the trait no help from nutrient-specific costs, so its poor fit could reflect a missing cost rather than a wrong objective. We therefore also fitted richer fitness-based objectives, $J = -\widetilde{W}_k(\mathbf{x}) + \lambda_1 V + \lambda_2 V^2 + a_P P + a_C C + b_P P^2 + b_C C^2$ ($b_j \geq 0$), with and without an intake capacity, and the same costs without the trait ($\widetilde{W}_k \equiv 0$). Such an objective is itself quadratic in $(P, C)$. With free $a_j$ and $b_j$, the trait contributes only its fixed interaction term, so these models are constrained versions of symmetric anisotropic ING. We compared them by AICc, by likelihood-ratio tests of the trait term, and by leave-one-rail-out and leave-one-concentration-out prediction with the performance surface refitted to the training flies in every fold. For each model we also computed the implied target, the minimiser of its nutrient part (Appendix S5).

#### A.13 Single-concentration designs

All foods had the same concentration, so any acquisition cost that depends on the amount of food eaten is a fixed function of $P + C$. Regulation and costs then combine into a single effective objective (Eq. 5), and the arrays identify only the apparent target and the effective metric, not the latent target or the costs. Because the two foods of the choice treatment had the same concentration as the no-choice foods, the same effective objective applies to the choice, which makes it an exact out-of-sample test: the predicted choice intake is the apparent target if this lies between the two foods’ rails, and the best point on the nearer rail otherwise.

With five diets per species, at most four structural parameters can be estimated, and a treatment-level random effect (Eq. 9) would leave no residual information. We therefore fitted the models to individual log intakes, $y_{ij} \sim N(\log t_i^*, \sigma^2)$, and tested lack of fit against a saturated model with one mean per diet (likelihood-ratio test). The models were isotropic regulation, with or without excess–deficit asymmetry in protein, carbohydrate or both; anisotropic regulation; and its limit $\omega \to 1$, in which a single weighted sum $a_P P + a_C C = k$ is regulated and the array is the straight line $\mathbf{a}^\top\mathbf{x} = k$ (two structural parameters). We summarise this linear rule by the relative weight of protein, $w = a_P/a_C$: with $w = 1$ the larvae eat to a fixed total of protein plus carbohydrate, and with $w > 1$ protein counts more heavily than carbohydrate, so that larvae on protein-rich foods stop eating at a lower total. Models were compared by AICc and by leave-one-rail-out prediction (refitting to four diets and predicting the mean intake on the fifth). To ask whether the arrays locate the target, we profiled the likelihood of the anisotropic model over the direction of the target, from P:C 5.7:1 to 1:5.7, re-estimating all other parameters at each value from 12 starts. Uncertainty was quantified by resampling larvae within treatments ($B = 500$). Choice intake was compared with the no-choice rule through its deviation from the line, $\mathbf{a}^\top\mathbf{x}/k - 1$ (zero when the choice intake lies on the no-choice line). Finally, to check that the result did not depend on the endpoint, we refitted the linear rule to the cumulative intakes recorded on each day.

#### A.14 Software and solver tests

Analyses used R 4.3.3 (R Core Team, 2024) with `nutrigon` 0.1.0 (Morimoto, 2026), `mgcv` (Wood, 2011, 2017), `OptimaRegion` 1.2 (del Castillo et al., 2023) and `parallel`, and the forward solvers (exact, and numerical for the non-linear extensions) written in C. A single script (`run_all.R`) reproduces all analyses, figures and tables. It also runs tests of the exact solvers against brute-force numerical minimisation, and includes the scripts that convert the raw choice and hybrid data supplied by K. P. Lee to the data files used. On a single diet, the solver agreed with brute-force minimisation to within $3 \times 10^{-6}$ in total intake, including strongly asymmetric, non-convex cases, and with a capacity it was never beaten by brute-force search, on single diets or in the choice arena. Under symmetric regulation its optima satisfied the effective conic of Eq. 5 to a relative residual below $10^{-15}$. Code and data are available as supplementary material.

### Supplementary figures

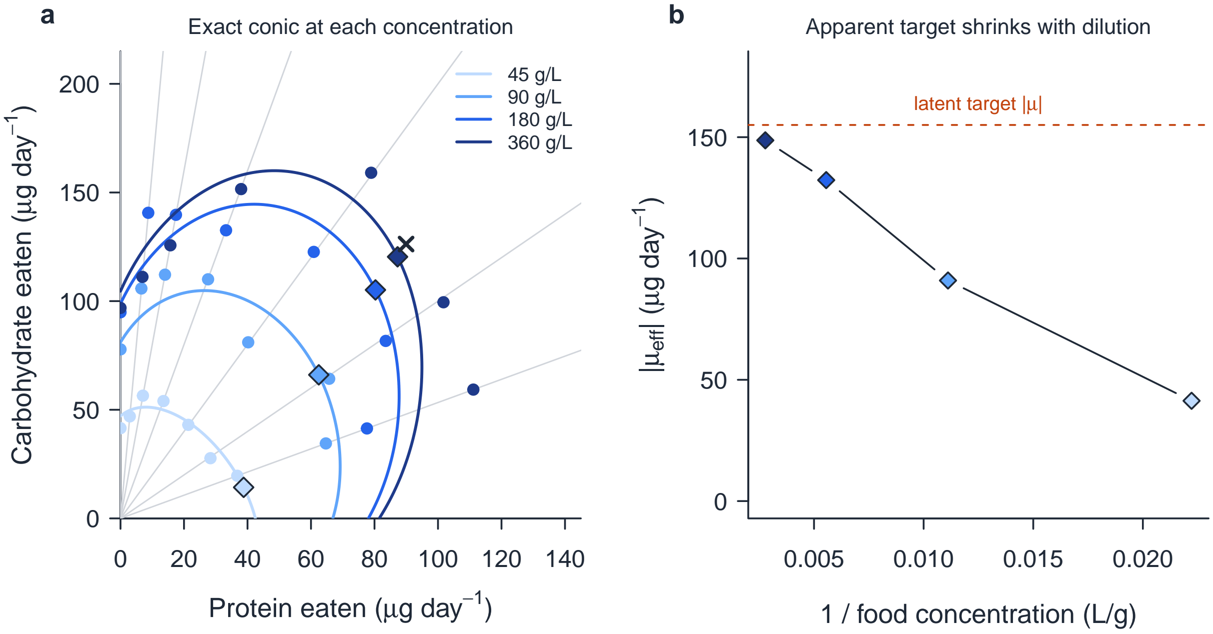


**Figure S1:** Acquisition costs deform the rule of compromise, illustrated with the symmetric anisotropic model without capacity (Aniso+L2), for which the effective conic of the main text (Eq. 5) is exact. (a) Rule of compromise at each food concentration and the apparent target (diamonds). (b) The magnitude of the apparent target decreases as food is diluted; dashed line: the latent target.

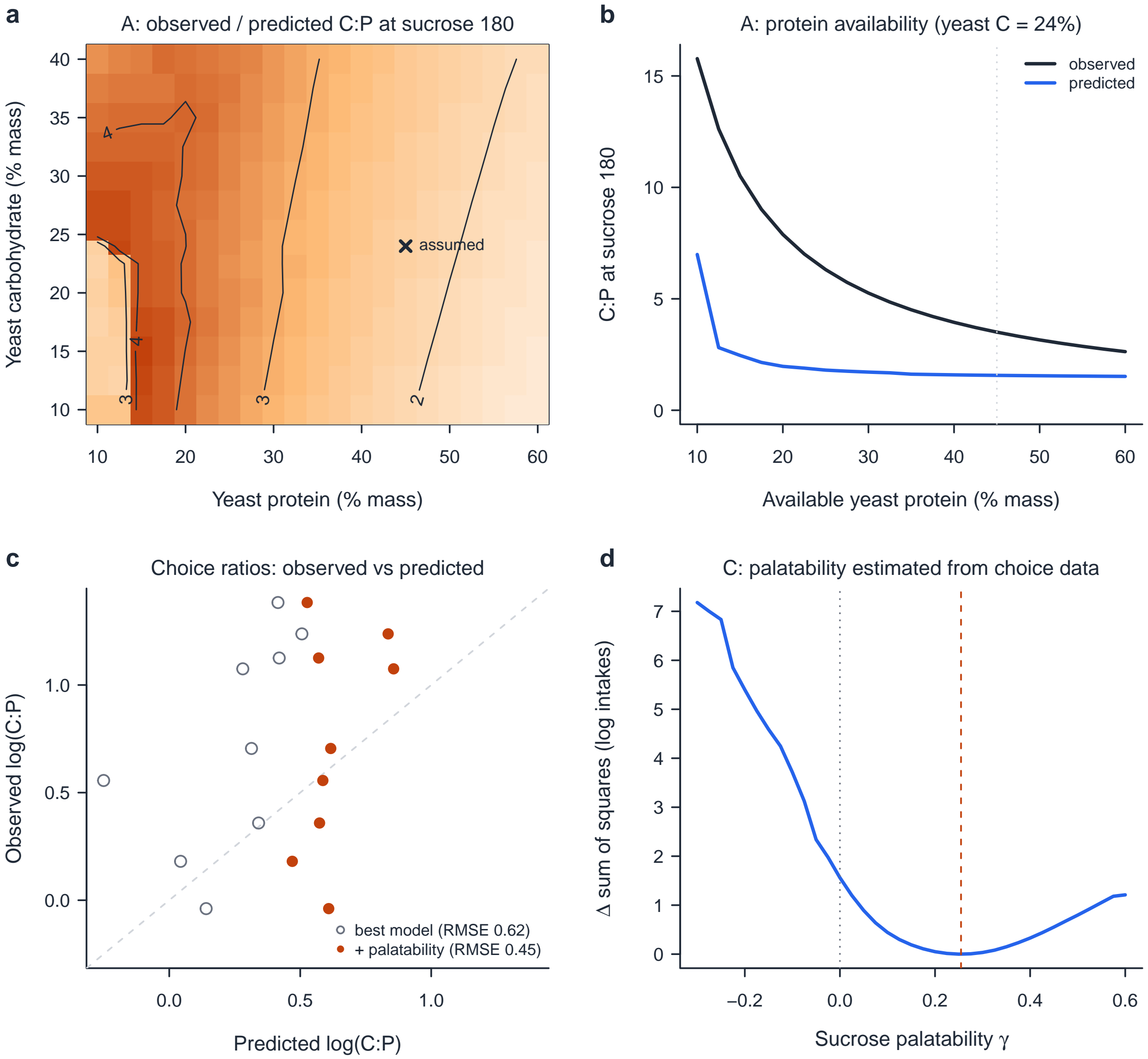


**Figure S2:** Sensitivity of the choice prediction of the best model. (a) Observed divided by predicted C:P at sucrose $180\,\mathrm{g\,L^{-1}}$ across assumed yeast protein and carbohydrate contents ($\times$: values used, 45% and 24%; 1 would close the gap). (b) Observed and predicted C:P at sucrose $180\,\mathrm{g\,L^{-1}}$ with yeast carbohydrate fixed at 24%, as available protein varies. (c) Observed against predicted log(C:P) for the best model, with and without a sucrose-palatability term estimated from the choice data. (d) Fit to the choice data as a function of the palatability term $\gamma$.

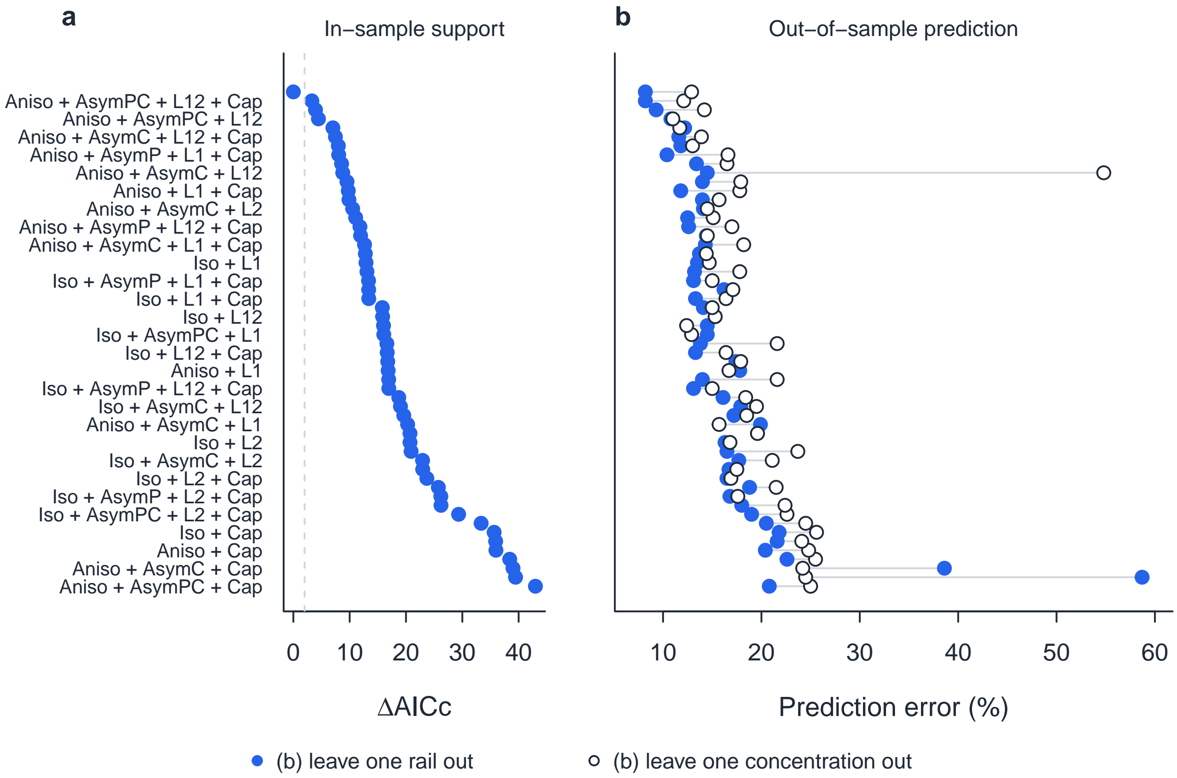


**Figure S3:** Comparison of the 64 ING models fitted to the no-choice array (models with acquisition costs or capacity shown). (a) In-sample support ($\Delta$AICc relative to the best model; dashed line: $\Delta\text{AICc} = 2$). (b) Out-of-sample prediction error of treatment-mean log intake in leave-one-rail-out (filled) and leave-one-concentration-out (open) cross-validation, as a percentage.

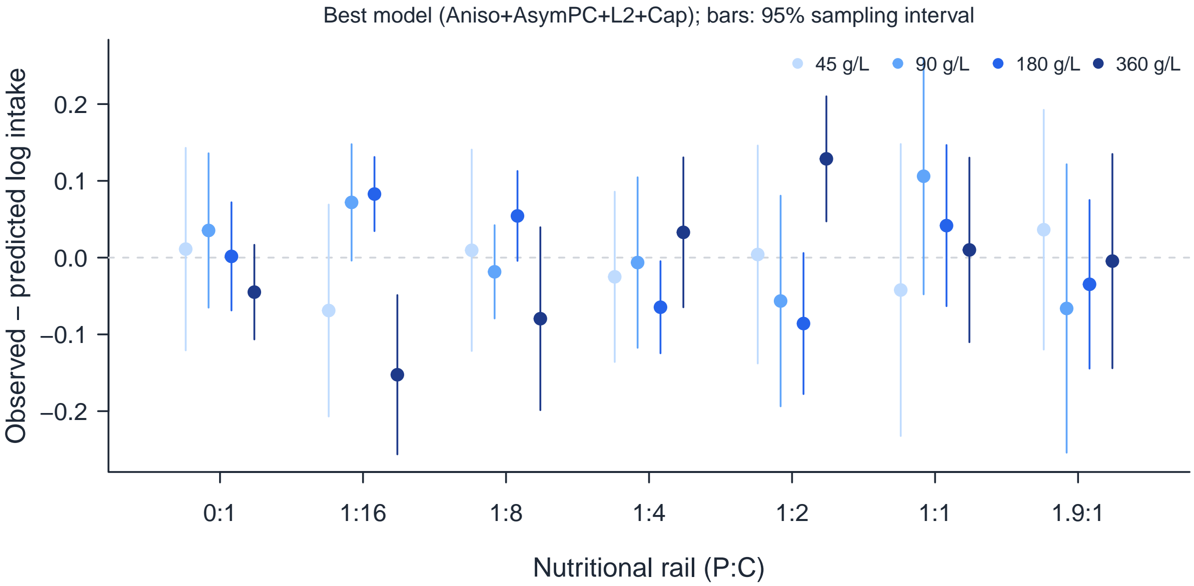


**Figure S4:** Residuals (observed minus predicted log intake) of the best model (Aniso+AsymPC+L2+Cap) for the 28 no-choice treatments, by rail and food concentration; bars: 95% sampling intervals of the treatment means.

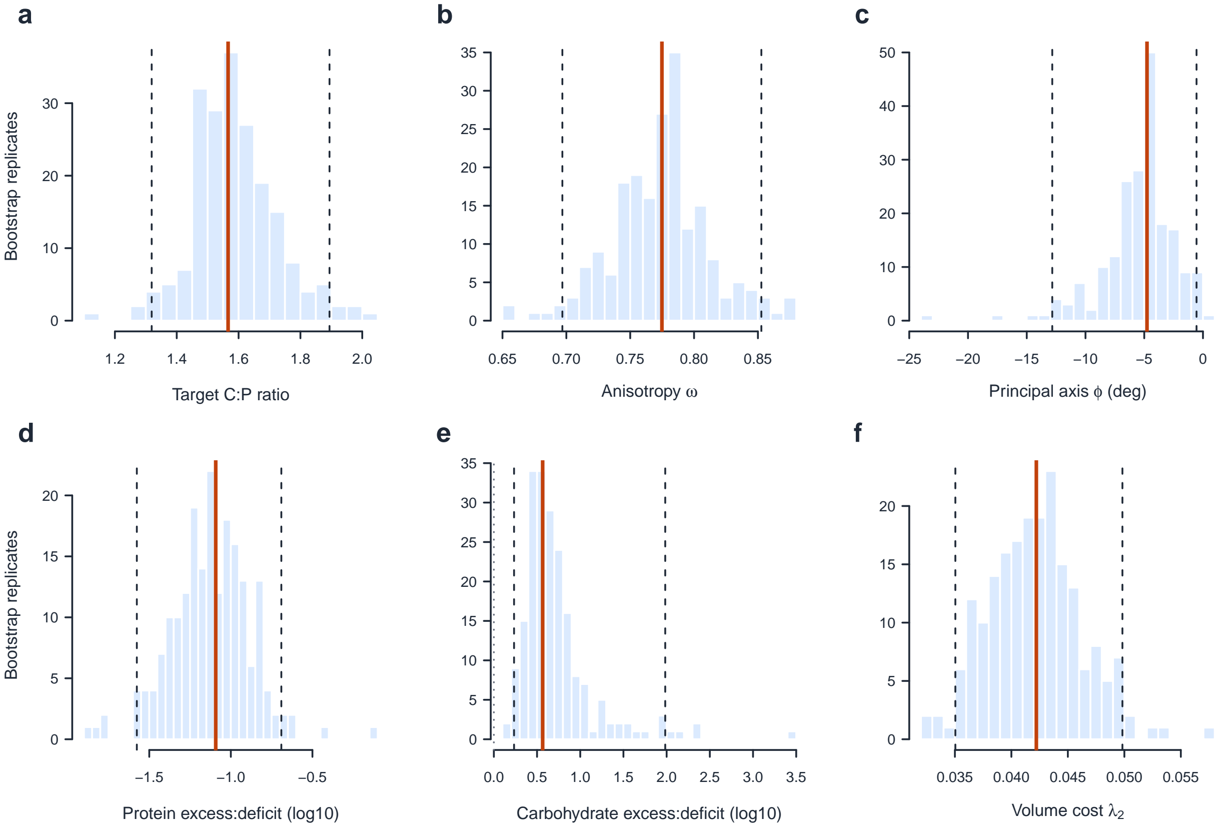


**Figure S5:** Parametric-bootstrap distributions of the parameters of the best model (200 replicates; Table 2).

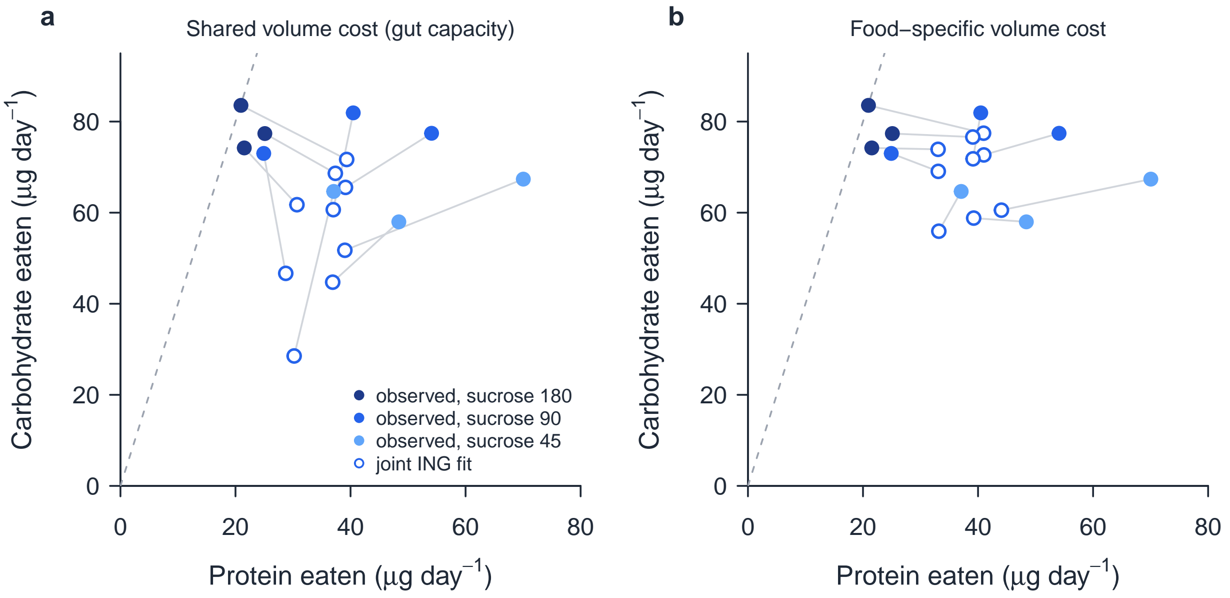



**Figure S6:** Joint fits of the best model to the no-choice and choice data: observed choice intakes (filled, by sucrose concentration) and the joint fit (open), with (a) a volume cost and capacity shared between the two foods (gut capacity) and (b) a food-specific volume cost and capacity per food. Dashed line: P:C 1:4.

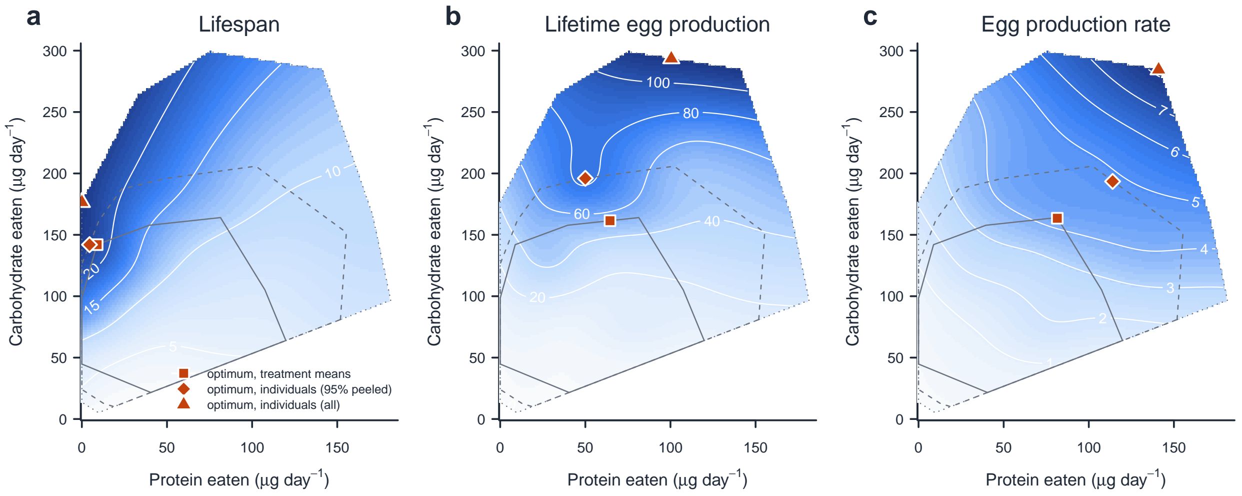



**Figure S7:** Sensitivity of the performance landscapes to surface type: thin-plate regression-spline surfaces (`mgcv`, $k = 40$, REML) for (a) lifespan, (b) lifetime egg production and (c) egg-production rate.

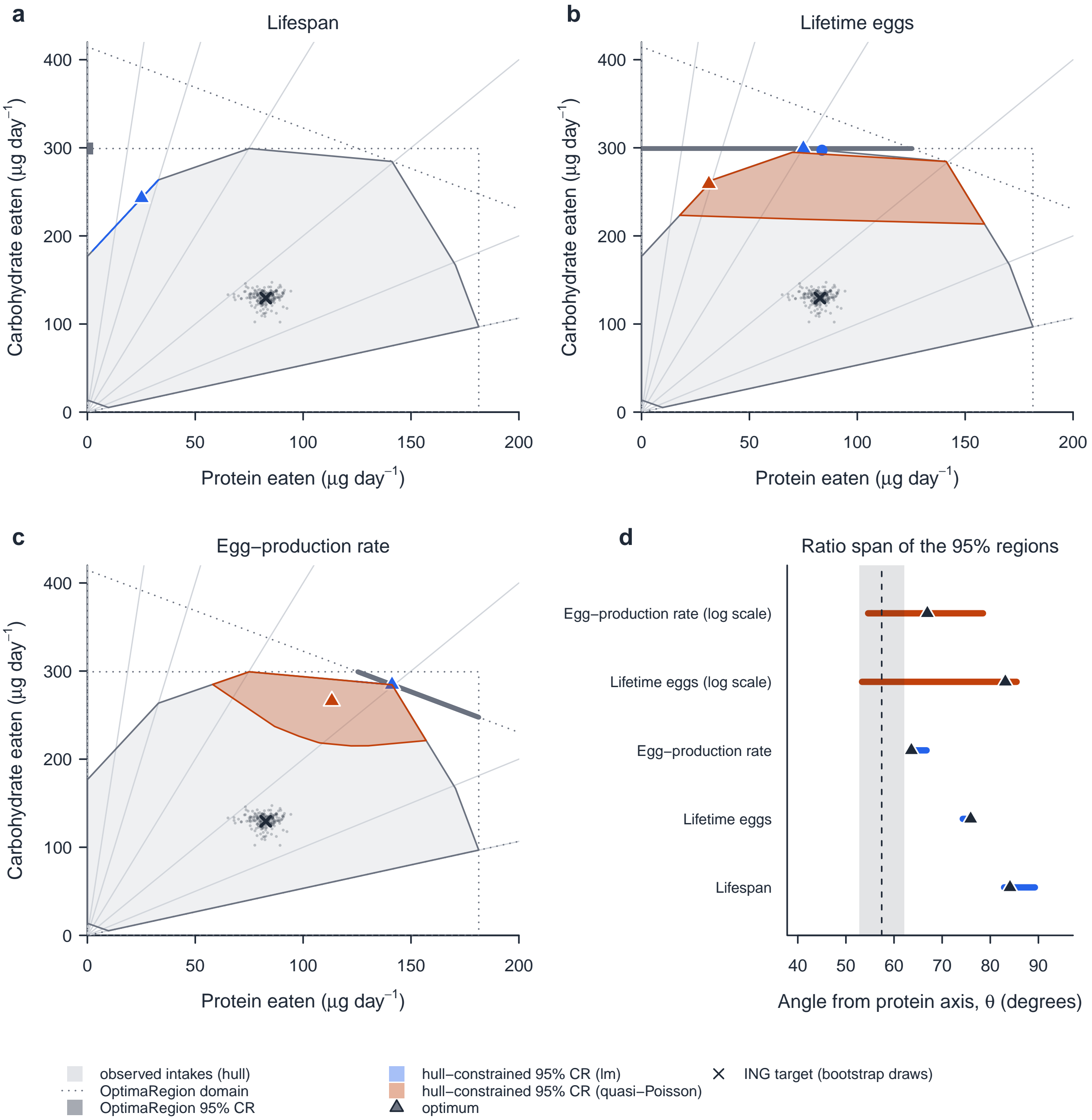



**Figure S8:** Confidence regions (95%) for the location of the trait optima. (a) Lifespan, (b) lifetime egg production and (c) egg-production rate. Light grey: observed intakes (convex hull of individual flies); dotted lines: the domain allowed by `OptimaRegion` (bounding box and origin-anchored triangle); dark grey: the `OptimaRegion` confidence region within that domain (often a segment or a point on its edge). Blue: confidence region constrained to the observed intakes, full quadratic surface; orange: the same for the quasi-Poisson surface; triangles: optima. $\times$ and grey points: ING target and its bootstrap draws. (d) Range of P:C ratios spanned by each hull-constrained confidence region (blue: quadratic; orange: quasi-Poisson; triangles: optima), with the ING target (dashed line) and its 95% bootstrap range (shaded).

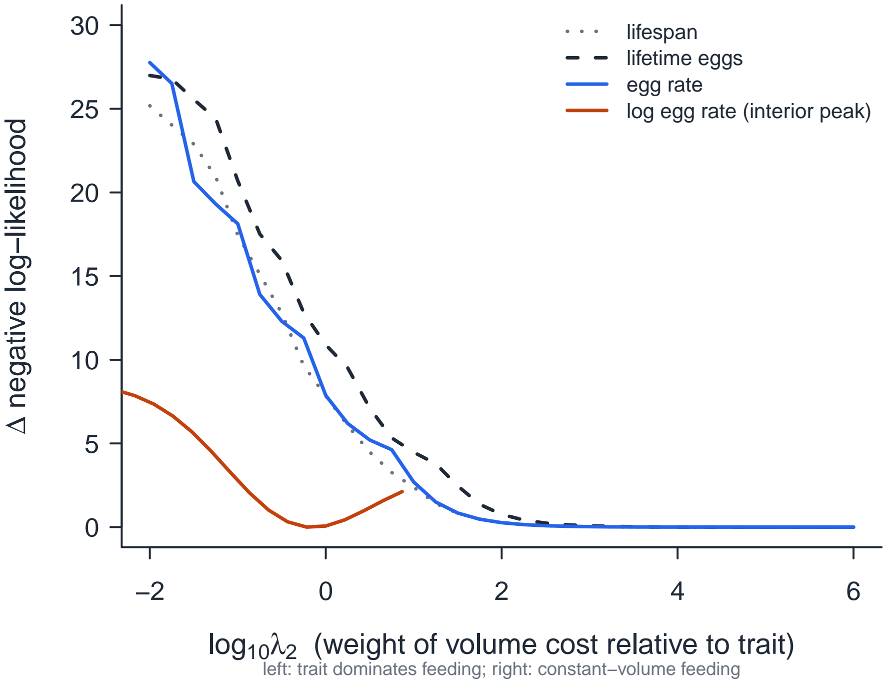


**Figure S9:** Trait-maximisation test. Models in which intake maximises a trait surface net of a quadratic volume cost, profiled over the weight of the cost ($\lambda_2$; left: the trait dominates feeding; right: constant-volume feeding). $\Delta$ negative log-likelihood is relative to the minimum of each curve. For lifespan, lifetime eggs and egg-production rate the fit only improves as the trait loses influence; only log egg-production rate, which has an interior peak, has an interior optimum. All trait-maximisation models fit far worse than ING (Table S11).

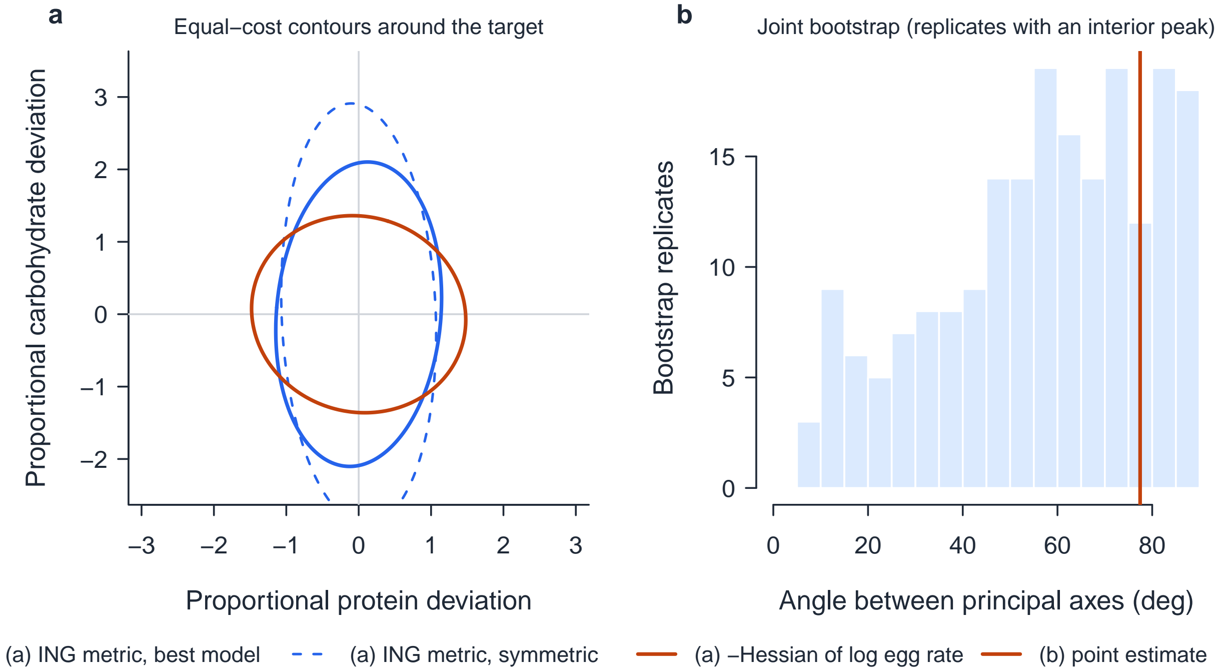



**Figure S10:** Curvature matching between regulation and performance. (a) Equal-cost contours, in proportional coordinates around the target, of the regulatory metric of the best model (solid) and of the symmetric model (dashed), and of the negative Hessian of log egg-production rate. (b) Angle between the principal axes of the best model's metric and of the egg-rate Hessian across joint bootstrap replicates with an interior peak; vertical line: point estimate.

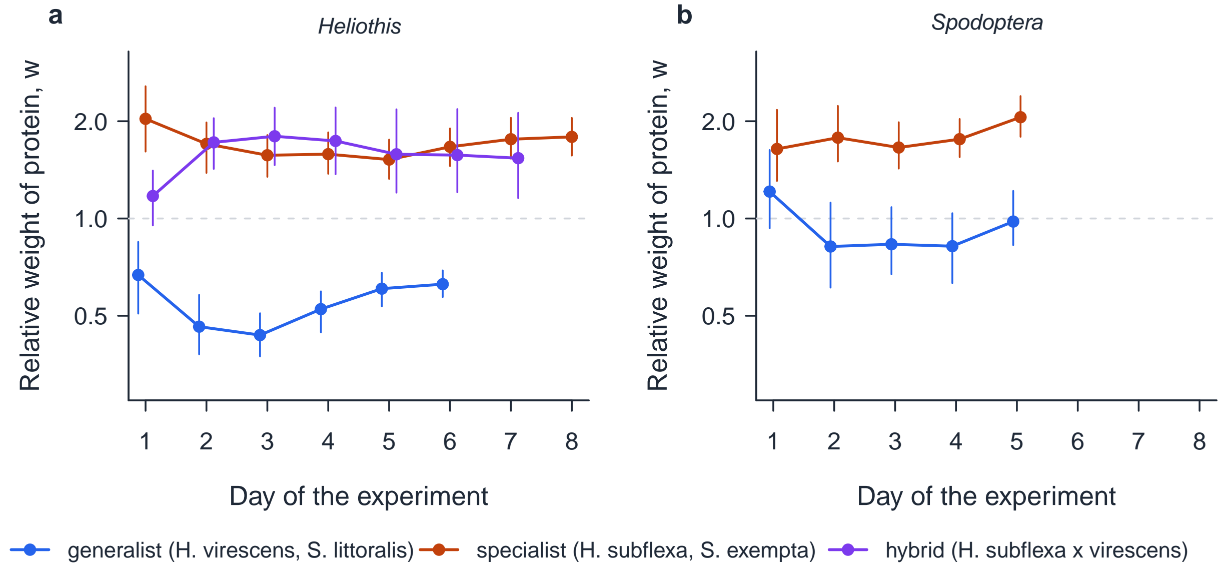



**Figure S11:** Relative weight of protein in the regulated sum, $w = a_P/a_C$, fitted to the cumulative intake recorded on each day of the caterpillar no-choice experiments, for (a) *Heliothis* and (b) *Spodoptera*. Bars: 95% bootstrap intervals (larvae resampled within foods, $B = 200$); purple: the *Heliothis* hybrid (Appendix S3); dashed line: $w = 1$ (a fixed total of protein plus carbohydrate). The difference between specialists and generalists is present from the first day.

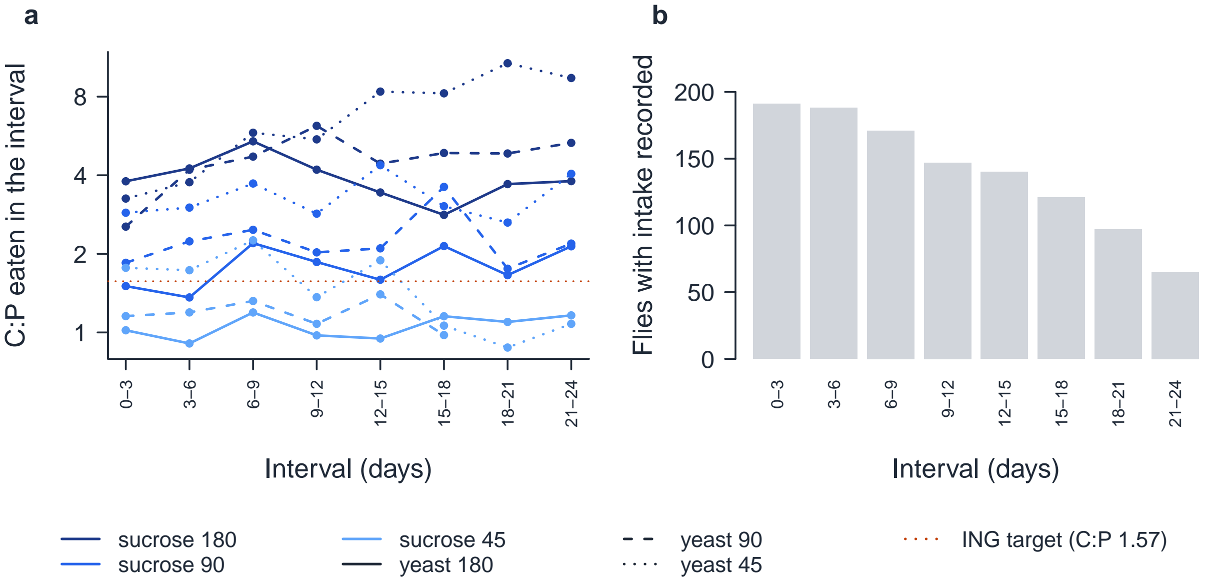



**Figure S12:** The choice experiment of Lee et al. (2008) over 24 days (individual flies; data supplied by K. P. Lee). (a) C:P eaten in each 3-day interval (ratio of the treatment-mean intakes in the interval), one line per food pair: colour, sucrose concentration; line type, yeast concentration ($\mathrm{g\,L^{-1}}$); dotted line: latent target of the best ING model. (b) Number of flies with intake recorded in each interval.

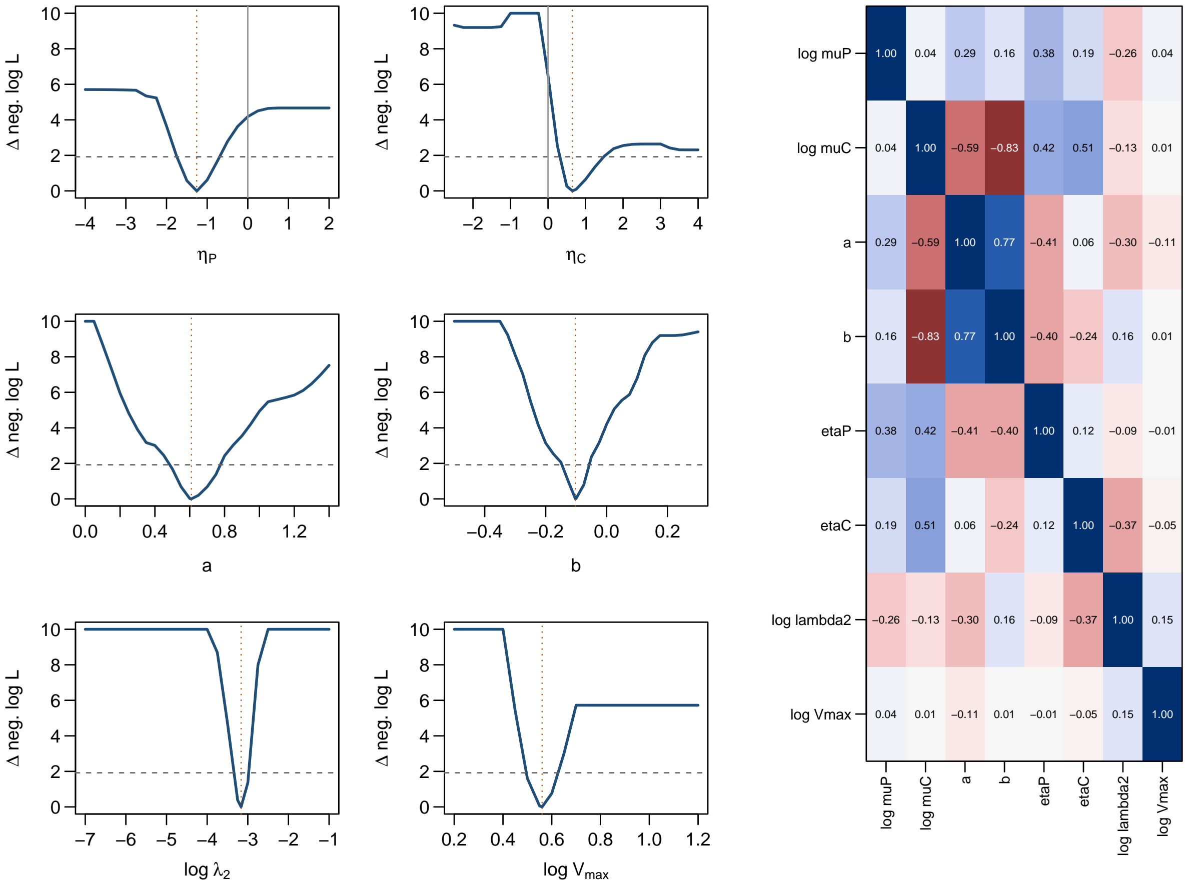



**Figure S13:** Identifiability of the components of the best model (Aniso+AsymPC+L2+Cap) on the no-choice array of Lee et al. (2008) (Appendix S5). Left: profile likelihoods (increase in the negative log likelihood, with all other parameters re-estimated, truncated at 10) for the excess:deficit parameters $\eta_P$ and $\eta_C$ (weights $e^{2\eta}$), the metric parameters $a$ and $b$, the quadratic volume cost $\lambda_2$ and the capacity $V_{\max}$. Dashed line: 1.92, the 95% cut-off; dotted line: estimate; grey line: symmetric penalties ($\eta = 0$). Right: Spearman correlations among 200 parametric-bootstrap estimates (fitting scale).

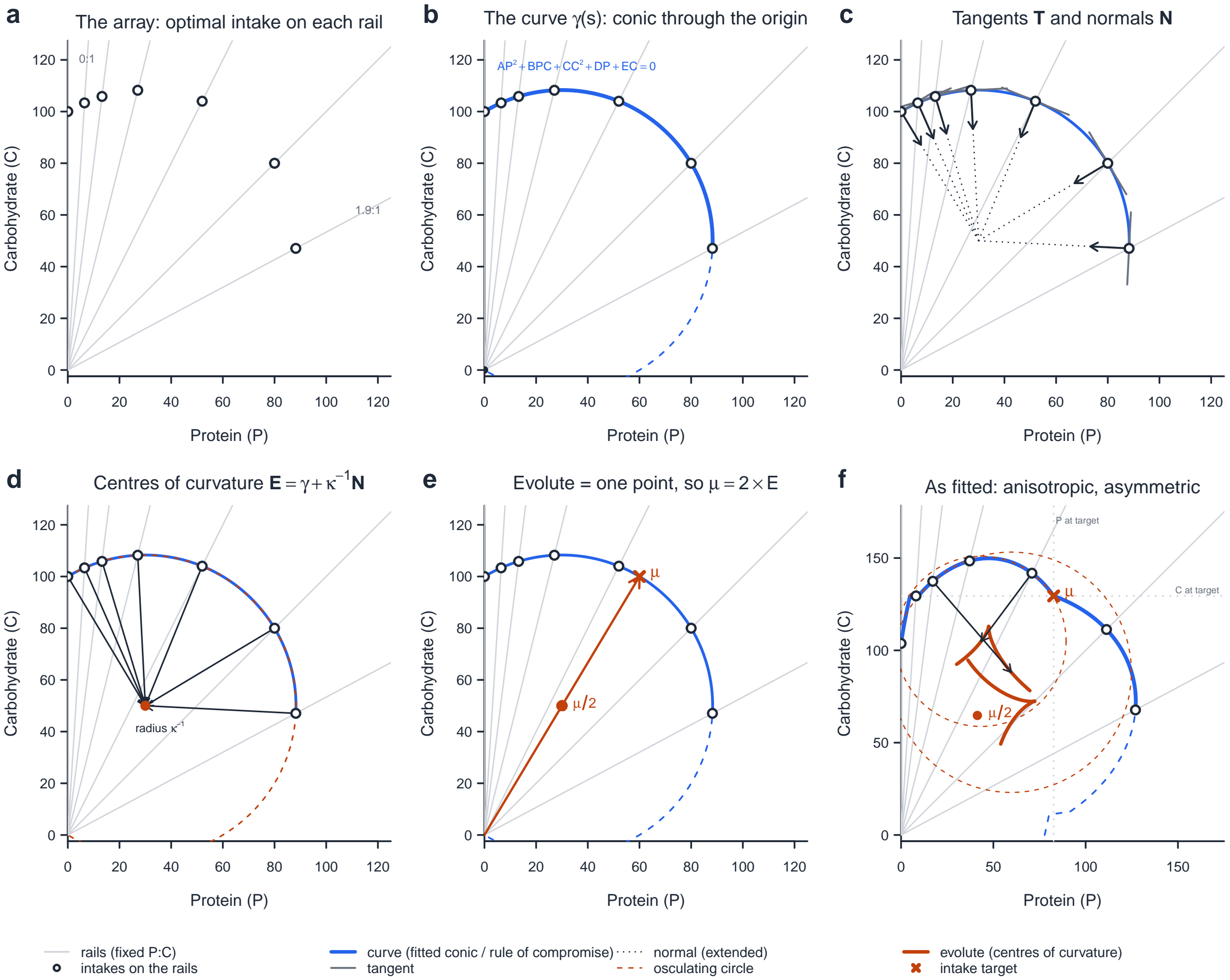


**Figure S14:** Construction of the evolute of a nutritional array. (a–e) Isotropic regulation ($Q = I$, target $\boldsymbol{\mu} = (60, 100)$) on the seven rails of Lee et al. (2008). (a) The array: the optimal intake on each rail. (b) The curve $\boldsymbol{\gamma}(s)$: the conic through the origin fitted to the array by least squares (solid over the rails, dashed beyond them). (c) Tangents $\mathbf{T}$ and unit normals $\mathbf{N}$ at each intake; the normals, extended, meet at one point. (d) Centres of curvature $\mathbf{E} = \boldsymbol{\gamma} + \kappa^{-1}\mathbf{N}$, reached by moving a distance equal to the radius of curvature $\kappa^{-1}$ along each normal, with two osculating circles (for a circle, these coincide with the curve). (e) The evolute, the locus of the centres of curvature over the whole curve, is the single point $\boldsymbol{\mu}/2$, so the target is twice the evolute. (f) Anisotropic, asymmetric regulation with the target, metric and excess:deficit weights of the best *Drosophila* model, without acquisition costs. The rule of compromise consists of arcs of ellipses that change where a nutrient crosses its target (dotted lines); all of them are centred at $\boldsymbol{\mu}/2$, and the evolute is a set of arcs of their four-cusped evolutes. Two osculating circles and their radii are shown.

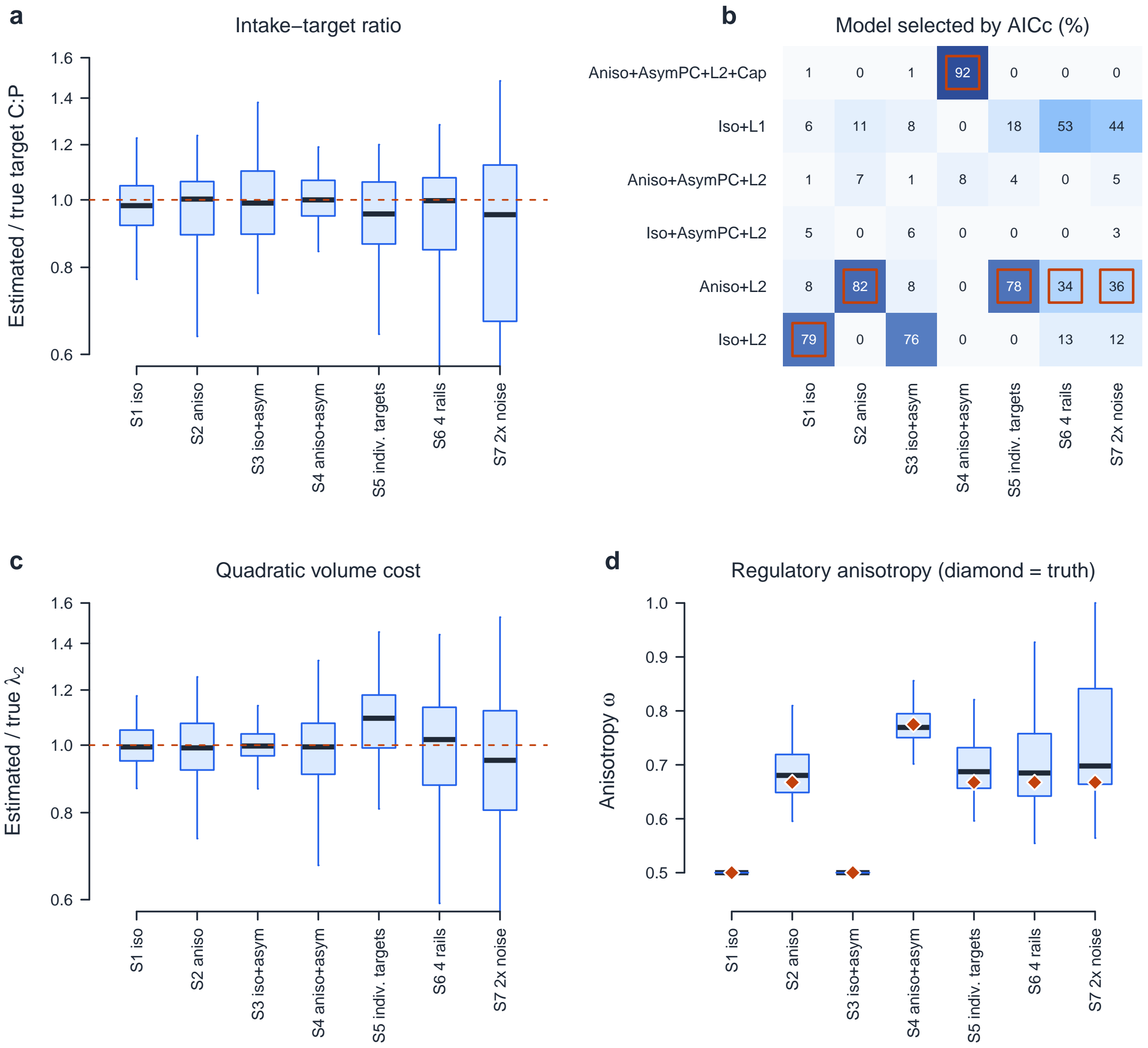


**Figure S15:** Simulation study on the design of Lee et al. (2008): recovery of the generating model and its parameters across seven scenarios (S1–S4: generating models, S4 being the best model; S5: individual variation in targets; S6: four rails; S7: doubled noise). (a) Estimated/true target C:P ratio. (b) Percentage of simulated data sets for which AICc selects each candidate model; boxes mark the generating model. (c) Estimated/true quadratic volume cost $\lambda_2$. (d) Estimated anisotropy $\omega$; diamonds mark the true value. Boxes: median and quartiles; whiskers: 95% range; 100 data sets per scenario.

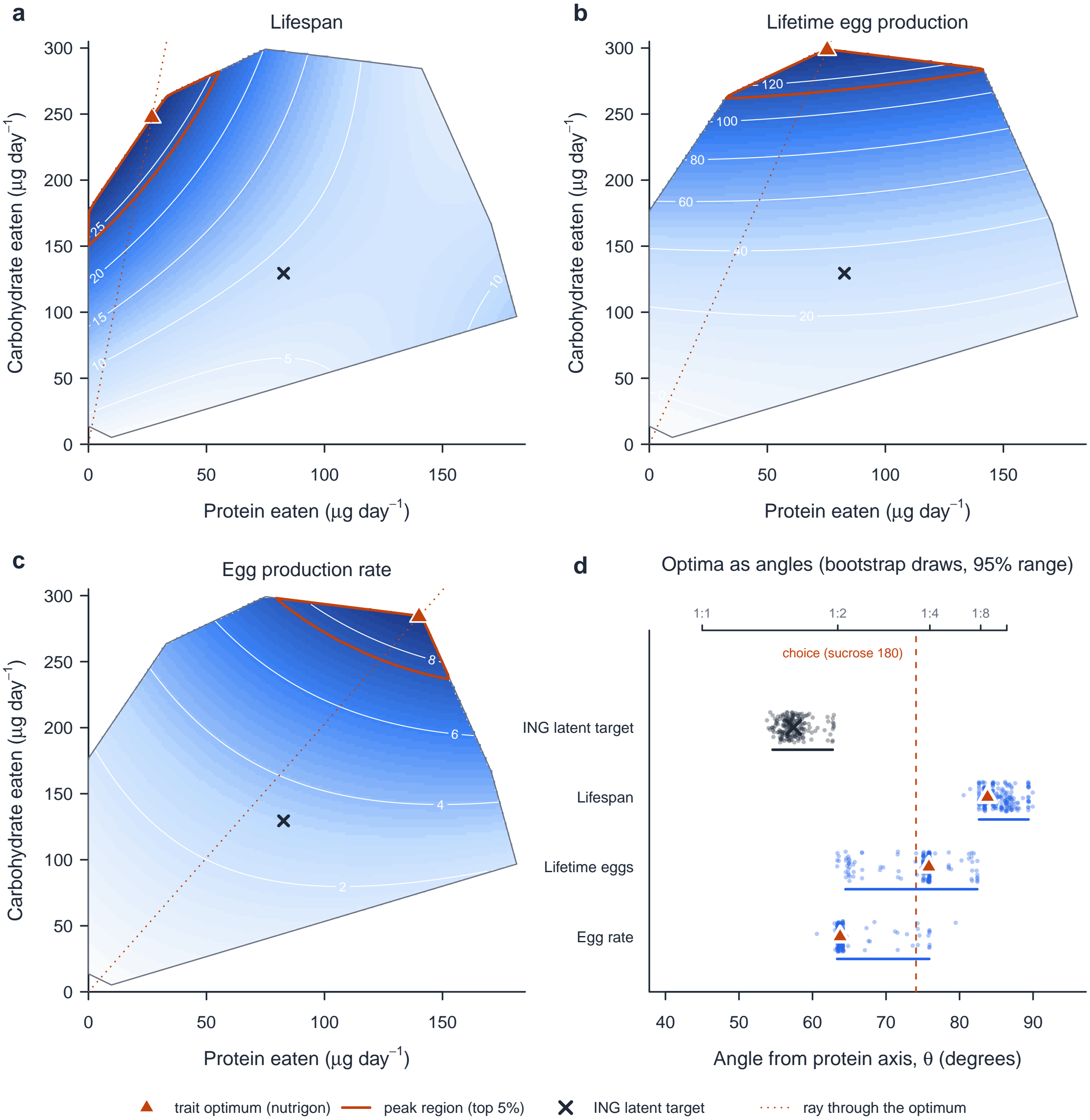


**Figure S16:** Performance landscapes and the latent intake target. (a) Lifespan, (b) lifetime egg production and (c) egg-production rate, fitted with `nutrigon` over the intake domain (full quadratic surfaces, individual flies). Triangles: optima; outlined regions: top 5% of each surface; dotted lines: rays from the origin through each optimum; ×: latent intake target of the best ING model. (d) Optima and target as angles from the protein axis, with bootstrap draws and 95% ranges (horizontal bars); dashed line: ratio self-selected in the choice experiment. Top axis: P:C ratios.

### Appendix S1: Evolutes estimated from smoothed nutritional arrays

#### S1.1 Question

The evolute of a nutritional array could in principle be estimated without a regulatory model: smooth the observed intakes across rails, differentiate the smoothed curve twice, and compute its centres of curvature. Here we ask whether this model-free route is reliable for a design such as that of Lee et al. (2008), with seven rails per concentration and the sampling error of the observed treatment means.

#### S1.2 Design

We used as truth the exact conic of the fitted symmetric anisotropic model (Aniso+L2) at each of the four food concentrations, observed on the seven rails of the Lee design. Multiplicative noise was added to the true intakes at three levels: none; the sampling error of a treatment mean (SD 0.056 on the log scale, the median observed $s_i/\sqrt{n_i}$); and the total deviation of the treatment means from the model, combining sampling error and the among-treatment SD $\tau$ of the same fit (SD 0.101). In polar form, the log radius was smoothed as a function of rail angle with a cubic smoothing spline of 3–6 degrees of freedom, and centres of curvature were computed from the spline at 61 angles spanning the design. Each setting was replicated 500 times. Error is the median distance between estimated and true centres of curvature, as a percentage of the distance of the apparent target from the origin at that concentration. We also recorded how often the estimated radius of curvature had the wrong sign (the curve bending the wrong way) or exceeded three times the true radius.

#### S1.3 Results

Without noise, the error fell from 44% to 4% as the spline became more flexible (3 to 6 degrees of freedom; averages over concentrations), because a stiff spline flattens the true curvature (Table S1.1; Fig. S1.1b). With noise, the opposite happened. At the sampling error of the Lee data, the error was smallest at 4 degrees of freedom (39%) and increased to 68% at 6, and the curvature had the wrong sign in up to 18% of evaluations. At the total deviation of the treatment means, the error was 49–88% and the sign was wrong in up to 27% of evaluations. Heavier smoothing therefore reduced the variance only by biasing the curvature, and no amount of smoothing gave an accurate evolute (Fig. S1.1a).

#### S1.4 Conclusion

With seven rails, a model-free evolute is dominated by the choice of smoothing. Because the regulatory model specifies the conic analytically (main text Eq. 4), we computed evolutes from the fitted ellipses instead.

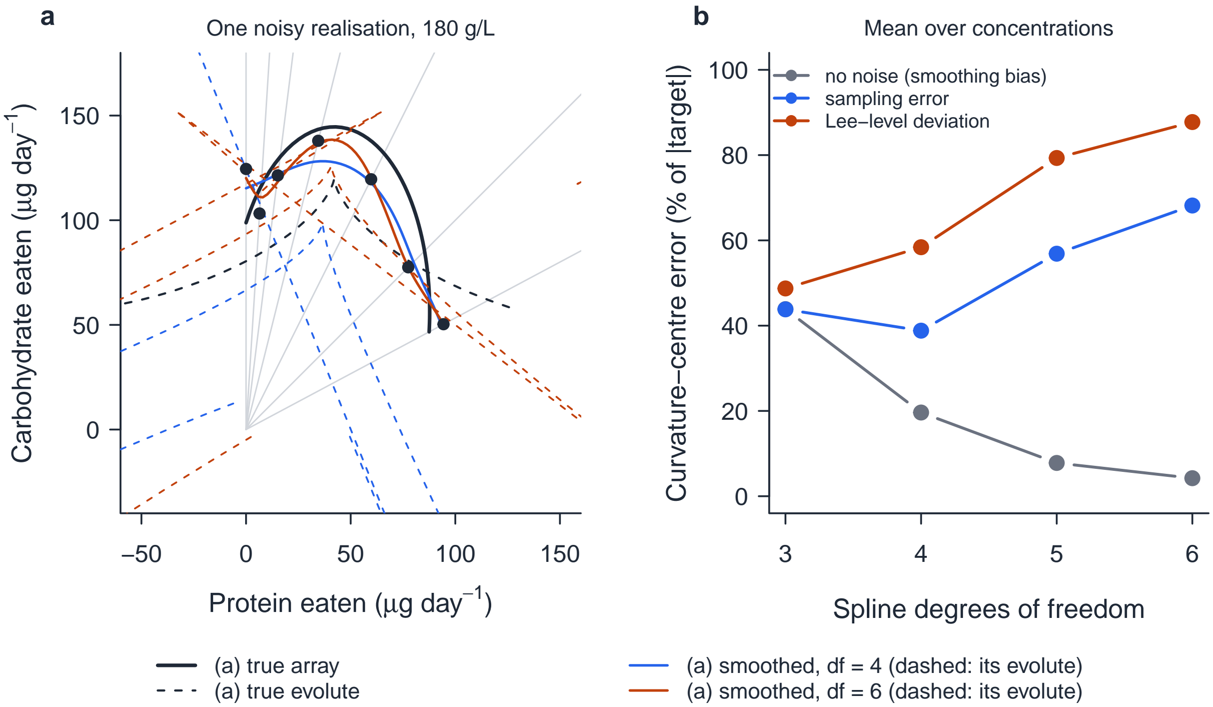


**Figure S1.1:** Evolutes estimated from smoothed no-choice arrays. (a) One noisy realisation at $180\,\mathrm{g\,L^{-1}}$ (total noise): the true array and its evolute (black), and arrays smoothed with 4 and 6 degrees of freedom with their evolutes (dashed). (b) Median error of the estimated centres of curvature against spline degrees of freedom, for the three noise levels, averaged over concentrations.

### Appendix S2: Exact forward solution on a single diet

This appendix gives the algebra behind the exact solution under asymmetric regulation and the corners and abrupt switches in the rule of compromise (main text §§2.4 and 3.3; Appendix A.6). Notation follows the main text: diet $i$ has unit-sum composition $\mathbf{c}_i = (c_{Pi}, c_{Ci})^\top$, total nutrient intake $t = P + C$, volume per unit nutrient $v_i = \mathbf{w}^\top \mathbf{c}_i / F_i$, and target $\boldsymbol{\mu} = (\mu_P, \mu_C)^\top$. The regulatory metric in proportional coordinates is $Q_z$, with off-diagonal element $q_{PC}$, and the excess multipliers are $\kappa_j = e^{\eta_j}$.

#### S2.1 Breakpoints and intervals

Along the rail, nutrient $j$ crosses its target where $t\,c_{ji} = \mu_j$, i.e. at $b_{ji} = \mu_j / c_{ji}$. There is no crossing if $c_{ji} = 0$; for example, protein on the pure-carbohydrate rail is always in complete deficit. Sorting $\{0, b_{Pi}, b_{Ci}\}$ partitions $[0, \infty)$ into at most three intervals $I_k = [\ell_k, u_k]$, the last unbounded. Within an interval, each nutrient is either in deficit throughout ($t\,c_{ji} \leq \mu_j$, multiplier $s_j = 1$) or in excess throughout (multiplier $s_j = \kappa_j$).

#### S2.2 The objective on each interval

On $I_k$ the scaled deviations are linear in $t$,

$$\delta_j(t) = s_j \, \frac{t\,c_{ji} - \mu_j}{\mu_j} = \alpha_j t - s_j, \qquad \alpha_j = \frac{s_j\,c_{ji}}{\mu_j},$$

so $\boldsymbol{\delta}(t) = \boldsymbol{\alpha} t - \mathbf{s}$ with $\boldsymbol{\alpha} = (\alpha_P, \alpha_C)^\top$ and $\mathbf{s} = (s_P, s_C)^\top$. Substituting into the regulatory loss $R = \boldsymbol{\delta}^\top Q_z \boldsymbol{\delta}$ and adding the acquisition cost $\lambda_1 v_i t + \lambda_2 v_i^2 t^2$ gives

$$J_i(t) = A_2 t^2 + A_1 t + A_0, \qquad A_2 = \boldsymbol{\alpha}^\top Q_z \boldsymbol{\alpha} + \lambda_2 v_i^2, \quad A_1 = -2\,\boldsymbol{\alpha}^\top Q_z \mathbf{s} + \lambda_1 v_i, \quad A_0 = \mathbf{s}^\top Q_z \mathbf{s}. \tag{S1}$$

Because $Q_z$ is positive definite and $\boldsymbol{\alpha} \neq \mathbf{0}$ (every diet supplies at least one nutrient), $\boldsymbol{\alpha}^\top Q_z \boldsymbol{\alpha} > 0$. Since $\lambda_2 \geq 0$, it follows that $A_2 > 0$. Each piece is therefore a strictly convex parabola with unconstrained minimum at $\tilde{t}_k = -A_1/(2A_2)$. Its minimum over $I_k$ is the projection $t_k = \min\{\max(\tilde{t}_k, \ell_k), u_k\}$.

#### S2.3 The global optimum

$J_i$ is continuous on $[0, \infty)$: at a breakpoint $\delta_j = 0$, whichever multiplier applies. $J_i(t) \to \infty$ as $t \to \infty$ because $A_2 > 0$ on the last interval. A global minimiser therefore exists. Because the intervals cover $[0, \infty)$, it is the best interval minimum,

$$t_i^* = \underset{t \in \{t_1, \ldots, t_K\}}{\arg\min} \, J_i(t), \qquad K \leq 3. \tag{S2}$$

Not eating ($t = 0$) is included as the lower end of the first interval. With symmetric regulation ($\kappa_P = \kappa_C = 1$) there is a single interval, and Eq. S2 reduces to the closed form given in Appendix A.6.

#### S2.4 Slope at a breakpoint

On any interval, $J_i'(t) = 2\,\boldsymbol{\alpha}^\top Q_z \boldsymbol{\delta}(t) + \lambda_1 v_i + 2\lambda_2 v_i^2 t$. At $b_{ji}$ we have $\delta_j = 0$ on both sides, and the cost terms are continuous. Only $\alpha_j$ changes, from $c_{ji}/\mu_j$ to $\kappa_j c_{ji}/\mu_j$. With $k \neq j$, the slope therefore jumps by

$$\Delta J_i'(b_{ji}) = 2\,(\kappa_j - 1)\,\frac{c_{ji}}{\mu_j}\,q_{PC}\,\delta_k(b_{ji}), \tag{S3}$$

where $\delta_k(b_{ji})$ is the scaled deviation of the other nutrient at the crossing.

#### S2.5 Consequences

- *No jump.* If $\kappa_j = 1$ or $q_{PC} = 0$, $J_i$ is continuously differentiable. Each of its pieces is strictly convex, so $J_i$ is strictly convex on $[0, \infty)$. The optimum is then unique and depends continuously on diet composition.

- *Upward jump ($\Delta J_i' > 0$).* The slope can change from negative to positive exactly at $b_{ji}$. The optimum is then $t_i^* = b_{ji}$, with nutrient $j$ held exactly at its target, over a range of diet compositions.

- *Downward jump ($\Delta J_i' < 0$).* $J_i$ is non-convex and can have a local minimum on each side of $b_{ji}$. The global optimum, and therefore the predicted intake and the likelihood, can change discontinuously with diet composition and with the parameters. Eq. S2 still finds the global optimum exactly, whereas a local numerical optimiser could stop at the other minimum.

For the *Drosophila* estimates of the best model ($q_{PC} < 0$, $\kappa_P < 1$, $\kappa_C > 1$), Eq. S3 and the intake capacity give the following.

- At carbohydrate crossings with protein in deficit, the jump is upward, giving corner solutions, with carbohydrate held exactly at $\mu_C$, on carbohydrate-rich rails: P:C 1:9.8–1:16.1 at 180 $\mathrm{g\,L^{-1}}$ and 1:12.7–1:22.9 at 360 $\mathrm{g\,L^{-1}}$, plus short runs near P:C 1:1.8 at 180 $\mathrm{g\,L^{-1}}$ and 1:1.6 at 360 $\mathrm{g\,L^{-1}}$ (Table S2.2).

- At protein crossings with carbohydrate in deficit, the jump is downward, giving one abrupt switch at 360 $\mathrm{g\,L^{-1}}$, at P:C 1:1.38 (0.72). There, predicted intake jumps by 1.10 $\mu\mathrm{g\,day^{-1}}$, about 13 times the typical change between neighbouring rails. Switches were distinguished from steep but continuous changes by bisecting the interval of rail angles: a discontinuity keeps its size as the interval shrinks (Table S2.2).

- The intake capacity ($V_{\max} = 1.75\ \mu\mathrm{L\,day^{-1}}$) binds at the two lowest concentrations, on rails between P:C 1:5.0 and 1.96:1 at 45 $\mathrm{g\,L^{-1}}$ and between 1:5.7 and 1.67:1 at 90 $\mathrm{g\,L^{-1}}$. On these rails the optimum is the end point $t = V_{\max}/v_i$ of the last interval, and intakes lie on the line $\mathbf{w}^\top \mathbf{x} = F\,V_{\max}$.

Eq. S3 agreed with exact one-sided slopes of the regulatory objective at 18 breakpoints to a relative error below $2 \times 10^{-8}$ (Table S2.1).

### Appendix S3: ING on other data sets: tests and limits

#### S3.1 Question

Flies given a choice between a protein-containing food and a sucrose solution selected about P:C 1:4 in Lee et al. (2008) and in Jensen et al. (2015), whereas the latent target inferred from the Lee no-choice array lies near 1:1.6. We asked (i) whether the best ING model, fitted to the Lee no-choice array, predicts the choice experiments of Jensen et al. (2015) and Morimoto and Wigby (2016); (ii) which of two simple mechanisms explains the carbohydrate bias of choices that include a pure-sucrose food; and (iii) what latent target ING infers from the no-choice array of Jensen et al. (2015). Finally (iv), we applied the single-concentration analysis of the caterpillars to the F1 hybrid of the *Heliothis* pair (Section S3.5).

#### S3.2 Data and methods

*Choice experiments.* Jensen et al. (2015) offered males and females (Dahomey) a holidic food with P:C 1:1 (180 or 360 $\mathrm{g\,L^{-1}}$) or 1:2 (360 $\mathrm{g\,L^{-1}}$) together with a sucrose solution (180 or 360 $\mathrm{g\,L^{-1}}$), five pairs in total, and measured cumulative intake over 15 days. Mean intakes and standard errors were extracted from the vector graphics of their Fig. 4, which reproduces their pooled ratios (males C:P 4.57 against 4.43 reported; females 4.03 against 3.96). Morimoto and Wigby (2016) offered males two mixed foods (sucrose and yeast hydrolysate, P:C 1:16 and 3:1) at 45, 90 or 180 $\mathrm{g\,L^{-1}}$, with individual cumulative intake over 4 days (68 males); we used the geometric means on day 4. The choice data of Lee et al. (2008) are those of the main text (individual flies, days 0–6). For each data set and sex, we predicted intake from the best ING model of the main text, re-estimating only the appetite scale $\rho$ (target $\rho\boldsymbol{\mu}$) and keeping the regulatory metric, asymmetry, volume cost and capacity at their Lee estimates, with volume cost and capacity shared between the two foods. Food volumes were converted to nutrients with the composition of each food. Intervals for the predicted ratios came from 50 bootstrap parameter sets of the best model (main text), with $\rho$ re-estimated for each. We then added, one at a time, two one-parameter mechanisms and estimated them, with $\rho$, from the choice data: a reward $\gamma$ per µL of a pure-sucrose food, and a volume limit on the protein-richer food. Fits were compared by AICc computed from the squared errors of log protein and log carbohydrate intake.

*No-choice array.* Jensen et al. (2015) report, for each sex, the mean and standard error of daily protein and carbohydrate intake on 28 holidic diets on the same seven rails and four concentrations as Lee et al. (2008) (their Table S4). Because individual data are not available, the treatment-mean likelihood of the main text was applied to the log of the mean intake, with sampling variance $(\mathrm{SE}_t/\bar{t})^2$. Protein was supplied as free amino acids and carbohydrate as sucrose, so food mass per µg of nutrient is 1 for both ($\mathbf{w} = (1, 1)$). We fitted the same 64 models to each sex (40 starting values, and starts from the model without capacity for models with capacity) and profiled the target ratio of the best model.

#### S3.3 Results

Fitted to the Lee no-choice array, the model predicted C:P of about 1.5 for the five food pairs of Jensen et al. (2015), whereas the flies selected 2.8–5.7 (Table S3.1; Fig. S3.1a). A reward for the sucrose solution improved the fit, but a volume limit on the protein-containing food fitted far better (AICc $-34.8$ against $-22.0$ for males and $-37.9$ against $-16.4$ for females) and reproduced the variation among food pairs: the ratio was most carbohydrate-biased when the protein-containing food supplied less protein per microlitre (Fig. S3.1b). The estimated limits were 0.18 (males) and

0.33 $\mu L\,day^{-1}$ (females), whereas flies confined to the same 1:1 foods drank about 1 $\mu L\,day^{-1}$. For the Lee choice data (individual flies, days 0–6), a reward for the sucrose solution fitted better than a volume limit on the yeast solution (AICc $-36.0$ against $-30.8$, and $-27.6$ without either), and the estimated limit (1.2 $\mu L\,day^{-1}$) was close to the single-food capacity estimated from the no-choice array (1.75 $\mu L\,day^{-1}$) rather than a small fixed volume. Males offered two mixed foods selected C:P 1.72, 1.49 and 1.74 at 45, 90 and 180 $g\,L^{-1}$ (Morimoto and Wigby, 2016), close to the latent target of the Lee flies (1.57). These males drank about 4.4 $\mu L\,day^{-1}$ at the two lower concentrations, 2.5 times the capacity estimated for the Lee flies, so the full prediction, which keeps the Lee capacity, is not transferable to this experiment, and we compare it at the level of the ratio only.

In the no-choice array of Jensen et al. (2015), flies of both sexes drank about 1 $\mu L\,day^{-1}$ on every diet at 45 and 90 $g\,L^{-1}$, whatever its ratio (Fig. S3.1c), and every leading model included an intake capacity ($V_{\max} = 0.97$–$1.02$ $\mu L\,day^{-1}$; Table S3.2). At the two higher concentrations, flies ate least of the concentrated carbohydrate-rich diets. The best models placed the latent target at C:P 0.67 (females) and 0.38 (males), and a target of 1:4 was rejected in both sexes (Fig. S3.1d; Table S3.2).

#### S3.4 Conclusion

The carbohydrate bias of choice experiments that offer sucrose alone is reproduced in the experiment of Jensen et al. (2015) by a small and nearly fixed volume of the protein-containing food, whereas in the Lee data a reward for the sucrose solution explains it better. The mechanism may therefore differ between experiments, but in both laboratories the bias arises when sucrose is offered on its own, and it is absent when both foods contain protein and carbohydrate. None of the no-choice arrays supported 1:4 as the latent target. The latent target inferred from the Jensen et al. (2015) array differs from that of the Lee flies, but it rests on half of the array, because the capacity bound on all dilute diets, and on short-lived flies; we treat it as weak evidence that the target depends on diet and condition.

#### S3.5 The *Heliothis* hybrid

In the original *Heliothis* study, the authors also raised the F1 hybrid of the two *Heliothis* species (*H. subflexa* female $\times$ *H. virescens* male) on the five foods and in the choice treatment used for its parents (main text §3.1): 12 larvae per food and 12 in the choice treatment, none of which died. We fitted the same models as for the parents. The choice treatment was recorded for four days, against seven for the no-choice treatments; intake had nearly stopped by day 4 (mean cumulative protein intake rose by 9% from day 3 to day 4).

The hybrid weighted protein like its specialist mother (Table S3.3; Fig. S3.2b): $w = 1.54$ [1.11, 2.15], 2.5 [1.8, 3.6] times that of *H. virescens* and 0.86 [0.61, 1.29] times that of *H. subflexa*; on the log scale it lay 0.86 [0.53, 1.26] of the way from *H. virescens* (0) to *H. subflexa* (1). Its array was less straight than those of the parents (Fig. S3.2a): hybrids ate a nearly constant total of protein plus carbohydrate (190–198 mg) on the four foods with P:C 1:2 or more protein, but 277 mg on the most carbohydrate-rich food (7:35). An isotropic model with excess–deficit asymmetry in both nutrients had the lowest AICc, only 1.5 units ahead of the linear rule, but it predicted held-out foods twice as badly (error 47% against 24%), because it fits the single outlying food. We therefore summarise the hybrid with the linear rule, as for its parents, while noting its marginal lack of fit ($p = 0.047$). In both parents the linear rule had the lowest AICc (3.2 and 4.2 units ahead of the anisotropic model) and no lack of fit ($p = 0.65$ and 0.86). As in the parents, the direction of the target was not identified. Hybrid larvae offered a choice ate 9% [$-8$, 28] more of the regulated sum than on single foods and selected P:C 1.34:1, between the parents (1.48:1 and 1:1.08).

Lee et al. (2002) and Lee et al. (2003) were pioneering work. However, from a modelling perspective, with a single hybrid cross, we cannot tell whether the hybrid's resemblance to its mother reflects dominance, a maternal effect or the direction of the cross. The reciprocal cross and backcrosses, analysed in the same way, would allow the relative weight of protein to be studied as a heritable trait. This nevertheless reveals the usefulness of the ING for inference.

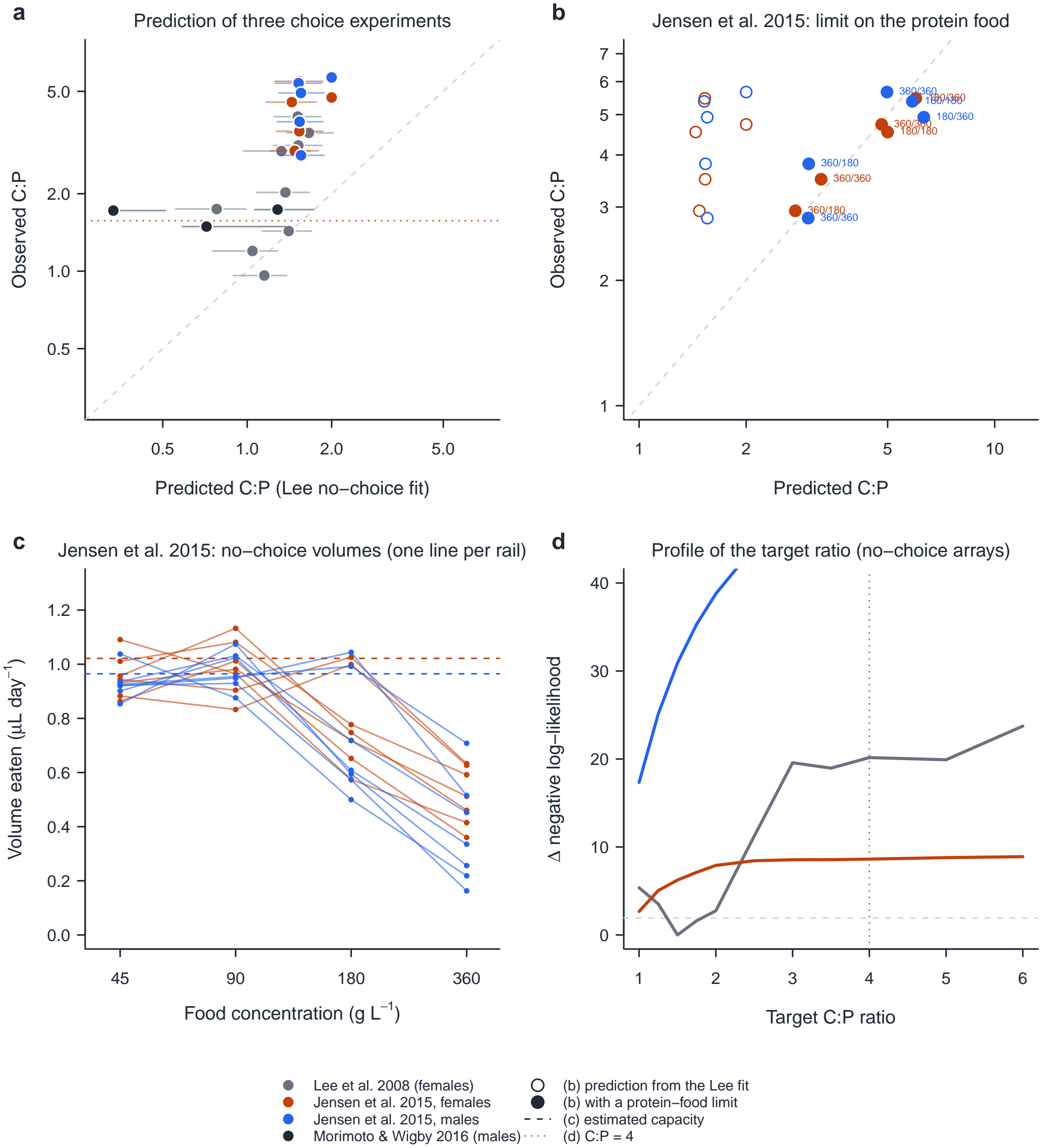



**Figure S3.1:** External tests. (a) Observed against predicted C:P for three choice experiments, from the best ING model fitted to the Lee no-choice array (only the appetite scale re-estimated); bars: 95% intervals of the prediction from bootstrap parameter sets; dotted line: the latent target of the Lee flies (C:P 1.57). (b) Jensen et al. (2015): prediction without (open) and with (filled) a volume limit on the protein-containing food; labels: concentrations ($\mathrm{g\,L^{-1}}$) of the protein food and the sucrose solution. (c) Volume eaten in the no-choice experiment of Jensen et al. (2015) by concentration, one line per rail and sex; dashed lines: estimated intake capacity. (d) Profile negative log-likelihood of the target ratio in the no-choice arrays of Lee et al. (2008) (grey) and Jensen et al. (2015) (females and males); dashed horizontal line: 1.92.

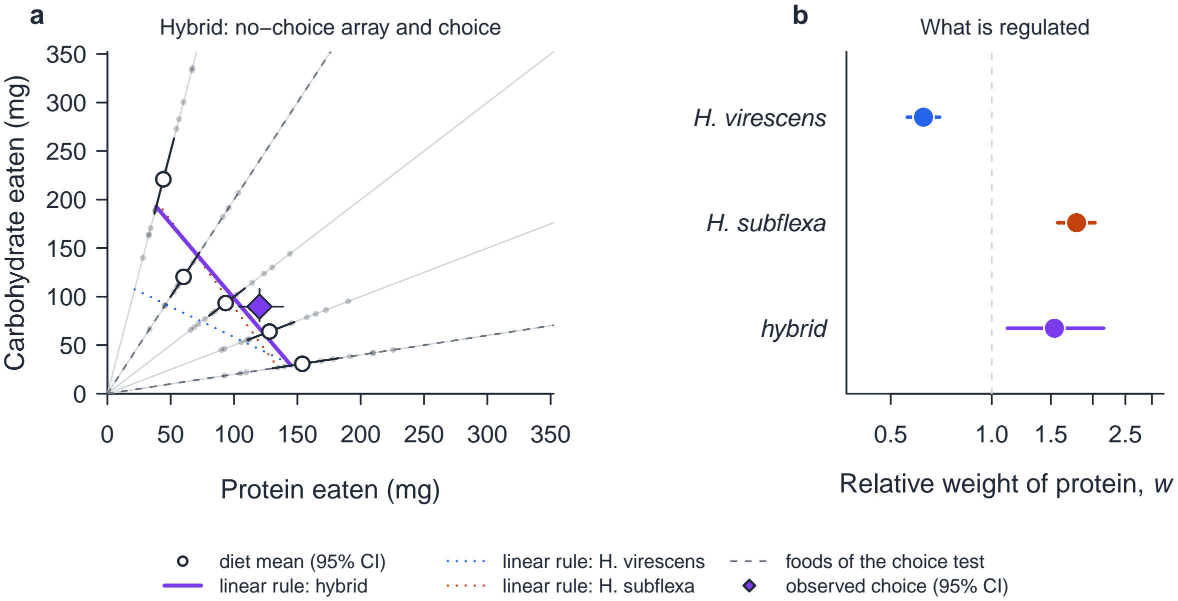


**Figure S3.2:** The *Heliothis* hybrid (*H. subflexa* female × *H. virescens* male). (a) Cumulative intake of individual larvae on the five foods (grey points and rails), food means with 95% intervals (open circles), the linear rule fitted to the hybrid (solid) and to each parent (dotted), the two foods of the choice treatment (dashed) and the observed choice intake (diamond; geometric mean, 95% intervals). (b) Relative weight of protein in the regulated sum, $w = a_P/a_C$, with 95% bootstrap intervals; dashed line: $w = 1$.

### Appendix S4: Performance landscapes, sensitivity analyses

#### S4.1 Methods

Three sensitivity analyses tested the robustness of optimum location:

- quasi-Poisson surfaces (log link) for the two egg traits, with optima located on the link scale;
- quadratic surfaces fitted to the 28 treatment means, the level at which Lee et al. (2008) reported optima;
- thin-plate regression splines (`mgcv`, $k = 40$, REML; Wood, 2011, 2017), with optima located within three alternative domains (the hull of treatment means, the hull of individuals after removing the outermost 5% by convex-hull peeling, and the full individual hull).

We also estimated 95% confidence regions for the location of each trait optimum with the procedure of del Castillo et al. (2022), implemented in the R package `OptimaRegion` (del Castillo et al., 2023) (`OptRegionQuad`, 500 simulations). The package constrains the optimum to a rectangle intersected with a triangle anchored at the origin, and we used the smallest such triangle containing all intakes. Because this domain extends beyond the observed intakes, we repeated the procedure with the optimum constrained to the convex hull of individual intakes, as in `nutrigon`. We drew 2,000 coefficient vectors from the sampling distribution of each surface, kept those inside the 95% confidence region of the coefficients (Mahalanobis distance), and maximised each exactly over the hull: at the stationary point if it is a maximum inside the hull, and otherwise at the best point on the hull boundary, along which the surface is quadratic in one variable. The confidence region is the convex hull of the resulting optima. We did this for the three full quadratic surfaces and for the quasi-Poisson surfaces of the two egg traits. Finally, we asked whether the ING target lay inside each region, and computed the distance between the target and each optimum, and between pairs of optima, over bootstrap draws of both.

The hypothesis that regulation mirrors the curvature of performance, $Q$ proportional to $-H_W$ at the trait optimum, is defined only at an interior maximum. We therefore tested it only where such a maximum existed (log egg-production rate). We compared the principal axes and anisotropies of $Q_z$ and of $-H_W$, both transformed to proportional coordinates around the ING target and normalised to unit trace. Uncertainty came from a joint bootstrap ($B = 200$) in which the ING model and the quasi-Poisson surface were refitted to the same resamples. Proportionality between the two matrices is unaffected by any linear rescaling of the nutrient axes.

#### S4.2 Results

Fitted to the 28 treatment means, the full quadratic surfaces reproduced the optima reported by Lee et al. (2008) (lifespan 1:15.2, lifetime eggs 1:3.89, egg rate 1:2.02; Table S7). Thin-plate surfaces also placed every optimum on the domain edge, whichever domain was used (Table S8; Fig. S7).

Confidence regions for the location of the optima confirmed that they are maxima at the edge of the intake domain (Table S9; Fig. S8). Within the domain allowed by `OptimaRegion`, every 95% confidence region lay at the edge of that domain and outside the observed intakes. Constrained to the observed intakes, the confidence regions of the three full quadratic surfaces lay entirely on the boundary of the intake domain, at P:C 1:8.0–1:78 (lifespan), 1:3.55–1:3.99 (lifetime eggs) and 1:2.01–1:2.33 (egg-production rate). Their ratio ranges did not overlap, and the optima were 68–122 $\mu g\,day^{-1}$ apart (Table S10). The quasi-Poisson surfaces gave wider regions, partly inside the domain (lifetime eggs 1:1.3–1:12.6; egg-production rate 1:1.4–1:4.9). The ING target lay outside every confidence region. Its ratio fell within the ratio span of the two log-scale regions, but all trait optima lay at much higher total intake, 127–169 $\mu g\,day^{-1}$ from the target (Table S9). The curvature of regulation did not mirror that of performance. Around the target, the principal axes of $Q_z$ and of the log egg-rate Hessian differed by $77^\circ$ for the best model (bootstrap median $60^\circ$ [11, 88]), and the egg-rate surface was close to isotropic ($\omega = 0.55$; Table S13; Fig. S10).

### Appendix S5: Robustness and identifiability of the inferred regulation

This appendix addresses three questions about the best model fitted to the no-choice array of Lee et al. (2008). Which of its components are separately identified by the design (S5.1)? Is the inferred target robust when the true regulatory loss is not quadratic (S5.2)? Can a fitness-based objective, given the same freedom in costs, explain the array as well (S5.3)?

#### S5.1 Profile likelihoods and parameter correlations

*Methods.* For the excess:deficit parameters $\eta_P$ and $\eta_C$, the metric parameters $a$ and $b$ (which map to $Q_z$ through a hyperbolic tangent, so that $a = b = 0$ is isotropy), the quadratic volume cost $\lambda_2$ and the capacity $V_{\max}$, we fixed the parameter on a grid and re-estimated all others. Each grid was swept outwards from the estimate, starting each fit from the solution at the previous grid value and from three further starts. The 95% profile interval is the set of values whose log likelihood lies within 1.92 of the maximum. We also computed the Spearman correlations among the 200 parametric-bootstrap estimates of the best model (*Model set, fitting and inference*), on the fitting scale, as a measure of compensation between components.

*Results.* Every profile had a single minimum at the estimate (Fig. S13). Equal penalties for excess and deficit were excluded for both nutrients (Table S16): the protein excess:deficit weight had a profile interval of 0.03–0.25, and the carbohydrate weight 1.9–19.5. The carbohydrate profile flattened above this interval: for every weight from about 30 to 3000, the log likelihood was 2.3–2.6 units below its maximum, just beyond the 95% cut-off. The data therefore bound the carbohydrate asymmetry from below but only weakly from above, which is why its bootstrap interval extends to 96. The two metric parameters, $\lambda_2$ (0.036–0.051) and $V_{\max}$ (1.64–1.87 $\mathrm{\mu L\,day^{-1}}$) had closed intervals that agreed with the bootstrap intervals. The strongest correlations among bootstrap estimates were between the carbohydrate target and the metric parameter $b$ ($-0.83$), and between $a$ and $b$ (0.77): the orientation of the metric and the carbohydrate component of the target trade off against each other. The volume cost and the capacity were at most weakly correlated with any other parameter ($|r| \leq 0.37$), and the two asymmetry parameters were nearly independent of each other (0.12). The components of the best model are therefore separately identified, with the exception of the upper range of the carbohydrate asymmetry.

#### S5.2 Misspecified regulatory losses

*Methods.* Described in the main text (§3.5) and Appendix A.10. Each non-quadratic loss was given the target ratio, metric, excess–deficit weights, volume cost and capacity of the best model; its overall scale and the magnitude of its target (but not the target ratio) were then chosen by least squares on the observed treatment means, so that each generating model was a plausible description of the data. We had planned a loss quadratic in log-ratio deviations, but with the parameters of the best model it could not describe the array (RMSE 0.45 on the log scale, against 0.06 for the quadratic loss), so we replaced it by a Box–Cox scale with $\beta = 0.5$, halfway between the proportional and the log scale.

*Results.* With a quadratic loss, the best model recovered the target ratio without bias (median C:P 1.60 [95% range 1.29, 1.89] for a true 1.57) and was selected in 97% of data sets (Table S17). Every non-quadratic loss biased the estimate, by up to about a quarter, in a direction that depended on the loss. Losses with heavier tails than the quadratic underestimated the carbohydrate share of the target (linear in distance: median 1.16 [0.97, 1.35]; Huber: 1.34 [1.12, 1.58]), whereas a loss with lighter tails (1.85 [0.97, 2.29]) and Box–Cox deviations (2.00 [1.51, 2.41]) overestimated it. The asymmetric, exponential-tailed LINEX loss gave 1.50 [0.99, 1.75]. The simpler architectures were biased in the same directions. Across all 600 misspecified and correctly specified data sets, the largest estimate was 2.6, and every estimate from every fitted model was below 3. Model selection did not reveal the misspecification: the best model was preferred in 51–100% of data sets. All non-quadratic generating models fitted the observed treatment means less well than the quadratic loss (RMSE 0.075–0.161 against 0.062 on the log scale), although their parameters other than scale and target magnitude were not re-estimated.

Therefore, the precise value of the latent target depends on the assumed shape of the regulatory loss, and the interval of 1.32–1.89 reflects uncertainty within the quadratic model only. Over a range of plausible losses, the inferred target lay between about C:P 1.2 and 2.0, and the conclusion that it lies far from the self-selected ratio of 3.5–4 held in every case.

#### S5.3 Fitness-based objectives with nutrient-specific costs

*Methods.* Described in the main text (§3.6) and Appendix A.12. Six objectives were fitted: (A) a trait surface with a volume cost, as in the main analysis; (B) A plus linear costs for each nutrient; (C) B plus quadratic costs for each nutrient; (D) C plus an intake capacity; (E) the costs of C without a trait; and (F) E plus a capacity. Because the objective is invariant to its scale, the weight of the trait was set to 1 in A–D and $\lambda_2$ to 1 in E–F. Every objective is quadratic in $(P, C)$, so the optimum on each rail is exact. In cross-validation, the performance surface was refitted to the flies of the training treatments in every fold.

*Results.* Without nutrient-specific costs (A), the three traits gave the same poor fit (AICc 50.0), because the fit collapsed to feeding at constant volume, in which the trait has no influence on intake (Table S18). Refitting the surface within folds and using a surface fitted to all flies gave the same held-out rail error (73%), so the cross-validation of the main analysis is not affected by the held-out flies contributing to the surface. Linear nutrient costs alone (B) did not rescue the traits, and these models extrapolated very poorly to held-out concentrations. With linear and quadratic nutrient costs (C, D), all three traits reached the likelihood of symmetric anisotropic ING with the same costs (Aniso+L12, Aniso+L12+Cap; AICc $-30.4$ to $-31.2$), but not more than the costs alone (E, F; AICc $-34.0$ and $-35.2$). The likelihood-ratio statistics for adding the trait to the costs were at most 0.4. With free nutrient costs, a quadratic surface contributes only its interaction term, which the anisotropic metric of ING already represents. The implied targets of these objectives (C:P 1.05–1.29) were close to those of symmetric ING (1.18–1.33), and far from the self-selected 1:4. The best ING model, with asymmetric regulation, remained 13.1 AICc units ahead of every fitness-based objective and predicted held-out rails (8.2%) and concentrations (12.9%) better than any of them (12.6–15.8% and 16.4–17.6%). These results narrow what the trait-maximisation test can show. A performance surface fitted to the same flies adds no information about intake beyond what nutrient-specific costs provide, so the no-choice array cannot distinguish the maximisation of a measured fitness component under unknown costs from regulation towards a target. What it can show is that the measured fitness components, on their own, do not account for the rule of compromise, and that the asymmetry of regulation, which no quadratic fitness objective contains, improves both fit and prediction.

### Supplementary tables

**Table S1:** All 64 ING models fitted to the no-choice array of Lee et al. (2008), ordered by AICc. Columns as in Table 1. Model codes: Iso/Aniso, isotropic or anisotropic regulation; AsymP, AsymC, AsymPC, excess–deficit asymmetry in protein, carbohydrate or both; L1, L2, L12, linear, quadratic or both volume costs; NoAcq, no acquisition cost; Cap, intake capacity.

| Model | $k$ | AICc | $\Delta$AICc | $\tau$ | Target C:P | $\omega$ | LORO (%) | LOCO (%) |
| --- | --- | --- | --- | --- | --- | --- | --- | --- |
| Aniso+AsymPC+L2+Cap | 9 | -44.24 | 0.00 | 0.045 | 1.57 | 0.77 | 8.2 | 12.9 |
| Aniso+AsymPC+L12+Cap | 10 | -40.95 | 3.29 | 0.042 | 1.57 | 0.86 | 8.2 | 12.1 |
| Aniso+AsymC+L2+Cap | 8 | -40.30 | 3.94 | 0.056 | 1.38 | 0.79 | 9.3 | 14.2 |
| Aniso+AsymPC+L12 | 9 | -39.79 | 4.46 | 0.049 | 1.58 | 0.88 | 10.8 | 11.0 |
| Aniso+AsymPC+L2 | 8 | -37.22 | 7.02 | 0.063 | 1.58 | 0.73 | 12.2 | 11.7 |
| Aniso+AsymC+L12+Cap | 9 | -36.77 | 7.47 | 0.054 | 1.38 | 0.87 | 11.6 | 13.9 |
| Aniso+AsymP+L2 | 7 | -36.25 | 7.99 | 0.075 | 1.56 | 0.67 | 11.8 | 13.0 |
| Aniso+AsymP+L1+Cap | 8 | -36.19 | 8.05 | 0.071 | 1.70 | 0.60 | 10.4 | 16.6 |
| Aniso+AsymP+L2+Cap | 8 | -35.67 | 8.57 | 0.070 | 1.48 | 0.71 | 13.4 | 16.5 |
| Aniso+AsymC+L12 | 8 | -35.47 | 8.77 | 0.062 | 1.40 | 0.89 | 14.5 | 54.8 |
| Aniso+L2+Cap | 7 | -34.71 | 9.53 | 0.076 | 0.85 | 0.88 | 14.0 | 17.9 |
| Aniso+L1+Cap | 7 | -34.48 | 9.76 | 0.079 | 1.47 | 0.61 | 11.8 | 17.8 |
| Aniso+L2 | 6 | -34.37 | 9.87 | 0.084 | 1.40 | 0.67 | 14.0 | 15.7 |
| Aniso+AsymC+L2 | 7 | -33.70 | 10.54 | 0.076 | 1.41 | 0.73 | 14.1 | 14.5 |
| Aniso+AsymPC+L1+Cap | 9 | -33.17 | 11.07 | 0.067 | 1.68 | 0.61 | 12.5 | 15.1 |
| Aniso+AsymP+L12+Cap | 9 | -32.42 | 11.82 | 0.069 | 1.62 | 0.64 | 12.6 | 17.0 |
| Aniso+AsymP+L12 | 8 | -32.30 | 11.94 | 0.075 | 1.54 | 0.68 | 14.4 | 14.5 |
| Aniso+AsymC+L1+Cap | 8 | -31.60 | 12.64 | 0.076 | 1.47 | 0.63 | 14.3 | 18.2 |
| Iso+AsymP+L1 | 5 | -31.46 | 12.79 | 0.098 | 1.61 | 0.50 | 13.7 | 14.4 |
| Iso+L1 | 4 | -31.34 | 12.90 | 0.104 | 1.50 | 0.50 | 13.5 | 14.7 |
| Aniso+L12+Cap | 8 | -31.17 | 13.07 | 0.076 | 1.18 | 0.76 | 13.2 | 17.8 |
| Iso+AsymP+L1+Cap | 6 | -30.89 | 13.35 | 0.094 | 1.62 | 0.50 | 13.1 | 15.0 |
| Aniso+L12 | 7 | -30.86 | 13.38 | 0.083 | 1.33 | 0.70 | 16.2 | 17.1 |
| Iso+L1+Cap | 5 | -30.85 | 13.39 | 0.099 | 1.50 | 0.50 | 13.3 | 16.4 |
| Iso+AsymC+L1 | 5 | -28.44 | 15.80 | 0.104 | 1.48 | 0.50 | 14.1 | 15.0 |
| Iso+L12 | 5 | -28.39 | 15.85 | 0.104 | 1.50 | 0.50 | 15.3 | 15.3 |
| Iso+AsymP+L12 | 6 | -28.23 | 16.01 | 0.098 | 1.61 | 0.50 | 14.5 | 12.4 |
| Iso+AsymPC+L1 | 6 | -28.18 | 16.06 | 0.098 | 1.62 | 0.50 | 14.5 | 12.9 |
| Iso+AsymC+L1+Cap | 6 | -27.64 | 16.60 | 0.099 | 1.49 | 0.50 | 13.8 | 21.6 |
| Iso+L12+Cap | 6 | -27.57 | 16.67 | 0.099 | 1.50 | 0.50 | 13.3 | 16.4 |
| Aniso+AsymP+L1 | 7 | -27.48 | 16.76 | 0.091 | 1.67 | 0.55 | 17.4 | 17.9 |
| Aniso+L1 | 6 | -27.40 | 16.84 | 0.098 | 1.53 | 0.54 | 17.8 | 16.7 |
| Iso+AsymPC+L1+Cap | 7 | -27.31 | 16.93 | 0.094 | 1.64 | 0.50 | 14.0 | 21.6 |
| Iso+AsymP+L12+Cap | 7 | -27.29 | 16.95 | 0.094 | 1.62 | 0.50 | 13.1 | 15.0 |
| Iso+AsymC+L12+Cap | 7 | -25.52 | 18.72 | 0.094 | 0.56 | 0.50 | 16.1 | 18.4 |
| Iso+AsymC+L12 | 6 | -25.22 | 19.02 | 0.104 | 1.48 | 0.50 | 17.9 | 19.5 |
| Iso+AsymPC+L12 | 7 | -24.63 | 19.61 | 0.098 | 1.62 | 0.50 | 17.2 | 18.5 |
| Aniso+AsymC+L1 | 7 | -23.95 | 20.29 | 0.098 | 1.54 | 0.55 | 19.9 | 15.7 |
| Aniso+AsymPC+L1 | 8 | -23.53 | 20.71 | 0.091 | 1.67 | 0.54 | 19.6 | 19.6 |
| Iso+L2 | 4 | -23.52 | 20.72 | 0.122 | 1.40 | 0.50 | 16.3 | 16.8 |
| Iso+AsymPC+L12+Cap | 8 | -23.33 | 20.91 | 0.094 | 1.64 | 0.50 | 16.5 | 23.7 |
| Iso+AsymC+L2 | 5 | -21.30 | 22.94 | 0.120 | 1.33 | 0.50 | 17.7 | 21.1 |
| Iso+AsymP+L2 | 5 | -21.27 | 22.97 | 0.120 | 1.52 | 0.50 | 16.7 | 17.5 |
| Iso+L2+Cap | 5 | -20.53 | 23.71 | 0.122 | 1.40 | 0.50 | 16.5 | 16.9 |
| Iso+AsymPC+L2 | 6 | -18.50 | 25.74 | 0.119 | 1.42 | 0.50 | 18.8 | 21.5 |

*(continued)*

| Model | $k$ | AICc | $\Delta$AICc | $\tau$ | Target C:P | $\omega$ | LORO (%) | LOCO (%) |
| --- | --- | --- | --- | --- | --- | --- | --- | --- |
| Iso+AsymP+L2+Cap | 6 | -18.06 | 26.18 | 0.120 | 1.53 | 0.50 | 16.8 | 17.6 |
| Iso+AsymC+L2+Cap | 6 | -18.02 | 26.22 | 0.120 | 1.33 | 0.50 | 18.0 | 22.4 |
| Iso+AsymPC+L2+Cap | 7 | -14.90 | 29.34 | 0.119 | 1.42 | 0.50 | 19.0 | 22.6 |
| Iso+AsymC+Cap | 5 | -10.90 | 33.34 | 0.146 | 1.13 | 0.50 | 20.5 | 24.5 |
| Iso+Cap | 4 | -8.59 | 35.65 | 0.163 | 1.37 | 0.50 | 21.8 | 25.6 |
| Iso+AsymPC+Cap | 6 | -8.32 | 35.92 | 0.143 | 1.00 | 0.50 | 21.6 | 24.1 |
| Aniso+Cap | 6 | -8.27 | 35.97 | 0.144 | 0.99 | 0.82 | 20.4 | 24.8 |
| Iso+AsymP+Cap | 5 | -5.82 | 38.42 | 0.163 | 1.20 | 0.50 | 22.6 | 25.5 |
| Aniso+AsymC+Cap | 7 | -5.24 | 39.00 | 0.141 | 1.23 | 0.95 | 38.6 | 24.2 |
| Aniso+AsymP+Cap | 7 | -4.79 | 39.45 | 0.143 | 0.85 | 0.86 | 58.7 | 24.5 |
| Aniso+AsymPC+Cap | 8 | -1.26 | 42.98 | 0.141 | 1.22 | 0.96 | 20.8 | 25.0 |
| Iso+NoAcq | 3 | 37.76 | 82.00 | 0.414 | 1.53 | 0.50 | 52.7 | 74.2 |
| Iso+AsymC+NoAcq | 4 | 40.10 | 84.34 | 0.411 | 1.37 | 0.50 | 52.3 | 74.0 |
| Iso+AsymP+NoAcq | 4 | 40.44 | 84.68 | 0.413 | 1.74 | 0.50 | 52.8 | 74.5 |
| Aniso+NoAcq | 5 | 43.00 | 87.24 | 0.410 | 0.10 | 1.00 | 52.3 | 74.0 |
| Iso+AsymPC+NoAcq | 5 | 43.02 | 87.26 | 0.410 | 1.51 | 0.50 | 52.6 | 74.2 |
| Aniso+AsymP+NoAcq | 6 | 46.27 | 90.51 | 0.410 | 0.10 | 1.00 | 54.1 | 74.3 |
| Aniso+AsymC+NoAcq | 6 | 46.27 | 90.51 | 0.410 | 0.10 | 0.73 | 52.4 | 74.4 |
| Aniso+AsymPC+NoAcq | 7 | 49.83 | 94.07 | 0.410 | 1.75 | 0.99 | 53.6 | 74.4 |

**Table S2:** Two non-linear extensions, estimated from the no-choice array: a Box–Cox regulatory scale (BC; $\beta = 1$ is the proportional scale of the main model) and a sucrose palatability reward (Pal; $\gamma(S/180)^{k_{\mathrm{pal}}}$ per µL of food with sucrose concentration $S$). $\mathrm{LORO}_{-0:1}$: leave-one-rail-out error excluding the protein-free rail, on which Box–Cox models without capacity extrapolate to zero intake. Choice $r$ and $\mathrm{C{:}P}_{180}$: out-of-sample prediction of the choice experiment (observed $\mathrm{C{:}P}_{180}$ 3.60). Model codes as in Table 1.

| Model | $k$ | AICc | $\Delta$AICc | LORO (%) | $\mathrm{LORO}_{-0:1}$ (%) | LOCO (%) | Target C:P | $\beta$ | $\gamma$ | $k_{\mathrm{pal}}$ | Choice $r$ | $\mathrm{C{:}P}_{180}$ |
|---|---|---|---|---|---|---|---|---|---|---|---|---|
| Aniso+AsymPC+L2+Cap | 9 | -44.24 | 0.00 | 8.1 | 8.2 | 14.5 | 1.57 | 1.00 | 0.00 | 1.00 | 0.60 | 1.57 |
| Aniso+AsymPC+L2+BC | 9 | -39.99 | 4.25 | $> 10^3$ | 10.2 | 10.6 | 1.55 | 0.79 | 0.00 | 1.00 | 0.83 | 1.66 |
| Aniso+AsymPC+L2+Cap+BC | 10 | -39.43 | 4.81 | 44.3 | 8.7 | 13.4 | 1.57 | 0.95 | 0.00 | 1.00 | 0.65 | 1.58 |
| Aniso+AsymPC+L2 | 8 | -37.22 | 7.02 | 12.2 | 11.1 | 11.7 | 1.58 | 1.00 | 0.00 | 1.00 | 0.74 | 1.63 |
| Aniso+AsymPC+L2+Cap+Pal | 11 | -35.44 | 8.80 | 12.0 | 10.8 | 13.5 | 1.53 | 1.00 | 0.07 | 0.38 | 0.61 | 1.59 |
| Aniso+L2 | 6 | -34.37 | 9.87 | 14.0 | 11.7 | 15.7 | 1.40 | 1.00 | 0.00 | 1.00 | 0.81 | 1.56 |
| Aniso+L2+BC | 7 | -34.08 | 10.16 | 13.4 | 10.9 | 22.0 | 1.38 | 0.82 | 0.00 | 1.00 | 0.84 | 1.63 |
| Aniso+AsymPC+L2+Pal | 10 | -33.16 | 11.08 | 14.6 | 10.3 | 25.5 | 1.76 | 1.00 | -0.10 | 1.98 | 0.74 | 1.69 |
| Aniso+L2+Pal | 8 | -32.52 | 11.72 | 16.0 | 11.5 | 17.9 | 4.84 | 1.00 | -0.66 | 1.12 | 0.80 | 2.83 |
| Aniso+AsymPC+L2+Cap+BC+Pal | 12 | -30.39 | 13.85 | 55.7 | 9.0 | 15.6 | 1.48 | 0.86 | 0.14 | 0.60 | 0.76 | 1.66 |

**Table S3:** Sensitivity of the choice prediction of the best model (shared form) to the assumed yeast composition (A) and to a sucrose palatability reward estimated from the choice data (C). The no-choice fit ($\text{AICc} = -44.24$) is unchanged in all scenarios. RMSE and $r$: observed against predicted log(C:P) across the nine treatments; $\text{C:P}_{180}$: mean over the three yeast concentrations at sucrose 180 $\text{g L}^{-1}$. AICc (choice): Gaussian AICc of the 18 choice log intakes given the no-choice parameters, counting $\rho$, the residual SD and $\gamma$; not comparable across yeast compositions, which change the observed intakes.

| Scenario | Extra parameters | $\rho$ | RMSE | $r$ | $\text{C:P}_{180}$ predicted | $\text{C:P}_{180}$ observed | AICc (choice) |
| --- | --- | --- | --- | --- | --- | --- | --- |
| Baseline, Aniso+AsymPC+L2+Cap (yeast 45% P, 24% C) | – | 0.49 | 0.62 | 0.60 | 1.56 | 3.51 | 26.03 |
| A: yeast 60.0% P, 17.5% C (best ratio fit) | (composition) | 0.57 | 0.44 | 0.63 | 1.52 | 2.52 | – |
| A: available protein 60.0% (largest tested; S180 gap not closed) | (composition) | 0.59 | 0.46 | 0.63 | 1.52 | 2.63 | – |
| C: sucrose palatability ($\gamma = 0.255$) | $\gamma$ (from choice) | 0.56 | 0.45 | 0.42 | 1.92 | 3.51 | 18.00 |

**Table S4:** Angular separation between trait optima (full quadratic surfaces), estimated with `nutrigon_compare` (paired bootstrap of flies, $B = 500$). `nutrigon_check`: reliability of the interval judged against a validation grid simulated on the Lee design (28 design points, their replication and intake scatter) at the signal-to-noise ratio of the two surfaces (`nutrigon_build_grid`; 100 configurations, 20 simulated data sets each, $B = 50$); coverage: coverage of nominal 95% intervals pooled over the 10 nearest configurations.

| Comparison | $\theta_1$ ($^\circ$) | $\theta_2$ ($^\circ$) | Separation ($^\circ$) [95% CI] | `nutrigon_check` | Coverage [95% CI] |
| --- | --- | --- | --- | --- | --- |
| Lifespan vs. Lifetime eggs | 83.8 | 75.8 | 8.1 [2.2, 23.9] | Close to nominal | 0.955 [0.917, 0.976] |
| Lifespan vs. Egg-production rate | 83.8 | 63.9 | 20.0 [10.6, 26.0] | Close to nominal | 0.940 [0.898, 0.965] |
| Lifetime eggs vs. Egg-production rate | 75.0 | 63.9 | 11.1 [0.1, 19.0] | Close to nominal | 0.950 [0.910, 0.973] |

**Table S5:** Simulation study on the design of Lee et al. (2008) (100 data sets per scenario; S1–S7 as in the Methods). Selected: percentage of data sets in which AICc selected the generating model. Estimates of the generating model: median [95% range]. ex:def, excess:deficit weight. Model codes as in Table 1.

| Scenario | Generating model | Selected (%) | Most frequent alternative (%) | Target C:P, true; estimated | $\omega$, true; estimated | Protein ex:def, true; estimated | $\lambda_2$, true; estimated |
|---|---|---|---|---|---|---|---|
| S1 | Iso+L2 | 79 | Aniso+L2 (8) | 1.40; 1.38 [1.15, 1.67] | 0.50; 0.5 [0.5, 0.5] | 1.00; 1 [1, 1] | 0.073; 0.0728 [0.0651, 0.0843] |
| S2 | Aniso+L2 | 82 | Iso+L1 (11) | 1.40; 1.41 [0.961, 1.68] | 0.67; 0.68 [0.614, 0.832] | 1.00; 1 [1, 1] | 0.055; 0.0543 [0.0424, 0.0654] |
| S3 | Iso+AsymP+L2 | – | Iso+L2 (76) | 1.52; 1.5 [1.17, 1.97] | 0.50; 0.5 [0.5, 0.5] | 0.37; 0.457 [0.0698, 2.98e+03] | 0.074; 0.0741 [0.0639, 0.0828] |
| S4 | Aniso+AsymPC+L2+Cap | 92 | Aniso+AsymPC+L2 (8) | 1.57; 1.57 [1.24, 1.86] | 0.78; 0.769 [0.706, 0.852] | 0.08; 0.0755 [0.0218, 0.283] | 0.042; 0.042 [0.0311, 0.0524] |
| S5 | Aniso+L2 | 78 | Iso+L1 (18) | 1.40; 1.34 [0.939, 1.64] | 0.67; 0.687 [0.612, 0.82] | 1.00; 1 [1, 1] | 0.055; 0.0598 [0.046, 0.0708] |
| S6 | Aniso+L2 | 34 | Iso+L1 (53) | 1.40; 1.4 [0.632, 1.75] | 0.67; 0.685 [0.59, 0.93] | 1.00; 1 [1, 1] | 0.055; 0.0558 [0.0378, 0.0789] |
| S7 | Aniso+L2 | 36 | Iso+L1 (44) | 1.40; 1.34 [0.00587, 1.89] | 0.67; 0.698 [0.593, 1] | 1.00; 1 [1, 1] | 0.055; 0.0521 [0.0294, 0.0815] |

**Table S6:** Joint fits to the no-choice and choice data with common regulation and an appetite scale $\rho$, with the volume cost and capacity shared between the two foods or applied to each food separately (per food). $\Delta$AICc: relative to the best joint model (per-food form). $\sigma_c$: among-treatment SD of the choice log treatment-mean intakes, in addition to their sampling error from the individual flies. The last four models (linear volume cost) are those that predicted the choice ratios best out of sample (Table S19); models without a quadratic cost have the same fit under both forms. Parameter estimates are those of the per-food fit; ex:def, excess:deficit weight. Model codes as in Table 1.

| Model | AICc (shared) | AICc (per food) | $\Delta$AICc | $\sigma_c$ (shared) | $\sigma_c$ (per food) | Target C:P | $\omega$ | Protein ex:def | Carbohydrate ex:def | $\rho$ |
| --- | --- | --- | --- | --- | --- | --- | --- | --- | --- | --- |
| Aniso+AsymPC+L2+Cap | -23.46 | -35.96 | 0.00 | 0.36 | 0.24 | 1.91 | 0.74 | 0.05 | 6.93 | 0.58 |
| Aniso+AsymPC+L2 | -23.85 | -31.27 | 4.69 | 0.29 | 0.22 | 1.92 | 0.68 | 0.08 | 3.92 | 0.58 |
| Aniso+AsymP+L1+Cap | -25.54 | -30.36 | 5.60 | 0.28 | 0.24 | 1.82 | 0.59 | 0.16 | 1.00 | 0.60 |
| Aniso+AsymP+L2 | -23.48 | -29.30 | 6.66 | 0.29 | 0.24 | 1.72 | 0.64 | 0.14 | 1.00 | 0.58 |
| Aniso+AsymPC+L1+Cap | -22.15 | -27.02 | 8.94 | 0.29 | 0.24 | 1.82 | 0.59 | 0.16 | 1.55 | 0.60 |
| Iso+AsymP+L1+Cap | -22.40 | -25.57 | 10.39 | 0.23 | 0.23 | 1.69 | 0.50 | 0.15 | 1.00 | 0.67 |
| Iso+AsymP+L1 | -25.35 | -25.35 | 10.61 | 0.23 | 0.23 | 1.67 | 0.50 | 0.15 | 1.00 | 0.67 |
| Aniso+L2 | -19.76 | -24.82 | 11.14 | 0.29 | 0.26 | 1.57 | 0.63 | 1.00 | 1.00 | 0.55 |
| Iso+L1 | -24.07 | -24.07 | 11.89 | 0.24 | 0.24 | 1.56 | 0.50 | 1.00 | 1.00 | 0.65 |
| Aniso+AsymC+L2 | -17.45 | -23.80 | 12.16 | 0.30 | 0.26 | 1.57 | 0.66 | 1.00 | 2.09 | 0.55 |
| Aniso+L1 | -20.98 | -20.98 | 14.98 | 0.23 | 0.23 | 1.62 | 0.55 | 1.00 | 1.00 | 0.62 |
| Iso+AsymP+L2 | -10.46 | -17.56 | 18.40 | 0.27 | 0.21 | 1.71 | 0.50 | 0.20 | 1.00 | 0.66 |
| Iso+L2 | -11.18 | -17.46 | 18.50 | 0.28 | 0.22 | 1.50 | 0.50 | 1.00 | 1.00 | 0.63 |
| Iso+AsymC+L2 | -8.56 | -14.76 | 21.20 | 0.28 | 0.23 | 1.47 | 0.50 | 1.00 | 0.76 | 0.63 |
| Iso+AsymPC+L2 | -7.58 | -14.62 | 21.34 | 0.27 | 0.21 | 1.70 | 0.50 | 0.20 | 0.94 | 0.66 |

**Table S7:** Optima of full quadratic surfaces fitted to individual flies or to the 28 treatment means, the level at which Lee et al. (2008) reported optima of about 1:16 (lifespan), 1:4 (lifetime eggs) and 1:2 (egg rate).

| Fitting level | Trait | $P_{\text{opt}}$ | $C_{\text{opt}}$ | $\theta$ ($^\circ$) | P:C | Interior maximum |
|---|---|---:|---:|---:|---:|---|
| Individual flies (n = 973) | Lifespan | 26.9 | 247.4 | 83.8 | 1:9.21 | no |
| Individual flies (n = 973) | Lifetime eggs | 75.4 | 298.5 | 75.8 | 1:3.96 | no |
| Individual flies (n = 973) | Egg-production rate | 140.0 | 284.0 | 63.8 | 1:2.03 | no |
| Treatment means (n = 28) | Lifespan | 9.3 | 141.7 | 86.2 | 1:15.17 | no |
| Treatment means (n = 28) | Lifetime eggs | 40.6 | 157.9 | 75.6 | 1:3.89 | no |
| Treatment means (n = 28) | Egg-production rate | 81.3 | 164.0 | 63.6 | 1:2.02 | no |

**Table S8:** Sensitivity of optimum location to surface type (full quadratic or thin-plate regression spline) and to the definition of the intake domain (convex hull of treatment means, of individuals after removing the outermost 5% by hull peeling, or of all individuals). Distance to edge in $\mu\text{g}\,\text{day}^{-1}$; every optimum lies on or next to the edge of its domain.

| Trait | Domain | Surface | $P_{\text{opt}}$ | $C_{\text{opt}}$ | P:C | Distance to edge |
|---|---|---|---:|---:|---:|---:|
| Lifespan | treatment means | quadratic | 9.0 | 142.0 | 1:15.8 | 0.09 |
| | treatment means | thin-plate | 9.0 | 142.0 | 1:15.8 | 0.09 |
| | individuals (95% peeled) | quadratic | 17.0 | 175.0 | 1:10.3 | 0.00 |
| | individuals (95% peeled) | thin-plate | 4.5 | 142.0 | 1:31.6 | 0.04 |
| | individuals (all) | quadratic | 26.5 | 246.5 | 1:9.3 | 0.03 |
| | individuals (all) | thin-plate | 0.0 | 176.5 | 1:$\infty$ | 0.00 |
| Lifetime eggs | treatment means | quadratic | 78.0 | 163.5 | 1:2.1 | 0.02 |
| | treatment means | thin-plate | 64.5 | 161.5 | 1:2.5 | 0.01 |
| | individuals (95% peeled) | quadratic | 97.5 | 205.0 | 1:2.1 | 0.02 |
| | individuals (95% peeled) | thin-plate | 50.0 | 196.0 | 1:3.9 | 0.06 |
| | individuals (all) | quadratic | 75.0 | 299.0 | 1:4.0 | 0.13 |
| | individuals (all) | thin-plate | 100.5 | 293.5 | 1:2.9 | 0.02 |
| Egg-production rate | treatment means | quadratic | 81.5 | 163.5 | 1:2.0 | 0.13 |
| | treatment means | thin-plate | 81.5 | 163.5 | 1:2.0 | 0.13 |
| | individuals (95% peeled) | quadratic | 102.5 | 205.5 | 1:2.0 | 0.07 |
| | individuals (95% peeled) | thin-plate | 114.0 | 193.5 | 1:1.7 | 0.29 |
| | individuals (all) | quadratic | 141.0 | 284.5 | 1:2.0 | 0.03 |
| | individuals (all) | thin-plate | 141.0 | 284.5 | 1:2.0 | 0.03 |

**Table S9:** 95% confidence regions (CR) for the location of each trait optimum, from the procedure of del Castillo et al. (2022) constrained to the observed intakes (convex hull of individuals): 2,000 coefficient vectors drawn from the sampling distribution of each surface, trimmed to the 95% confidence region of the coefficients, and each maximised exactly over the hull. CR on edge: percentage of CR optima on the hull boundary. Distance to target: distance ($\mu g\,day^{-1}$) between the ING target and the optimum, median [95% range] over bootstrap draws of both. Last two columns: optimum from `OptRegionQuad`, whose domain is a box intersected with an origin-anchored triangle, and the percentage of its CR inside the observed intakes.

| Trait | Surface | Optimum $(P, C)$ | P:C | 95% CR, P:C range | CR on edge (%) | Target in CR | Distance to target | `OptimaRegion` optimum | Inside hull (%) |
|---|---|---|---|---|---|---|---|---|---|
| Lifespan | quadratic | (25, 243) | 1:9.67 | 1:8.00–1:78.27 | 100 | no | 127 [100, 154] | (0, 299) | 0 |
| Lifetime eggs | quadratic | (75, 299) | 1:3.99 | 1:3.55–1:3.99 | 100 | no | 169 [157, 188] | (16, 299) | 0 |
| Egg-production rate | quadratic | (141, 284) | 1:2.01 | 1:2.01–1:2.33 | 100 | no | 165 [153, 183] | (130, 295) | 0 |
| Lifetime eggs | quasi-Poisson | (31, 259) | 1:8.30 | 1:1.34–1:12.62 | 76 | no | 136 [104, 158] | – | – |
| Egg-production rate | quasi-Poisson | (113, 266) | 1:2.35 | 1:1.41–1:4.91 | 32 | no | 144 [102, 176] | – | – |

**Table S10:** Distances between the optima of pairs of traits (full quadratic surfaces, hull-constrained confidence regions): median [95% range] over pairs of draws, and whether the P:C ranges spanned by the two confidence regions overlap (regions on the hull edge are segments, so overlap is assessed on the ratio).

| Comparison | Distance between optima ($\mu g\,day^{-1}$) | P:C ranges overlap |
|---|---:|---|
| Lifespan vs. Lifetime eggs | 72.6 [55.1, 115.2] | no |
| Lifespan vs. Egg-production rate | 122.0 [110.3, 154.3] | no |
| Lifetime eggs vs. Egg-production rate | 67.8 [67.8, 67.8] | no |

**Table S11:** Is feeding organised to maximise a fitness component? Models in which intake maximises a `nutrigon` trait surface net of the ING volume costs (Methods, *Is feeding organised to maximise a fitness component?*), compared with ING. $\log_{10} \lambda_2$ at best: weight of the volume cost at the best fit (6, the upper end of the profile, means constant-volume feeding, in which the trait has no influence). $\Delta$nLL, trait dominant: loss of fit when the trait dominates the objective ($\lambda_2 = 10^{-2}$). LORO: leave-one-rail-out prediction error.

| Objective | $k$ | AICc | $\log_{10} \lambda_2$ at best | $\Delta$nLL, trait dominant | LORO (%) |
|---|---:|---:|---:|---:|---:|
| Maximise Lifespan | 3 | 49.95 | 6.0 | 25.18 | 72.8 |
| Maximise Lifetime eggs | 3 | 49.95 | 6.0 | 26.99 | 72.8 |
| Maximise Egg-production rate | 3 | 49.95 | 6.0 | 27.76 | 72.8 |
| ING, Iso+L1 | 4 | -31.34 | – | – | 13.5 |
| ING, Aniso+L2 | 6 | -34.37 | – | – | 14.0 |
| ING, Aniso+AsymPC+L2+Cap | 9 | -44.24 | – | – | 8.2 |
| Maximise log egg-production rate (interior peak) | 3 | 42.94 | – | 8.76 | – |

**Table S12:** Trait-maximisation test (Table S11) repeated with thin-plate surfaces, evaluated on a fine grid along each rail. The best ING model has AICc $= -44.24$.

| Trait | Surface | nLL at best | AICc | $\log_{10} \lambda_2$ at best | nLL, trait dominant |
|---|---|---:|---:|---:|---:|
| Lifespan | quadratic | 24.41 | 55.82 | 3.0 | 44.97 |
| Lifespan | thin-plate | 24.40 | 55.80 | 2.5 | 44.61 |
| Lifetime eggs | quadratic | 24.41 | 55.82 | 3.0 | 45.90 |
| Lifetime eggs | thin-plate | 24.41 | 55.82 | 3.0 | 47.55 |
| Egg-production rate | quadratic | 24.41 | 55.82 | 3.0 | 47.51 |
| Egg-production rate | thin-plate | 24.41 | 55.82 | 3.0 | 48.55 |

**Table S13:** Curvature matching between regulation and performance: principal axis and anisotropy of the ING regulatory metric and of the negative Hessian of log egg-production rate (the only surface with an interior maximum), both in proportional coordinates around the ING target and normalised to unit trace. Bootstrap: joint bootstrap in which the ING model and the surface were refitted to the same resamples (replicates with an interior peak).

| ING model | Axis, ING (°) | Axis, egg rate (°) | Axis difference (°) | Bootstrap median [95%] | $\omega$, ING | $\omega$, egg rate | Bootstrap median [95%] |
| --- | --- | --- | --- | --- | --- | --- | --- |
| Aniso+L2 | $-9.2$ | 33 | 42.2 | 39.9 [2.54, 87.5] | 0.668 | 0.532 | 0.603 [0.531, 0.772] |
| Aniso+AsymPC+L2+Cap | $-4.8$ | 72.7 | 77.4 | 59.6 [11.1, 87.6] | 0.775 | 0.551 | 0.606 [0.525, 0.752] |

**Table S14:** Model comparison for the caterpillar no-choice arrays, ordered by AICc within species. $k$: parameters, including the residual SD. Linear: the regulated weighted sum $a_P P + a_C C = k$ (anisotropic limit $\omega \to 1$). LOF: likelihood-ratio lack-of-fit test against the saturated model (one mean per food). LORO: root-mean-square error of the predicted mean intake of a held-out food after refitting to the other four. Model codes as in Table 1.

| Species | Model | $k$ | $\Delta$AICc | LOF LR | LOF df | LOF $p$ | LORO (%) |
| --- | --- | --- | --- | --- | --- | --- | --- |
| *H. virescens* | Linear | 3 | 0.00 | 1.64 | 3 | 0.651 | 4.9 |
| | Aniso | 5 | 3.20 | 0.05 | 1 | 0.819 | 1.6 |
| | Saturated (diet means) | 6 | 5.70 | 0.00 | 0 | – | – |
| | Iso+AsymPC | 5 | 9.48 | 6.33 | 1 | 0.012 | 22.7 |
| | Iso+AsymP | 4 | 15.93 | 15.22 | 2 | 0.000 | 23.2 |
| | Iso | 3 | 34.75 | 36.39 | 3 | $< 10^{-4}$ | 25.8 |
| | Iso+AsymC | 4 | 35.98 | 35.28 | 2 | $< 10^{-4}$ | 34.4 |
| *H. subflexa* | Linear | 3 | 0.00 | 0.74 | 3 | 0.863 | 2.8 |
| | Aniso | 5 | 4.18 | 0.23 | 1 | 0.630 | 1.7 |
| | Saturated (diet means) | 6 | 6.44 | 0.00 | 0 | – | – |
| | Iso+AsymPC | 5 | 11.32 | 7.36 | 1 | 0.007 | 22.9 |
| | Iso+AsymC | 4 | 20.05 | 18.49 | 2 | $< 10^{-4}$ | 24.8 |
| | Iso | 3 | 48.53 | 49.27 | 3 | $< 10^{-4}$ | 29.7 |
| | Iso+AsymP | 4 | 50.24 | 48.68 | 2 | $< 10^{-4}$ | 37.0 |
| *H. subflexa* $\times$ *virescens* | Iso+AsymPC | 5 | 0.00 | 1.77 | 1 | 0.183 | 46.9 |
| | Saturated (diet means) | 6 | 0.70 | 0.00 | 0 | – | – |
| | Linear | 3 | 1.49 | 7.94 | 3 | 0.047 | 23.7 |
| | Aniso | 5 | 6.17 | 7.94 | 1 | 0.005 | 27.1 |
| | Iso+AsymC | 4 | 19.03 | 23.18 | 2 | $< 10^{-4}$ | 62.2 |
| | Iso+AsymP | 4 | 22.15 | 26.30 | 2 | $< 10^{-4}$ | 63.5 |
| | Iso | 3 | 26.86 | 33.31 | 3 | $< 10^{-4}$ | 59.5 |
| *S. littoralis* | Linear | 3 | 0.00 | 1.21 | 3 | 0.751 | 4.4 |
| | Aniso | 5 | 4.68 | 1.21 | 1 | 0.272 | 4.4 |
| | Saturated (diet means) | 6 | 5.95 | 0.00 | 0 | – | – |
| | Iso+AsymPC | 5 | 9.01 | 5.54 | 1 | 0.019 | 27.9 |
| | Iso+AsymP | 4 | 32.76 | 31.67 | 2 | $< 10^{-4}$ | 37.8 |
| | Iso+AsymC | 4 | 36.64 | 35.55 | 2 | $< 10^{-4}$ | 43.9 |
| | Iso | 3 | 44.01 | 45.22 | 3 | $< 10^{-4}$ | 37.1 |
| *S. exempta* | Linear | 3 | 0.00 | 3.21 | 3 | 0.361 | 6.0 |
| | Iso+AsymPC | 5 | 2.66 | 1.47 | 1 | 0.225 | 13.4 |
| | Saturated (diet means) | 6 | 3.45 | 0.00 | 0 | – | – |
| | Aniso | 5 | 3.90 | 2.72 | 1 | 0.099 | 7.2 |
| | Iso+AsymC | 4 | 8.32 | 9.35 | 2 | 0.009 | 21.6 |
| | Iso+AsymP | 4 | 44.92 | 45.96 | 2 | $< 10^{-4}$ | 37.9 |
| | Iso | 3 | 47.06 | 50.27 | 3 | $< 10^{-4}$ | 34.0 |

**Table S15:** Out-of-sample prediction of the choice experiment of Lee et al. (2008) from the best model fitted to the no-choice array (only the appetite scale $\rho$ estimated), using individual intakes cumulated over different intervals. The main text uses days 0–6, the interval of the no-choice intakes and of Fig. 3 of Lee et al. (2008). Flies: number with a record at the end of the interval (224 flies were set up).

| Days | Volume cost and capacity | Flies | Observed C:P (sucrose 180) | Predicted C:P (sucrose 180) | $\rho$ | $r$ (log C:P) | RMSE (log C:P) |
| --- | --- | --- | --- | --- | --- | --- | --- |
| 0–3 | shared | 191 | 3.20 | 1.57 | 0.52 | 0.56 | 0.60 |
| 0–3 | food-specific | 191 | 3.20 | 1.75 | 0.62 | 0.84 | 0.40 |
| 0–6 | shared | 188 | 3.51 | 1.57 | 0.49 | 0.60 | 0.62 |
| 0–6 | food-specific | 188 | 3.51 | 1.71 | 0.58 | 0.85 | 0.47 |
| 0–9 | shared | 171 | 4.07 | 1.57 | 0.51 | 0.61 | 0.73 |
| 0–9 | food-specific | 171 | 4.07 | 1.77 | 0.63 | 0.84 | 0.54 |
| 0–12 | shared | 149 | 4.36 | 1.58 | 0.61 | 0.64 | 0.81 |
| 0–12 | food-specific | 149 | 4.36 | 1.79 | 0.66 | 0.81 | 0.57 |

**Table S16:** Profile-likelihood and bootstrap intervals for the components of the best model (Aniso+AsymPC+L2+Cap) fitted to the no-choice data of Lee et al. (2008). Profiles re-estimate all other parameters at each fixed value; the interval is where the log likelihood is within 1.92 of its maximum. An open bound ($<$ or $>$) means that the profile had not dropped by 1.92 at the edge of the grid. Symmetry excluded: whether the interval for the excess:deficit weight excludes 1 (equal penalties for excess and deficit).

| Parameter | Estimate | 95% profile interval | 95% bootstrap interval | Symmetry excluded |
| --- | --- | --- | --- | --- |
| Protein excess:deficit weight $e^{2\eta_P}$ | 0.0808 | [0.0305, 0.250] | [0.0265, 0.204] | yes ($< 1$) |
| Carbohydrate excess:deficit weight $e^{2\eta_C}$ | 3.67 | [1.89, 19.5] | [1.71, 96.3] | yes ($> 1$) |
| Metric parameter $a$ | 0.609 | [0.485, 0.776] | [0.387, 0.878] | |
| Metric parameter $b$ | -0.102 | [-0.147, -0.0570] | [-0.186, -0.0175] | |
| Quadratic volume cost $\lambda_2$ | 0.0422 | [0.0355, 0.0509] | [0.0350, 0.0498] | |
| Capacity $V_{\max}$ ($\mu$L day$^{-1}$) | 1.75 | [1.64, 1.87] | [1.66, 1.92] | |

**Table S17:** Recovery of the target ratio when the true regulatory loss is not quadratic. Data were simulated on the design of Lee et al. (2008) from the target (C:P 1.57), metric, excess–deficit weights, volume cost, capacity and noise of the best model, with the loss replaced as indicated, and fitted with three ING models that assume a quadratic loss. Each non-quadratic loss was scaled, and its target magnitude (not ratio) adjusted, by least squares on the observed treatment means. Array change: root-mean-square difference between the noise-free array and that of the quadratic loss. RMSE vs data: root-mean-square difference on the log scale between the noise-free array and the observed treatment means. Within 1.32–1.89: percentage of estimates inside the 95% interval of the empirical estimate. C:P $< 3$: percentage of estimates below 3, well below the self-selected ratio (3.5). Best model selected: percentage of data sets in which the best model had the lowest AICc of the three.

| True regulatory loss | Array change (%) | RMSE vs data | Data sets | C:P, best model median [95%] | C:P, Aniso+L2 | C:P, Iso+L1 | Within 1.32–1.89 (%) | C:P $< 3$ (%) | Best model selected (%) |
|---|---|---|---|---|---|---|---|---|---|
| Quadratic (reference) | 0.00 | 0.062 | 100 | 1.60 [1.29, 1.89] | 1.36 [0.94, 1.60] | 1.53 [1.40, 1.66] | 93 | 100 | 97 |
| Power 1 (linear in distance) | 7.40 | 0.094 | 100 | 1.16 [0.97, 1.35] | 1.09 [0.59, 1.37] | 1.29 [1.19, 1.43] | 4 | 100 | 100 |
| Power 3 (light tails) | 7.10 | 0.093 | 100 | 1.85 [0.97, 2.29] | 1.57 [1.09, 1.83] | 1.77 [1.65, 1.93] | 46 | 100 | 62 |
| Huber (quadratic core, linear tails) | 4.00 | 0.075 | 100 | 1.34 [1.12, 1.58] | 1.15 [0.68, 1.39] | 1.41 [1.30, 1.55] | 60 | 100 | 99 |
| Box–Cox deviations, $\beta = 0.5$ | 15.30 | 0.161 | 100 | 2.00 [1.51, 2.41] | 1.39 [0.53, 1.71] | 1.56 [1.43, 1.69] | 42 | 100 | 100 |
| LINEX (exponential tails) | 8.30 | 0.098 | 100 | 1.50 [0.99, 1.75] | 1.18 [0.61, 1.57] | 1.61 [1.50, 1.70] | 80 | 100 | 51 |

**Table S18:** Fitness-based objectives with nutrient-specific costs compared with ING on the no-choice array of Lee et al. (2008). Each objective is $-W(\mathbf{x})$ (a fitted performance surface, in trait standard deviations) plus a volume cost $\lambda_1 V + \lambda_2 V^2$, optionally with linear and quadratic costs for each nutrient and an intake capacity; the last two rows without a trait contain the costs only. LORO, LOCO: prediction error of treatment-mean intake for held-out rails and concentrations, with the performance surface refitted to the training flies in every fold. Implied target: the minimiser of the nutrient part of the objective (trait surface and nutrient costs), where it is a minimum; for ING, the latent target. Likelihood-ratio statistics for adding the trait surface to the costs: lifespan 0.0 (without capacity) and 0.0 (with capacity); lifetime eggs 0.0 (without capacity) and 0.0 (with capacity); egg-production rate 0.4 (without capacity) and 0.0 (with capacity) (values within optimisation tolerance of zero are shown as 0.0). With a performance surface, nutrient costs and an intake capacity, the objective is a constrained version of symmetric anisotropic ING with linear and quadratic volume costs and a capacity (Aniso+L12+Cap), and it reached the same likelihood.

| Objective | $k$ | AICc | $\Delta$AICc | LORO (%) | LOCO (%) | Implied target C:P |
|---|---|---|---|---|---|---|
| ING Aniso+AsymPC+L2+Cap | 9 | -44.2 | 0.0 | 8.2 | 12.9 | 1.57 |
| E + capacity | 7 | -35.1 | 9.1 | 12.8 | 17.3 | 1.20 |
| nutrient and volume costs only | 6 | -34.0 | 10.2 | 14.6 | 16.4 | 1.06 |
| ING Aniso+L12+Cap | 8 | -31.2 | 13.1 | 13.2 | 17.8 | 1.18 |
| C + capacity (lifetime eggs) | 8 | -31.2 | 13.1 | 12.8 | 17.3 | 1.17 |
| C + capacity (lifespan) | 8 | -31.2 | 13.1 | 13.0 | 17.6 | 1.15 |
| C + capacity (egg-production rate) | 8 | -31.2 | 13.1 | 12.6 | 17.4 | 1.23 |
| ING Aniso+L12 | 7 | -30.9 | 13.4 | 16.2 | 17.1 | 1.33 |
| B + quadratic nutrient costs (egg-production rate) | 7 | -30.8 | 13.4 | 15.8 | 16.5 | 1.29 |
| B + quadratic nutrient costs (lifetime eggs) | 7 | -30.4 | 13.8 | 14.7 | 16.4 | 1.05 |
| B + quadratic nutrient costs (lifespan) | 7 | -30.4 | 13.9 | 14.6 | 16.4 | 1.05 |
| A + linear nutrient costs (lifespan) | 5 | 6.8 | 51.1 | 29.9 | 4530.7 | – |
| trait + volume cost (lifespan) | 3 | 49.9 | 94.2 | 72.8 | 90.3 | – |
| trait + volume cost (lifetime eggs) | 3 | 49.9 | 94.2 | 72.8 | 90.3 | – |
| trait + volume cost (egg-production rate) | 3 | 49.9 | 94.2 | 72.8 | 90.3 | – |
| A + linear nutrient costs (lifetime eggs) | 5 | 82.4 | 126.6 | 29.8 | 4540.5 | – |
| A + linear nutrient costs (egg-production rate) | 5 | 116.2 | 160.4 | 343.1 | 202.7 | – |

**Table S19:** Prediction of the nine choice treatments from models fitted to the no-choice array only, with volume cost and capacity shared between the two foods (shared) or applied to each food separately (per food). Prospective: no parameter is informed by the choice data (appetite scale $\rho = 1$). Calibrated: the target is rescaled by a single appetite scale $\rho$ fitted to the choice amounts, which also changes the predicted ratios. $\Delta$AICc: no-choice fit (Table 1); $r$ and RMSE: correlation and root-mean-square error between observed and predicted log(C:P); $\text{C:P}_{180}$: mean predicted C:P at sucrose 180 $\text{g}\,\text{L}^{-1}$ (observed 3.51). Models within 10 AICc units of the best, plus representative architectures. Model codes: Iso/Aniso, isotropic or anisotropic regulation; AsymP, AsymC, AsymPC, excess–deficit asymmetry in protein, carbohydrate or both; L1, L2, L12, linear, quadratic or both volume costs; NoAcq, no acquisition cost; Cap, intake capacity.

| Model | $\Delta$AICc | $r$ shared $\rho = 1$ | RMSE shared $\rho = 1$ | $r$ per food $\rho = 1$ | RMSE per food $\rho = 1$ | $\text{C:P}_{180}$ per food $\rho = 1$ | fitted $\rho$ | $r$ shared fitted $\rho$ | RMSE shared fitted $\rho$ | $r$ per food fitted $\rho$ | RMSE per food fitted $\rho$ | $\text{C:P}_{180}$ per food fitted $\rho$ |
|---|---|---|---|---|---|---|---|---|---|---|---|---|
| Aniso+AsymPC+L2+Cap | 0.00 | 0.69 | 0.93 | 0.80 | 0.40 | 2.09 | 0.49 | 0.60 | 0.62 | 0.85 | 0.47 | 1.71 |
| Aniso+AsymPC+L12+Cap | 3.29 | 0.53 | 1.15 | 0.78 | 0.35 | 2.26 | 0.50 | 0.37 | 0.75 | 0.70 | 0.47 | 1.71 |
| Aniso+AsymC+L2+Cap | 3.94 | 0.65 | 1.05 | 0.76 | 0.45 | 2.00 | 0.45 | 0.56 | 0.71 | 0.77 | 0.54 | 1.56 |
| Aniso+AsymPC+L12 | 4.46 | 0.32 | 1.23 | 0.78 | 0.34 | 2.28 | 0.49 | 0.24 | 0.80 | 0.55 | 0.48 | 1.70 |
| Aniso+AsymPC+L2 | 7.02 | 0.83 | 0.78 | 0.83 | 0.38 | 2.11 | 0.55 | 0.74 | 0.59 | 0.83 | 0.45 | 1.77 |
| Aniso+AsymC+L12+Cap | 7.47 | 0.52 | 1.25 | 0.74 | 0.39 | 2.15 | 0.45 | 0.32 | 0.83 | 0.60 | 0.52 | 1.58 |
| Aniso+AsymP+L2 | 7.99 | 0.80 | 0.68 | 0.79 | 0.36 | 2.19 | 0.59 | 0.81 | 0.52 | 0.78 | 0.45 | 1.79 |
| Aniso+AsymP+L1+Cap | 8.05 | 0.81 | 0.45 | 0.86 | 0.38 | 2.20 | 0.59 | 0.83 | 0.40 | 0.88 | 0.42 | 1.88 |
| Aniso+AsymP+L2+Cap | 8.57 | 0.80 | 0.74 | 0.77 | 0.40 | 2.06 | 0.56 | 0.72 | 0.60 | 0.79 | 0.48 | 1.67 |
| Aniso+AsymC+L12 | 8.77 | 0.35 | 1.30 | 0.74 | 0.38 | 2.18 | 0.45 | 0.20 | 0.85 | 0.47 | 0.52 | 1.58 |
| Aniso+L2+Cap | 9.53 | 0.57 | 1.23 | 0.62 | 0.69 | 1.54 | 0.60 | 0.70 | 1.16 | 0.58 | 0.78 | 1.22 |
| Aniso+L1+Cap | 9.76 | 0.81 | 0.60 | 0.84 | 0.49 | 2.03 | 0.57 | 0.81 | 0.50 | 0.86 | 0.50 | 1.66 |
| Aniso+L2 | 9.87 | 0.81 | 0.72 | 0.75 | 0.40 | 2.13 | 0.57 | 0.81 | 0.59 | 0.74 | 0.50 | 1.64 |
| Iso+L1 | 12.90 | 0.75 | 0.67 | 0.75 | 0.67 | 5.35 | 0.64 | 0.80 | 0.38 | 0.80 | 0.38 | 2.17 |

**Table S20:** Performance surfaces fitted with `nutrigon` to individual flies (full quadratic, as in Lee et al., 2008; quasi-Poisson with log link as a sensitivity analysis for the egg traits). Optima are closed-form stationary points when these are maxima inside the intake domain, and otherwise the highest point of the top-5% peak region. $\theta$: angle from the protein axis ($\text{P:C} = 1 : \tan\theta$). Edge distance: distance of the optimum to the boundary of the intake domain ($\text{µg}\,\text{day}^{-1}$).

| Trait | Surface | Shape | $P_{\text{opt}}$ | $C_{\text{opt}}$ | $\theta$ (°) | P:C | Peak region $\theta$ (°) | Peak region P:C | Edge distance |
|---|---|---|---|---|---|---|---|---|---|
| Lifespan | quadratic | saddle | 26.9 | 247.4 | 83.8 | 1:9.21 | 79.5–89.4 | 1:5.38–1:95.87 | 0.06 |
| Lifetime eggs | quadratic | saddle | 75.4 | 298.5 | 75.8 | 1:3.96 | 64.9–81.2 | 1:2.14–1:6.43 | 0.58 |
| Egg-production rate | quadratic | saddle | 140.0 | 284.0 | 63.8 | 1:2.03 | 59.0–73.6 | 1:1.66–1:3.39 | 0.72 |
| Lifetime eggs | quasi-Poisson | peak | 31.7 | 260.0 | 83.0 | 1:8.20 | 74.8–84.2 | 1:3.69–1:9.86 | 0.11 |
| Egg-production rate | quasi-Poisson | peak | 113.3 | 266.0 | 66.9 | 1:2.35 | 62.9–70.9 | 1:1.95–1:2.89 | 24.12 |

**Table S21:** Angular separation between the latent intake target of the best ING model ($\theta = 57.4^\circ$, P:C 1:1.57) and each trait optimum (full quadratic surfaces), with 95% intervals from a joint stratified bootstrap (flies resampled within treatments; ING and `nutrigon` refitted on each resample; $B = 200$).

| Optimum | $\theta$ ($^\circ$) | P:C | Separation from target ($^\circ$) |
| --- | ---: | ---: | ---: |
| Lifespan | 83.8 | 1:9.21 | 26.4 [20.7, 33.5] |
| Lifetime eggs | 75.8 | 1:3.96 | 18.4 [6.0, 25.7] |
| Egg-production rate | 63.8 | 1:2.03 | 6.3 [1.4, 18.3] |
| Self-selected (choice, sucrose 180 g $L^{-1}$) | 74.1 | 1:3.51 | 16.6 |

**Table S1.1:** Evolutes estimated by smoothing the no-choice array (cubic spline in the angle of each rail) recover the true evolute poorly. Error: median distance from the true centre of curvature, in percent of |mu|; sign flips: percentage of points whose radius of curvature has the wrong sign; radius 3x: percentage of points with radius more than three times the true value. Noise: none, within-treatment sampling error, or total (sampling plus treatment-level) error of the Lee et al. data.

| F_gL | noise | noise_sd_log | spline_df | median_error_pct_mu | sign_flip_pct | radius_3x_pct |
| --- | --- | ---: | ---: | ---: | ---: | ---: |
| 45 | none | 0.0 | 3 | 65.4 | 0.0 | 14.8 |
| 45 | none | 0.0 | 4 | 26.8 | 0.0 | 3.3 |
| 45 | none | 0.0 | 5 | 12.9 | 0.0 | 1.6 |
| 45 | none | 0.0 | 6 | 5.8 | 0.0 | 1.6 |
| 45 | sampling | 0.1 | 3 | 67.6 | 0.1 | 14.9 |
| 45 | sampling | 0.1 | 4 | 72.1 | 8.5 | 14.6 |
| 45 | sampling | 0.1 | 5 | 105.1 | 19.2 | 14.7 |
| 45 | sampling | 0.1 | 6 | 117.6 | 28.0 | 13.7 |
| 45 | total | 0.1 | 3 | 83.4 | 2.4 | 18.8 |
| 45 | total | 0.1 | 4 | 109.6 | 16.9 | 17.3 |
| 45 | total | 0.1 | 5 | 128.7 | 27.9 | 14.2 |
| 45 | total | 0.1 | 6 | 132.9 | 34.3 | 12.5 |
| 90 | none | 0.0 | 3 | 40.4 | 0.0 | 0.0 |
| 90 | none | 0.0 | 4 | 18.0 | 0.0 | 0.0 |
| 90 | none | 0.0 | 5 | 5.6 | 0.0 | 0.0 |
| 90 | none | 0.0 | 6 | 3.6 | 0.0 | 0.0 |
| 90 | sampling | 0.1 | 3 | 39.5 | 0.0 | 0.1 |
| 90 | sampling | 0.1 | 4 | 33.2 | 3.4 | 4.0 |
| 90 | sampling | 0.1 | 5 | 50.1 | 11.1 | 10.4 |
| 90 | sampling | 0.1 | 6 | 61.0 | 17.6 | 13.9 |
| 90 | total | 0.1 | 3 | 41.4 | 0.2 | 1.9 |
| 90 | total | 0.1 | 4 | 50.9 | 9.2 | 9.3 |
| 90 | total | 0.1 | 5 | 74.0 | 20.2 | 14.0 |
| 90 | total | 0.1 | 6 | 81.8 | 28.2 | 15.3 |
| 180 | none | 0.0 | 3 | 35.2 | 0.0 | 0.0 |
| 180 | none | 0.0 | 4 | 17.1 | 0.0 | 0.0 |
| 180 | none | 0.0 | 5 | 6.1 | 0.0 | 0.0 |
| 180 | none | 0.0 | 6 | 3.7 | 0.0 | 0.0 |
| 180 | sampling | 0.1 | 3 | 34.4 | 0.0 | 0.0 |
| 180 | sampling | 0.1 | 4 | 25.2 | 2.4 | 3.2 |
| 180 | sampling | 0.1 | 5 | 37.8 | 7.4 | 8.6 |
| 180 | sampling | 0.1 | 6 | 47.8 | 13.4 | 12.7 |
| 180 | total | 0.1 | 3 | 35.5 | 0.1 | 0.5 |
| 180 | total | 0.1 | 4 | 37.3 | 6.3 | 6.8 |
| 180 | total | 0.1 | 5 | 57.9 | 15.0 | 12.9 |

*(continued)*

| F_gL | noise | noise_sd_log | spline_df | median_error_pct_mu | sign_flip_pct | radius_3x_pct |
| --- | --- | ---: | ---: | ---: | ---: | ---: |
| 180 | total | 0.1 | 6 | 69.3 | 23.3 | 15.0 |
| 360 | none | 0.0 | 3 | 34.5 | 0.0 | 0.0 |
| 360 | none | 0.0 | 4 | 16.6 | 0.0 | 0.0 |
| 360 | none | 0.0 | 5 | 6.6 | 0.0 | 0.0 |
| 360 | none | 0.0 | 6 | 3.8 | 0.0 | 0.0 |
| 360 | sampling | 0.1 | 3 | 33.8 | 0.0 | 0.0 |
| 360 | sampling | 0.1 | 4 | 24.8 | 1.8 | 2.5 |
| 360 | sampling | 0.1 | 5 | 34.5 | 7.1 | 7.6 |
| 360 | sampling | 0.1 | 6 | 46.3 | 11.9 | 12.4 |
| 360 | total | 0.1 | 3 | 34.6 | 0.1 | 0.2 |
| 360 | total | 0.1 | 4 | 35.8 | 5.9 | 6.0 |
| 360 | total | 0.1 | 5 | 56.7 | 15.1 | 12.5 |
| 360 | total | 0.1 | 6 | 67.0 | 22.2 | 15.5 |

**Table S2.1:** Slope jump of the objective where a rail crosses a target coordinate: numerical value against Eq. S3, for the best model at each rail and concentration. Upward jumps allow corner solutions; downward jumps allow abrupt switches.

| F_gL | rail_PC | crossing | jump_numeric | jump_formula | relative_error | kink |
| --- | ---: | ---: | ---: | ---: | ---: | --- |
| 360 | 0.05 | P | 8.464e-04 | 8.464e-04 | 1.0e-08 | convex (corner possible) |
| 360 | 0.05 | C | 5.655e-04 | 5.655e-04 | 3.2e-11 | convex (corner possible) |
| 360 | 0.18 | P | 5.842e-04 | 5.842e-04 | 1.6e-09 | convex (corner possible) |
| 360 | 0.18 | C | 3.903e-04 | 3.903e-04 | 7.4e-13 | convex (corner possible) |
| 360 | 0.32 | P | 3.654e-04 | 3.654e-04 | 1.3e-10 | convex (corner possible) |
| 360 | 0.32 | C | 2.441e-04 | 2.441e-04 | 2.3e-11 | convex (corner possible) |
| 360 | 0.47 | P | 1.742e-04 | 1.742e-04 | 9.3e-11 | convex (corner possible) |
| 360 | 0.47 | C | 1.164e-04 | 1.164e-04 | 9.5e-11 | convex (corner possible) |
| 360 | 0.64 | P | 1.489e-07 | 1.489e-07 | 2.9e-09 | convex (corner possible) |
| 360 | 0.64 | C | 9.949e-08 | 9.949e-08 | 1.5e-08 | convex (corner possible) |
| 360 | 0.84 | P | -8.565e-05 | -8.565e-05 | 2.4e-11 | concave (switch possible) |
| 360 | 0.84 | C | -3.117e-05 | -3.117e-05 | 2.2e-11 | concave (switch possible) |
| 360 | 1.09 | P | -1.694e-04 | -1.694e-04 | 1.7e-11 | concave (switch possible) |
| 360 | 1.09 | C | -6.166e-05 | -6.166e-05 | 4.2e-11 | concave (switch possible) |
| 360 | 1.42 | P | -2.541e-04 | -2.541e-04 | 3.7e-11 | concave (switch possible) |
| 360 | 1.42 | C | -9.249e-05 | -9.249e-05 | 6.9e-11 | concave (switch possible) |
| 360 | 1.90 | P | -3.427e-04 | -3.427e-04 | 2.4e-11 | concave (switch possible) |
| 360 | 1.90 | C | -1.247e-04 | -1.247e-04 | 1.3e-10 | concave (switch possible) |

**Table S2.2:** Corner solutions (one nutrient held exactly at its target over a run of rails) and abrupt switches predicted by the best model, from a dense set of rails at each food concentration.

| F_gL | feature | n_rails | PC_from | PC_to |
| --- | --- | ---: | ---: | ---: |
| 45 | at intake capacity (V = 1.75 uL/day) | 1656 | 1:0.51 | 1:5.01 |
| 90 | at intake capacity (V = 1.75 uL/day) | 1569 | 1:0.60 | 1:5.65 |
| 180 | corner: carbohydrate held at target | 73 | 1:9.83 | 1:16.06 |
| 180 | corner: carbohydrate held at target | 9 | 1:1.80 | 1:1.82 |
| 360 | corner: carbohydrate held at target | 65 | 1:12.71 | 1:22.86 |
| 360 | corner: carbohydrate held at target | 2 | 1:1.62 | 1:1.62 |
| 360 | switch: jump of 1.10 ug (median step 0.086) | – | 1:1.38 | 1:1.38 |

**Table S3.1:** Out-of-sample prediction of three choice experiments from the best ING model fitted to the no-choice array of Lee et al. (2008), with only the appetite scale $\rho$ estimated, and two one-parameter explanations of the carbohydrate bias fitted to each choice data set: a reward $\gamma$ per µL of a pure-sucrose food, and a volume limit on the protein-richer food. AICc from the squared errors of log protein and log carbohydrate intake. Ranges of C:P are over treatments. In Morimoto and Wigby (2016) no pure-sucrose food was offered, and the flies drank about 2.5 times the volume of Lee's flies, beyond the capacity estimated from the Lee data, so the full prediction is not transferable there (see text).

| Data set | Treatments | Observed C:P | Predicted C:P | $\rho$ | AICc (prediction) | AICc (+ sucrose reward) | AICc (+ protein-food limit) | $\gamma$ | Limit (µL $day^{-1}$) |
| --- | ---: | ---: | ---: | ---: | ---: | ---: | ---: | ---: | ---: |
| Lee et al. 2008, females | 9 | 0.96–3.99 | 0.78–1.66 | 0.49 | -27.6 | -36.0 | -30.8 | 0.26 | 1.22 |
| Jensen et al. 2015, males | 5 | 2.82–5.66 | 1.52–2.00 | 0.46 | -10.1 | -22.0 | -34.8 | 3.76 | 0.18 |
| Jensen et al. 2015, females | 5 | 2.94–5.47 | 1.44–2.00 | 0.81 | -9.7 | -16.4 | -37.9 | 1.98 | 0.33 |
| Morimoto & Wigby 2016, males | 3 | 1.49–1.74 | 0.33–1.28 | 1.28 | 2.8 | 7.8 | 7.0 | 0.16 | 0.94 |

**Table S3.2:** ING fitted to the no-choice array of Jensen et al. (2015) (28 holidic diets, treatment means and standard errors of each sex): the five lowest-AICc models of the 64 for each sex. Last two columns: profile negative log-likelihood of the best model at a target C:P of 1.57 (the latent target of the Lee flies) and 4 (the self-selected ratio), relative to its minimum. Model codes as in Table 1 of the main text.

| Sex | Model | $k$ | $\Delta$AICc | Target C:P | $\omega$ | $V_{\mathrm{max}}$ ($\mathrm{µL\,day^{-1}}$) | $\Delta$nLL at C:P 1.57 | $\Delta$nLL at C:P 4 |
|---|---|---|---|---|---|---|---|---|
| Females | Aniso+AsymC+L2+Cap | 8 | 0.00 | 0.67 | 0.68 | 1.02 | 6.5 | 8.6 |
| | Aniso+AsymC+L1+Cap | 8 | 2.14 | 0.49 | 0.77 | 1.00 | | |
| | Aniso+AsymC+L12 | 8 | 3.56 | 1.74 | 0.94 | – | | |
| | Iso+AsymC+L12 | 6 | 4.10 | 0.00 | 0.50 | – | | |
| | Aniso+AsymPC+L2+Cap | 9 | 4.15 | 0.65 | 0.68 | 1.02 | | |
| Males | Iso+L12+Cap | 6 | 0.00 | 0.38 | 0.50 | 0.96 | 32.1 | 50.7 |
| | Iso+Cap | 4 | 0.93 | 0.47 | 0.50 | 0.97 | | |
| | Iso+AsymC+L12+Cap | 7 | 1.51 | 0.23 | 0.50 | 0.97 | | |
| | Iso+L2+Cap | 5 | 3.29 | 0.47 | 0.50 | 0.97 | | |
| | Iso+AsymC+Cap | 5 | 3.42 | 0.50 | 0.50 | 0.97 | | |

**Table S3.3:** The *Heliothis* hybrid (*H. subflexa* female × *H. virescens* male) and its parents, analysed with the models of the main text (Table 3, Table S14). $\Delta$AICc linear rule: AICc of the linear rule $a_P P + a_C C = k$ relative to the lowest-AICc model. LOF: lack of fit of the linear rule against one mean per food; LORO: error of the predicted mean intake on a held-out food. $w$: relative weight of protein in the regulated sum. Choice deviation: excess of the regulated sum in the choice treatment over the no-choice line. Choice P:C: geometric mean ratio selected in the choice treatment. Hybrid relative to its parents (ratio of $w$): 2.45 [1.79, 3.60] times *H. virescens* and 0.86 [0.61, 1.29] times *H. subflexa*; position on the log scale between *H. virescens* (0) and *H. subflexa* (1): 0.86 [0.53, 1.26]. Brackets: 95% bootstrap intervals (larvae resampled within treatments).

| Genotype | $n$ | Lowest AICc | $\Delta$AICc linear rule | LOF $p$ (linear) | LORO (%) (linear) | $w = a_P/a_C$ | Choice deviation (%) | Choice P:C |
|---|---|---|---|---|---|---|---|---|
| *H. virescens* | 53 | Linear | 0.0 | 0.651 | 4.9 | 0.63 [0.56, 0.70] | 20 [8, 31] | 1.48 |
| *H. subflexa* | 59 | Linear | 0.0 | 0.863 | 2.8 | 1.79 [1.57, 2.03] | 9 [3, 16] | 0.92 |
| hybrid | 60 | Iso+AsymPC | 1.5 | 0.047 | 23.7 | 1.54 [1.11, 2.15] | 9 [−8, 28] | 1.34 |

### References


C Ruth Archer, Matthew R Carey, Charles E Grant, Clarissa House, Amy Molotoks, Enrique del Castillo, Zeya Wagner, and John Hunt. Sex-specific nutritional requirements of mating in insects with contrasting mating systems. *Animal Behaviour*, page 123423, 2025.

Sara Arganda, Sofia Bouchebti, Sepideh Bazazi, Sophie Le Hesran, Camille Puga, Gérard Latil, Stephen J Simpson, and Audrey Dussutour. Parsing the life-shortening effects of dietary protein: effects of individual amino acids. *Proceedings of the Royal Society B: Biological Sciences*, 284(1846):20162052, 2017.

Spencer T. Behmer. Insect herbivore nutrient regulation. *Annual Review of Entomology*, 54:165–187, 2009. doi: 10.1146/annurev.ento.54.110807.090537.

George E. P. Box and David R. Cox. An analysis of transformations. *Journal of the Royal Statistical Society: Series B*, 26:211–252, 1964.

Kenneth P. Burnham and David R. Anderson. *Model Selection and Multimodel Inference: A Practical Information-Theoretic Approach*. Springer, New York, 2nd edition, 2002.

Ken Cheng, Stephen J. Simpson, and David Raubenheimer. A geometry of regulatory scaling. *The American Naturalist*, 172(5):681–693, 2008. doi: 10.1086/591686.

Enrique del Castillo, Peng Chen, Adam Meyers, John Hunt, and James Rapkin. Confidence regions for the location of response surface optima: the R package OptimaRegion. *Communications in Statistics – Simulation and Computation*, 51:7074–7094, 2022. doi: 10.1080/03610918.2020.1823412.

Enrique del Castillo, Peng Chen, Adam Meyers, John Hunt, and James Rapkin. *OptimaRegion: Confidence Regions for Optima of Response Surfaces*, 2023. R package version 1.2.

Bradley Efron and Robert J. Tibshirani. *An Introduction to the Bootstrap*. Chapman and Hall, New York, 1993.

Kim Jensen, Colin McClure, Nicholas K. Priest, and John Hunt. Sex-specific effects of protein and carbohydrate intake on reproduction but not lifespan in *Drosophila melanogaster*. *Aging Cell*, 14:605–615, 2015.

Kwang Pum Lee, Spencer T. Behmer, Stephen J. Simpson, and David Raubenheimer. A geometric analysis of nutrient regulation in the generalist caterpillar *Spodoptera littoralis* (boisduval). *Journal of Insect Physiology*, 48:655–665, 2002.

Kwang Pum Lee, David Raubenheimer, Spencer T. Behmer, and Stephen J. Simpson. A correlation between macronutrient balancing and insect host-plant range: evidence from the specialist caterpillar *Spodoptera exempta* (walker). *Journal of Insect Physiology*, 49:1161–1171, 2003.

Kwang Pum Lee, Spencer T. Behmer, and Stephen J. Simpson. Nutrient regulation in relation to diet breadth: a comparison of *Heliothis* sister species and a hybrid. *Journal of Experimental Biology*, 209:2076–2084, 2006. doi: 10.1242/jeb.02253.

Kwang Pum Lee, Stephen J. Simpson, Fiona J. Clissold, Robert Brooks, J. William O. Ballard, Phil W. Taylor, Nazaneen Soran, and David Raubenheimer. Lifespan and reproduction in *Drosophila*: new insights from nutritional geometry. *Proceedings of the National Academy of Sciences USA*, 105:2498–2503, 2008.

Colin Lynch, Kaitlin Baudier, Douglas Montgomery, and Meghan Barrett. Minimizing inferential bias in the theory and design of nutritional experiments through the application of the equilateral mixture triangle. *bioRxiv*, 2025. doi: 10.64898/2025.12.06.692245. Preprint.

Andrew W McCracken, Nicola White, Jola Tanianis-Hughes, Elena Rosca, Thomas Gill, Libby McKinney, Stephen J Simpson, Klaus Reinhardt, Marko Brankatschk, Matthew DW Piper, et al. Mating-dependent lifespan cost of sterol depletion in male drosophila melanogaster. *Proceedings of the National Academy of Sciences*, 123(23):e2533735123, 2026.

Juliano Morimoto. Nutritional trade-offs in drosophila melanogaster. *Biology*, 14(4):384, 2025.

Juliano Morimoto. *nutrigon: Angular Separation Between Nutritional Optima*, 2026. URL https://github.com/jmor2753/nutrigon. R package version 0.1.0.

Juliano Morimoto and Mathieu Lihoreau. Quantifying nutritional trade-offs across multidimensional performance landscapes. *The American Naturalist*, 193:E168–E181, 2019. doi: 10.1086/701898.

Juliano Morimoto and Stuart Wigby. Differential effects of male nutrient balance on pre- and post-copulatory traits, and consequences for female reproduction in *Drosophila melanogaster*. *Scientific Reports*, 6:27673, 2016. doi: 10.1038/srep27673.

Juliano Morimoto, Pedro Conceição, Christen Mirth, and Mathieu Lihoreau. Nutrigonometry I: using right-angle triangles to quantify nutritional trade-offs in performance landscapes. *The American Naturalist*, 201(5), 2023. doi: 10.1086/723599.

John A. Nelder and Roger Mead. A simplex method for function minimization. *The Computer Journal*, 7:308–313, 1965.

R Core Team. *R: A Language and Environment for Statistical Computing*. Vienna, Austria, 2024.

James Rapkin, C Ruth Archer, Charles E Grant, Kim Jensen, Clarissa M House, Alastair J Wilson, and John Hunt. Little evidence for intralocus sexual conflict over the optimal intake of nutrients for life span and reproduction in the black field cricket teleogryllus commodus. *Evolution*, 71(9):2159–2177, 2017.

James Rapkin, Kim Jensen, C Ruth Archer, Clarissa M House, Scott K Sakaluk, Enrique Del Castillo, and John Hunt. The geometry of nutrient space–based life-history trade-offs: sex-specific effects of macronutrient intake on the trade-off between encapsulation ability and reproductive effort in decorated crickets. *The American Naturalist*, 2018.

David Raubenheimer and Stephen J. Simpson. Nutrient balancing in grasshoppers: behavioural and physiological correlates of dietary breadth. *Journal of Experimental Biology*, 206:1669–1681, 2003. doi: 10.1242/jeb.00336.

Alistair M Senior, Mathieu Lihoreau, Camille Buhl, David Raubenheimer, and Stephen J Simpson. Social network analysis and nutritional behavior: an integrated modeling approach. *Frontiers in Psychology*, 7:18, 2016a.

Alistair M Senior, Mathieu Lihoreau, Michael A Charleston, Camille Buhl, David Raubenheimer, and Stephen J Simpson. Adaptive collective foraging in groups with conflicting nutritional needs. *Royal Society Open Science*, 3(4):150638, 2016b.

Simon N. Wood. Fast stable restricted maximum likelihood and marginal likelihood estimation of semiparametric generalized linear models. *Journal of the Royal Statistical Society: Series B*, 73: 3–36, 2011.

Simon N. Wood. *Generalized Additive Models: An Introduction with R*. Chapman and Hall/CRC, Boca Raton, FL, 2nd edition, 2017.
